# Reversible 2′-OH Lipidation of RNA Therapeutics for Enhanced Cytosolic Delivery

**DOI:** 10.64898/2026.12.23.776471

**Authors:** Di Gao, Zhaochen Duan, Gerardo Villarreal, Xiaomei Tang, Kyle J. Francis, Jiashang Chen, Budi Utama, Lihua Ma, Quanbing Mou

## Abstract

Endosomal entrapment remains a major barrier to the intracellular delivery of RNA therapeutics. Chemical modifications that facilitate cytosolic delivery may also interfere with RNA function. Herein, we report a reversible RNA lipidation strategy that exploits native ribose hydroxyl groups to transiently impart delivery-promoting properties to RNA itself. Ionizable lipid motifs were introduced through reversible 2′-OH acylation using photocleavable coumarin linkers. Varying the hydrophobic tail and spacer lengths allowed systematic tuning of lipid hydrophobicity and ionization behavior. The lead modification, C12-L3, promoted a more diffuse intracellular distribution and reduced colocalization with endo-lysosomal compartments. Quantitative subcellular fractionation revealed that approximately 25% of the recovered oligonucleotide signal was detected in the cytosolic fraction, compared with 5% for the unmodified control. Photocleavage substantially restored the activity of the splice-switching oligonucleotide while maintaining high cell viability. These findings highlight the potential of reversible RNA modification to reconcile the competing requirements of intracellular delivery and biological function.

## Introduction

Small RNA therapeutics, particularly antisense oligonucleotides (ASOs) and small interfering RNAs (siRNAs), offer promising approaches to modulating gene expression through sequence-specific recognition of disease-associated RNA targets.^1^ Both ASOs and siRNAs have reached clinical use, as exemplified by the approval of nusinersen for the treatment of spinal muscular atrophy and inclisiran for the management of hypercholesterolemia.^2,3^ However, their therapeutic potential remains constrained by inefficient intracellular delivery, with endosomal escape representing a major barrier to accessing intracellular sites of action.^4^ Owing to their highly anionic and hydrophilic nature, oligonucleotides exhibit poor membrane permeability. Following cellular uptake, the vast majority remain sequestered within endo-lysosomal compartments and are eventually degraded.^5,6^ This challenge persists even with clinically established targeting strategies.^7^ For example, N-acetylgalactosamine (GalNAc)-conjugated siRNAs exploit the hepatocyte-enriched asialoglycoprotein receptor for targeted uptake and have been incorporated into multiple FDA-approved therapeutics.^8–10^ Nevertheless, only approximately 0.3% of endocytosed GalNAc–siRNA conjugates was reported to be present in the cytoplasm in vivo at any given time.^7,11^ These findings underscore the need for more effective approaches to promote cytosolic delivery of oligonucleotide therapeutics.

Among clinically used nucleic acid delivery platforms, lipid nanoparticles (LNPs) rely on ionizable lipids as key components to facilitate endosomal escape.^12–14^ These lipids typically contain a protonatable amine headgroup and hydrophobic tails. The headgroup remains largely neutral at physiological pH but becomes protonated in acidic endosomal environments, promoting interactions with anionic membrane phospholipids that can destabilize the endosomal membrane and facilitate cargo release. Structural variations in ionizable lipids can modulate their hydrophobicity and ionization behavior, thereby influencing their interactions with cellular membranes. Despite these advances, efficient cytosolic release remains challenging. Independent quantitative imaging studies have estimated that only approximately 1–2% and 3.5% of internalized siRNAs delivered by LNPs reach the cytosol.^15,16^

In parallel with carrier-based approaches, direct conjugation of lipophilic moieties, such as cholesterol or long aliphatic chains, offers an alternative means of improving oligonucleotide delivery.^17–19^ For example, 2′-O-hexadecyl modification has been shown to enhance the tissue distribution and functional activity of siRNAs in the central nervous system, eye, and lung.^20^ Direct conjugation of the ionizable lipid DLin-MC3-DMA to siRNAs has been shown to enhance endosomal escape, although these conjugates compromised cell viability under conditions of high tissue accumulation in vivo.^21^ More broadly, excessive or persistent hydrophobic modification may alter the overall biophysical properties of oligonucleotides, including their interactions with intracellular proteins.^21,22^ A reversible modification strategy would therefore be desirable to mitigate these potential effects. To this end, we turned to 2′-OH acylation, which has been shown to enable reversible modulation of RNA structure through subsequent deacylation.^23,24^ We sought to exploit this chemistry for the transient installation of ionizable lipid motifs with low cytotoxicity, allowing their removal following endosomal escape to recover RNA function.

Herein, we report a photocleavable 2′-OH lipidation strategy that enables light-triggered removal of ionizable lipid motifs from RNA (Figure 1a). By systematically varying hydrophobic tail and spacer lengths, we investigated the effects of lipid structure on subcellular distribution. The optimized modification, C12-L3, reduced endo-lysosomal retention and increased cytosolic delivery, with approximately 25% of the recovered oligonucleotides detected in the cytosolic fraction. Importantly, photocleavage substantially restored the biological activity of the splice-switching oligonucleotide (SSO) without compromising cell viability (Figure 1b). This work demonstrates the feasibility of using reversible chemical modification to address the distinct requirements of intracellular delivery and RNA function.

**Figure 1.**
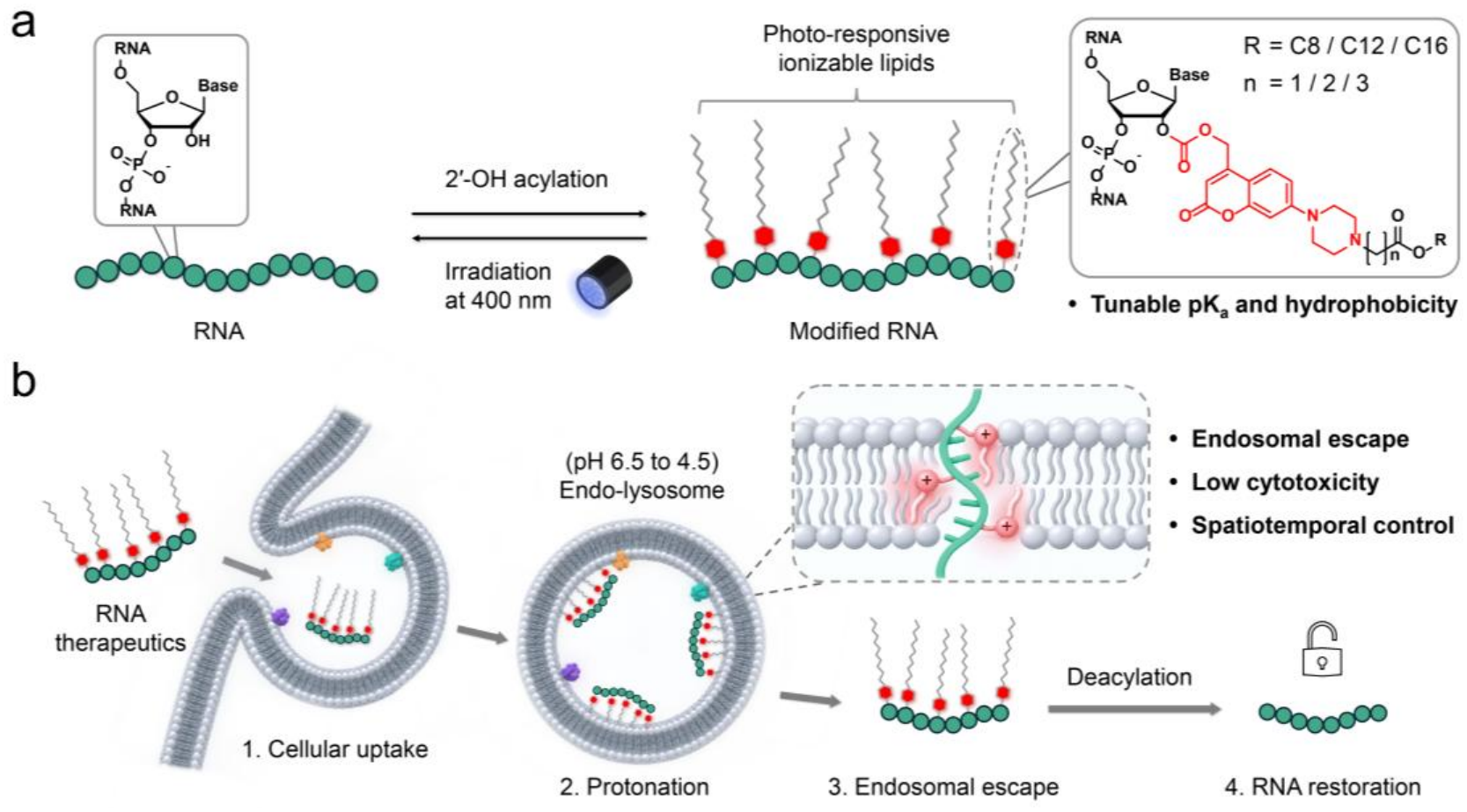
Schematic overview of reversible RNA 2′-OH lipidation and intracellular delivery. **(a)** Schematic illustration of reversible RNA 2′-OH acylation using photoresponsive ionizable lipid reagents and subsequent light-triggered deacylation upon 400 nm irradiation. **(b)** Proposed mechanism of intracellular delivery and RNA restoration. Following cellular uptake, protonation of ionizable lipid motifs in the acidic endo-lysosomal environment promotes interactions with endosomal membranes, facilitating membrane disruption and endosomal escape. Subsequent 400 nm irradiation triggers deacylation, thereby restoring RNA biological activity.

## Result and Discussion

### Design and Synthesis of Modular Ionizable Lipid-Based Acylation Reagents

We designed a modular acylation reagent comprising four functional elements: an imidazole carbamate as the reactive acylation group, a coumarin photocage responsive to 400 nm irradiation^25^, an ionizable piperazine headgroup, and an ester-containing hydrophobic tail (Figure 2a). To investigate the effects of lipid structure on hydrophobicity and ionization behavior, we systematically varied two structural parameters: the hydrophobic tail length (n-octyl, C8; n-dodecyl, C12; and n-hexadecyl, C16) and the spacer length between the distal piperazine nitrogen (N4) and the ester carbonyl (acetate, L1; propionate, L2; and butyrate, L3). Combining these variations yielded nine lipid-functionalized acylation reagents. As illustrated in Figure 2b, the reagents were synthesized by SN2 alkylation of 4-(hydroxymethyl)-7-(piperazin-1-yl)-2H- chromen-2-one with the corresponding bromoalkyl esters, followed by activation of the primary alcohol with 1,1′-carbonyldiimidazole (CDI) to afford the corresponding imidazole carbamates. Detailed synthetic procedures and compound characterization data are provided in the Supporting Information.

**Figure 2.**
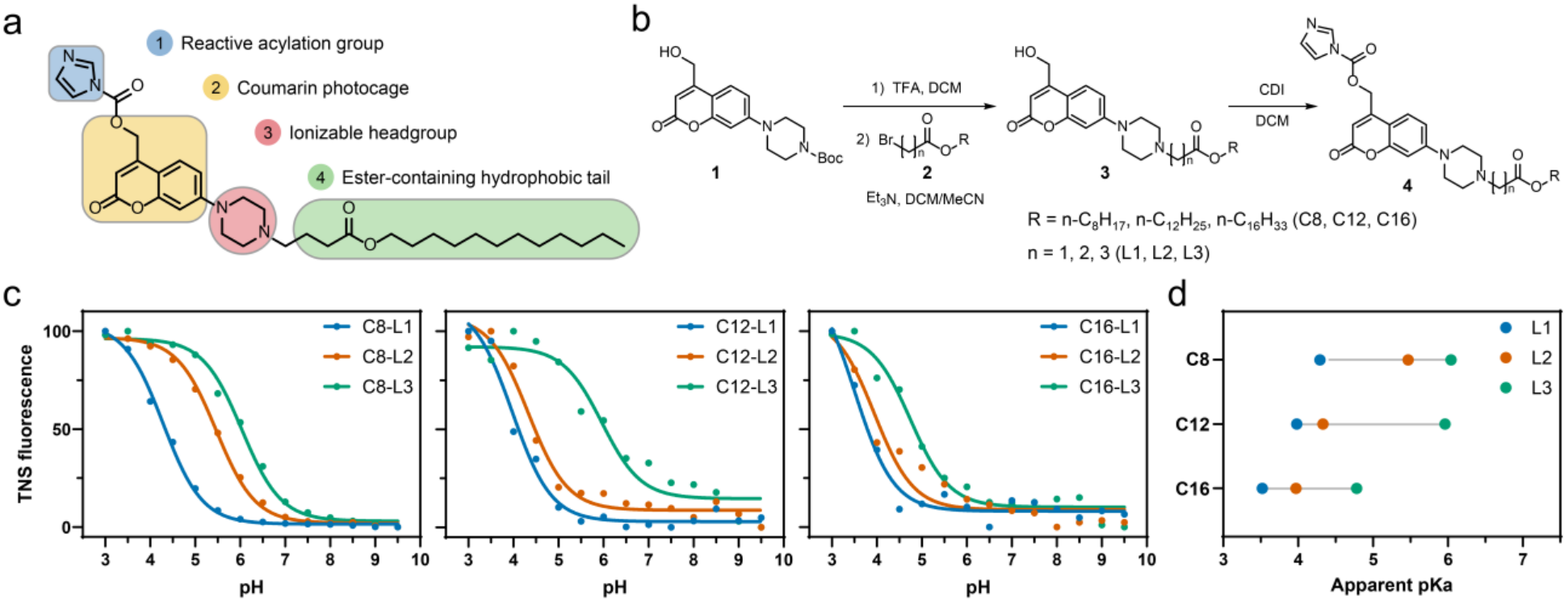
Design, synthesis, and pKa characterization of photoresponsive ionizable lipid acylating reagents. **(a)** Modular design of the acylating reagents, comprising a reactive acylation group, coumarin photocage, piperazine-based ionizable headgroup, and ester-containing hydrophobic tail. **(b)** Synthetic route for the preparation of the acylating reagents. **(c)** TNS fluorescence titration profiles of the lipid compounds as a function of pH. Solid lines represent nonlinear regression fits using a three-parameter model. **(d)** Apparent pKa values derived from TNS fluorescence titration.

The ionization behavior of the lipid motifs was evaluated using the 2-(p-toluidino)naphthalene-6-sulfonic acid (TNS) fluorescence assay. Apparent pKa values of the corresponding lipid-bearing intermediates retaining free hydroxyl groups were determined by fluorescence titration (Figure 2c, d). Increasing the spacer length from L1 to L3 generally shifted the apparent pKa toward higher values, whereas extending the hydrophobic tail from C8 to C16 decreased the apparent pKa. Across the library, apparent pKa values ranged from approximately 3.5 to 6.0, indicating that the ionization properties of the lipid motifs can be tuned through structural variation. Although these measurements provide a comparative assessment of the small-molecule lipid motifs, their effects on the intracellular delivery of lipid-modified RNA remain to be evaluated.

### Reversible Lipid Modification and Aptamer–SSO Assembly

To establish a modular platform for targeted oligonucleotide delivery, we designed an RNA–DNA chimera based on SSO623, an SSO developed for the luc705 reporter system^26,27^, with an appended DNA sticky end (Figure 3a). The RNA portion contained a phosphorothioate (PS) backbone to enhance nuclease resistance, whereas the DNA segment retained a natural phosphodiester (PO) backbone and incorporated a 5′-AAGAGGA-3′ motif based on reported DNase II cleavage preferences^28^. This segment served as a hybridization site for targeting ligand attachment and was designed to undergo DNase II-mediated cleavage in endo-lysosomal compartments, potentially separating the ligand from the RNA cargo.

**Figure 3.**
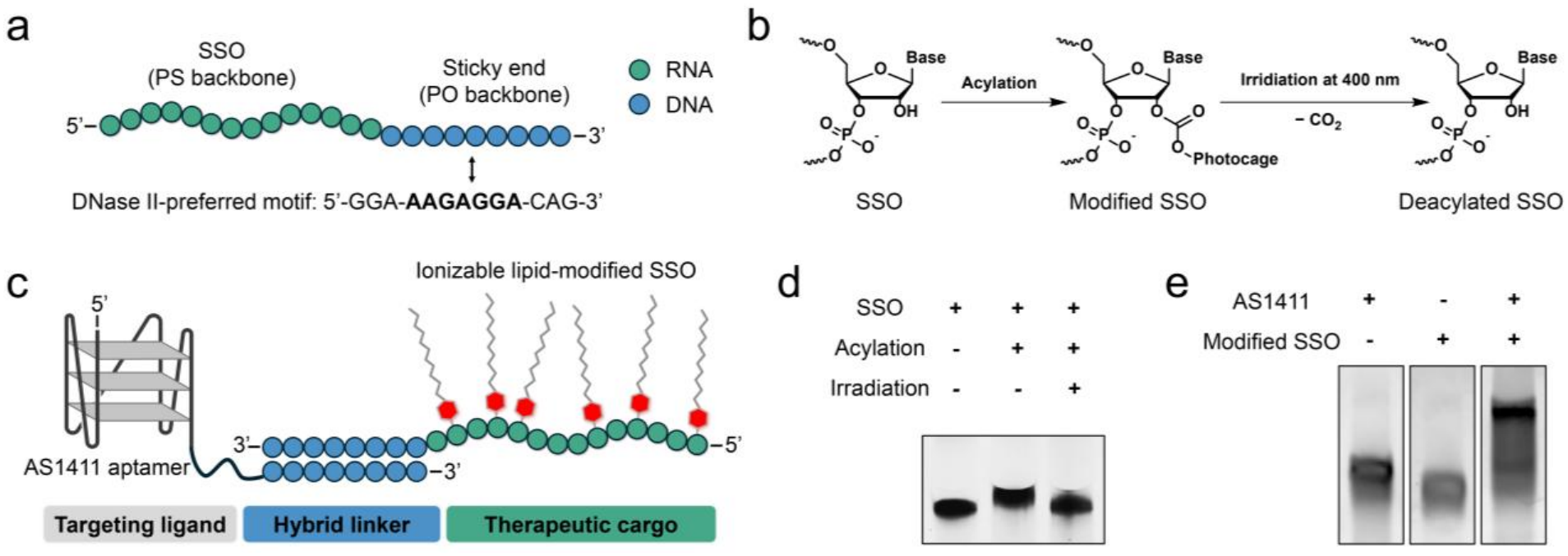
Design, reversible lipidation, and assembly of modular oligonucleotide constructs for targeted delivery. **(a)** Design of the chimeric RNA–DNA oligonucleotide based on the SSO623 sequence, featuring a 13-nt DNA sticky end. **(b)** Schematic illustration of reversible RNA 2′-OH acylation and subsequent light-triggered deacylation upon 400 nm irradiation. **(c)** Modular design of the AS1411–SSO construct, comprising the AS1411 aptamer, a complementary DNA linker, and a lipidated SSO. **(d)** Denaturing PAGE analysis of unmodified SSO, lipidated SSO, and lipidated SSO following 400 nm irradiation. The full gel is provided in Figure S1. **(e)** Native PAGE analysis of the hybridization-mediated assembly of AS1411 and lipidated SSO. The full gel is provided in Figure S3.

As illustrated in Figure 3b, ionizable lipid motifs were introduced onto RNA through reversible 2′-OH acylation using the reagent library described above, with 4-dimethylaminopyridine as the catalyst. Subsequent irradiation at 400 nm cleaved the coumarin photocage, triggering deacylation and regenerating the native 2′-OH groups. The C12-L3 lipidation was used as a representative example to demonstrate this reversibility. Denaturing polyacrylamide gel electrophoresis (PAGE) showed reduced electrophoretic mobility following acylation, which shifted toward that of the unmodified SSO after irradiation (Figure 3d), consistent with photocleavage-mediated deacylation.

For subsequent delivery studies, we selected HeLa-Luc705 cells, which stably express the Luc705 reporter, and used AS1411, a G-rich DNA aptamer that binds to cell-surface nucleolin on cancer cells^29,30^, as the targeting ligand. A complementary sequence was appended to AS1411 to enable hybridization with the SSO sticky end, yielding the AS1411–SSO assembly (Figure 3c). Circular dichroism spectroscopy confirmed the formation of the G-quadruplex structure (Figure S2). Native PAGE showed a slower-migrating band for the assembly than for either individual component, confirming successful hybridization (Figure 3e).

### Lipid Structure-Dependent Intracellular Localization

The intracellular distribution of lipid-modified AS1411–SSO constructs were examined by confocal microscopy. Due to poor solubility and extensive precipitation under the acylation conditions, the C16-L2 and C16-L3 reagents did not yield detectable SSO modification and were excluded from subsequent cellular studies. Representative images of HeLa-luc705 cells treated with C12-L1- and C12-L3-modified AS1411–SSO are shown in Figure 4, with images of the other modified constructs provided in Figure S4. Coumarin fluorescence was used to visualize the modified SSO, while LysoTracker Red marked acidic intracellular compartments.

**Figure 4.**
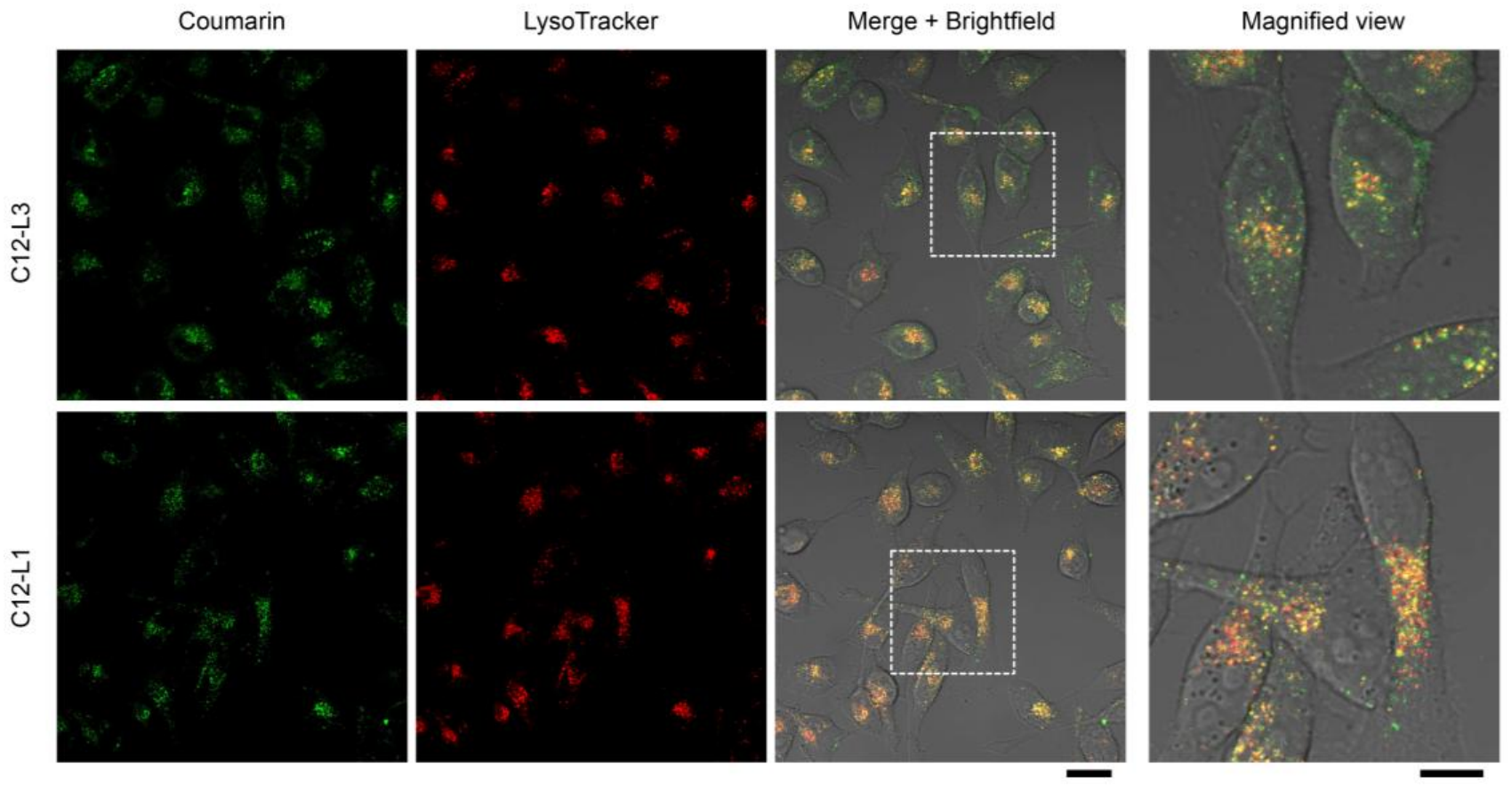
Structure-dependent intracellular localization of lipidated AS1411–SSO constructs. Representative confocal images of HeLa-Luc705 cells treated with AS1411–SSO assemblies containing C12-L1- or C12-L3-modified SSO. Coumarin fluorescence indicates the intracellular distribution of lipidated SSO, while LysoTracker Red labels acidic intracellular compartments. Scale bars, 20 μm (original images) and 10 μm (magnified views).

Among the tested constructs, C12-L3-modified AS1411–SSO exhibited a more diffuse fluorescence pattern and reduced colocalization with LysoTracker-positive compartments. In contrast, the other constructs generally displayed greater colocalization with LysoTracker staining, as exemplified by C12-L1. Based on these observations, C12-L3 was selected for subsequent quantitative analysis of cytosolic delivery.

### Quantification of Cytosolic Delivery, Functional Recovery, and Cytocompatibility

To quantify the intracellular distribution of lipid-modified AS1411–SSO, we performed subcellular fractionation using a density-gradient centrifugation (Figure 5a). ATTO 647N was covalently attached to the 5′ end of the SSO, providing one fluorescent label per oligonucleotide. HeLa-luc705 cells were incubated with AS1411–SSO constructs (400 nM) for 24 h and homogenized using a Dounce homogenizer under conditions designed to preserve endo-lysosomal vesicle integrity^31^. The resulting homogenate was fractionated using a Percoll density gradient over a 2.5 M sucrose cushion, yielding five fractions: cytosolic, endosomal, intermediate, lysosomal, and nuclear.

**Figure 5.**
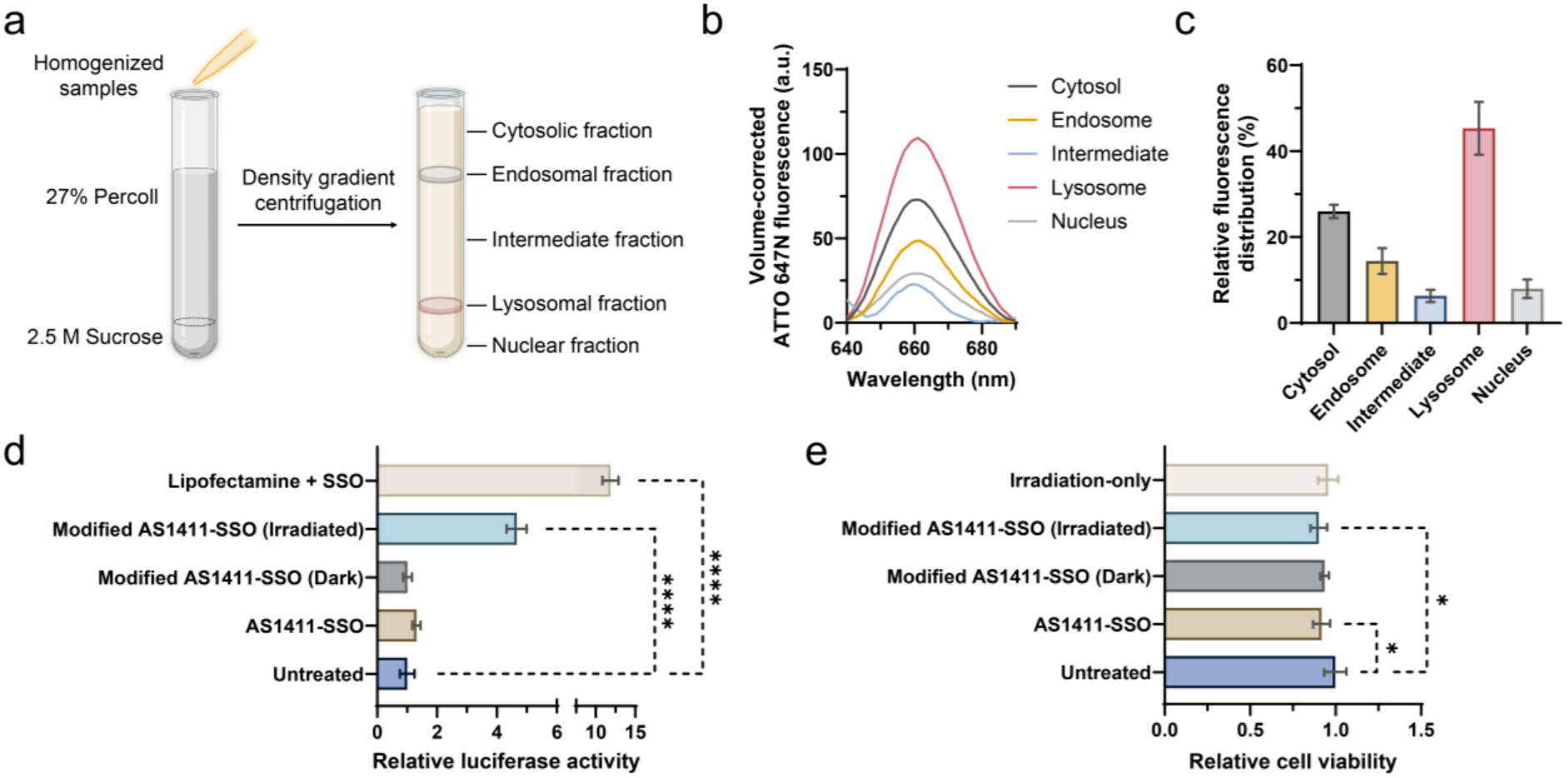
Subcellular distribution, biological activity, and cytocompatibility of lipidated AS1411–SSO constructs. **(a)** Schematic illustration of subcellular fractionation using a 27% Percoll gradient over a 2.5 M sucrose cushion. **(b)** Fluorescence emission spectra of ATTO 647N-labeled SSO in the cytosolic, endosomal, intermediate, lysosomal, and nuclear fractions. **(c)** Relative distribution of ATTO 647N-associated fluorescence across the five subcellular fractions. Data are presented as mean ± S.D. (n = 3). **(d)** Luciferase activity in HeLa-Luc705 cells following treatment with unmodified AS1411–SSO, lipidated AS1411–SSO with or without 400 nm irradiation, or unmodified SSO delivered using Lipofectamine RNAiMAX. Data are presented as mean ± S.D. (n = 6). \*\*\*\**p* < 0.0001 (one-way ANOVA). **(e)** Cell viability following treatment with unmodified or lipidated AS1411–SSO, with or without 400 nm irradiation. Data are presented as mean ± S.D. (n = 6). \**p* < 0.05 (one-way ANOVA).

Before fluorescence analysis, all fractions were adjusted to the same final volume to allow direct comparison of fluorescence signals. All five fractions exhibited an emission maximum at 661 nm (Figure 5b). Background-corrected fluorescence intensities at this wavelength were used to calculate the relative distribution of labeled SSO among the five fractions:

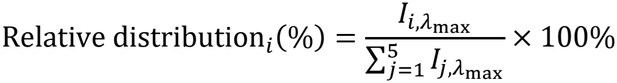

where 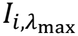 represents the fluorescence intensity of fraction *i* measured at the emission maximum. Approximately 25% of the total recovered fluorescence was detected in the cytosolic fraction, compared with 5% for the unmodified AS1411–SSO control (Figures 5c and S5). Conversely, the combined endosomal and lysosomal fractions accounted for approximately 60% of the fluorescence in the modified group, compared with 88% in the control. These results are consistent with the confocal microscopy observations and further support enhanced cytosolic delivery following C12-L3 modification.

We next evaluated whether photocleavage restored SSO activity using the luc705 reporter system. Unmodified SSO delivered using Lipofectamine RNAiMAX served as a positive control to confirm reporter responsiveness. Following a 24 h incubation with the modified AS1411–SSO constructs, cells were irradiated at 400 nm and incubated for an additional 48 h before luciferase activity was measured. As shown in Figure 5d, neither unmodified nor nonirradiated lipid-modified AS1411–SSO showed appreciable splice-switching activity. In contrast, irradiation substantially restored luciferase activity, indicating recovery of SSO function following photocleavage. Cytocompatibility was then assessed using a CCK-8 assay (Figure 5e). Cell viability remained high following treatment with lipid-modified AS1411–SSO, with no appreciable reduction after 400 nm irradiation. These results indicate that lipid modification and subsequent photocleavage were well tolerated by HeLa-luc705 cells under the conditions tested.

## Conclusion

In summary, this study establishes reversible 2′-OH lipidation as a strategy for improving cytosolic RNA delivery while enabling subsequent recovery of biological activity. Systematic variation of hydrophobic tail and spacer lengths identified C12-L3 as the lead modification, which reduced endo-lysosomal retention and increased the proportion of recovered fluorescently labeled SSO in the cytosolic fraction from approximately 5% to 25%. Subsequent photocleavage substantially restored the biological activity of the modified SSO without appreciably affecting cell viability.

Collectively, these findings establish reversible RNA lipidation as a promising approach to enhancing intracellular delivery while preserving the potential for functional recovery.

Further optimization of lipid architecture and ionization properties may broaden the applicability of this strategy to diverse RNA therapeutics. Given the distinct molecular features of lipidated RNA, its intracellular trafficking and endosomal escape pathways may differ from those of conventional LNP-based delivery systems,^32,33^ warranting further mechanistic investigation. Developing stimuli-responsive linkers beyond photocleavable systems could also enable more versatile control over deacylation while addressing the limited tissue penetration of light.^34–36^ More broadly, this approach introduces a design paradigm in which RNA serves not only as a therapeutic payload but also as an active participant in its own intracellular delivery.

## AUTHOR INFORMATION

### Author Contributions

D.G. and Q.M. conceived the project and wrote the manuscript. D.G. and Z.D. designed and synthesized the acylation reagents. D.G. and G.V. performed the gel electrophoresis experiments. D.G., X.T., K.J.F., and J.C. contributed to oligonucleotide synthesis. D.G. and B.U. contributed to the confocal imaging. D.G. and L.M. contributed to experiments involving density gradient ultracentrifugation, fluorescence spectroscopy, and circular dichroism spectroscopy. All authors discussed the results and commented on the manuscript.

### Notes

The authors declare no competing financial interest.

## ACKNOWLEDGMENT

The authors thank Dr. Xiangli Shao and Haoyue Dong for their assistance with cell-based experiments. The authors acknowledge the Optical Imaging Facility and other shared research facilities and instrumentation provided by the Shared Equipment Authority at Rice University. This work was also supported by the Genetic Design and Engineering Center at Rice University, which is funded by the Cancer Prevention and Research Institute of Texas (CPRIT; RP210116). ChatGPT (OpenAI) was used to improve the language and clarity of the Abstract, Introduction, Results and Discussion, and Conclusion. All revisions were reviewed and approved by the authors, who take full responsibility for the manuscript.

## REFERENCES

1. Crooke, S. T.; Baker, B. F.; Crooke, R. M.; Liang, X. Antisense Technology: An Overview and Prospectus. Nat. Rev. Drug Discov. 2021, 20, 427–453.

2. Finkel, R. S.; Mercuri, E.; Darras, B. T.; Connolly, A. M.; Kuntz, N. L.; Kirschner, J.; Chiriboga, C. A.; Saito, K.; Servais, L.; Tizzano, E.; Topaloglu, H.; Tulinius, M.; Montes, J.; Glanzman, A. M.; Bishop, K.; Zhong, Z. J.; Gheuens, S.; Bennett, C. F.; Schneider, E.; Farwell, W.; De Vivo, D. C. Nusinersen versus Sham Control in Infantile-Onset Spinal Muscular Atrophy. N. Engl. J. Med. 2017, 377, 1723–1732.

3. Ray, K. K.; Wright, R. S.; Kallend, D.; Koenig, W.; Leiter, L. A.; Raal, F. J.; Bisch, J. A.; Richardson, T.; Jaros, M.; Wijngaard, P. L. J.; Kastelein, J. J. P. Two Phase 3 Trials of Inclisiran in Patients with Elevated LDL Cholesterol. N. Engl. J. Med. 2020, 382, 1507–1519.

4. Dowdy, S. F. Overcoming Cellular Barriers for RNA Therapeutics. Nat. Biotechnol. 2017, 35, 222–229.

5. Crooke, S. T.; Wang, S.; Vickers, T. A.; Shen, W.; Liang, X. Cellular Uptake and Trafficking of Antisense Oligonucleotides. Nat. Biotechnol. 2017, 35, 230–237.

6. Rennick, J. J.; Johnston, A. P. R.; Parton, R. G. Key Principles and Methods for Studying the Endocytosis of Biological and Nanoparticle Therapeutics. Nat. Nanotechnol. 2021, 16, 266–276.

7. Dowdy, S. F. Endosomal Escape of RNA Therapeutics: How Do We Solve This Rate-Limiting Problem? RNA 2023, 29, 396–401.

8. Balwani, M.; Sardh, E.; Ventura, P.; Peiró, P. A.; Rees, D. C.; Stölzel, U.; Bissell, D. M.; Bonkovsky, H. L.; Windyga, J.; Anderson, K. E.; Parker, C.; Silver, S. M.; Keel, S. B.; Wang, J.-D.; Stein, P. E.; Harper, P.; Vassiliou, D.; Wang, B.; Phillips, J.; Ivanova, A.; Langendonk, J. G.; Kauppinen, R.; Minder, E.; Horie, Y.; Penz, C.; Chen, J.; Liu, S.; Ko, J. J.; Sweetser, M. T.; Garg, P.; Vaishnaw, A.; Kim, J. B.; Simon, A. R.; Gouya, L. Phase 3 Trial of RNAi Therapeutic Givosiran for Acute Intermittent Porphyria. N. Engl. J. Med. 2020, 382, 2289–2301.

9. Garrelfs, S. F.; Frishberg, Y.; Hulton, S. A.; Koren, M. J.; O’Riordan, W. D.; Cochat, P.; Deschênes, G.; Shasha-Lavsky, H.; Saland, J. M.; Van’T Hoff, W. G.; Fuster, D. G.; Magen, D.; Moochhala, S. H.; Schalk, G.; Simkova, E.; Groothoff, J. W.; Sas, D. J.; Meliambro, K. A.; Lu, J.; Sweetser, M. T.; Garg, P. P.; Vaishnaw, A. K.; Gansner, J. M.; McGregor, T. L.; Lieske, J. C. Lumasiran, an RNAi Therapeutic for Primary Hyperoxaluria Type 1. N. Engl. J. Med. 2021, 384, 1216–1226.

10. Nair, J. K.; Willoughby, J. L. S.; Chan, A.; Charisse, K.; Alam, Md. R.; Wang, Q.; Hoekstra, M.; Kandasamy, P.; Kel’in, A. V.; Milstein, S.; Taneja, N.; O’Shea, J.; Shaikh, S.; Zhang, L.; Van Der Sluis, R. J.; Jung, M. E.; Akinc, A.; Hutabarat, R.; Kuchimanchi, S.; Fitzgerald, K.; Zimmermann, T.; Van Berkel, T. J. C.; Maier, M. A.; Rajeev, K. G.; Manoharan, M. Multivalent N -Acetylgalactosamine-Conjugated siRNA Localizes in Hepatocytes and Elicits Robust RNAi-Mediated Gene Silencing. J. Am. Chem. Soc. 2014, 136, 16958–16961.

11. Brown, C. R.; Gupta, S.; Qin, J.; Racie, T.; He, G.; Lentini, S.; Malone, R.; Yu, M.; Matsuda, S.; Shulga-Morskaya, S.; Nair, A. V.; Theile, C. S.; Schmidt, K.; Shahraz, A.; Goel, V.; Parmar, R. G.; Zlatev, I.; Schlegel, M. K.; Nair, J. K.; Jayaraman, M.; Manoharan, M.; Brown, D.; Maier, M. A.; Jadhav, V. Investigating the Pharmacodynamic Durability of GalNAc– siRNA Conjugates. Nucleic Acids Res. 2020, 48, 11827–11844.

12. Paunovska, K.; Loughrey, D.; Dahlman, J. E. Drug Delivery Systems for RNA Therapeutics. Nat. Rev. Genet. 2022, 23, 265–280.

13. Mrksich, K.; Padilla, M. S.; Mitchell, M. J. Breaking the Final Barrier: Evolution of Cationic and Ionizable Lipid Structure in Lipid Nanoparticles to Escape the Endosome. Adv. Drug Deliv. Rev. 2024, 214, 115446.

14. Xue, L.; Ang, M. J. Y.; Swingle, K. L.; Fitzgerald, E.; Chalom, O.; Gu, N.; Mitchell, M. J. Structural Evolution of Ionizable Lipids for Nucleic Acid Delivery. Nat. Rev. Chem. 2026, 10, 702–720.

15. Gilleron, J.; Querbes, W.; Zeigerer, A.; Borodovsky, A.; Marsico, G.; Schubert, U.; Manygoats, K.; Seifert, S.; Andree, C.; Stöter, M.; Epstein-Barash, H.; Zhang, L.; Koteliansky, V.; Fitzgerald, K.; Fava, E.; Bickle, M.; Kalaidzidis, Y.; Akinc, A.; Maier, M.; Zerial, M. Image-Based Analysis of Lipid Nanoparticle–Mediated siRNA Delivery, Intracellular Trafficking and Endosomal Escape. Nat. Biotechnol. 2013, 31, 638–646.

16. Wittrup, A.; Ai, A.; Liu, X.; Hamar, P.; Trifonova, R.; Charisse, K.; Manoharan, M.; Kirchhausen, T.; Lieberman, J. Visualizing Lipid-Formulated siRNA Release from Endosomes and Target Gene Knockdown. Nat. Biotechnol. 2015, 33, 870–876.

17. Soutschek, J.; Akinc, A.; Bramlage, B.; Charisse, K.; Constien, R.; Donoghue, M.; Elbashir, S.; Geick, A.; Hadwiger, P.; Harborth, J.; John, M.; Kesavan, V.; Lavine, G.; Pandey, R. K.; Racie, T.; Rajeev, K. G.; Röhl, I.; Toudjarska, I.; Wang, G.; Wuschko, S.; Bumcrot, D.; Koteliansky, V.; Limmer, S.; Manoharan, M.; Vornlocher, H.-P. Therapeutic Silencing of an Endogenous Gene by Systemic Administration of Modified siRNAs. Nature 2004, 432, 173–178.

18. Wolfrum, C.; Shi, S.; Jayaprakash, K. N.; Jayaraman, M.; Wang, G.; Pandey, R. K.; Rajeev, K. G.; Nakayama, T.; Charrise, K.; Ndungo, E. M.; Zimmermann, T.; Koteliansky, V.; Manoharan, M.; Stoffel, M. Mechanisms and Optimization of in Vivo Delivery of Lipophilic siRNAs. Nat. Biotechnol. 2007, 25, 1149–1157.

19. Biscans, A.; Coles, A.; Haraszti, R.; Echeverria, D.; Hassler, M.; Osborn, M.; Khvorova, A. Diverse Lipid Conjugates for Functional Extra-Hepatic siRNA Delivery in Vivo. Nucleic Acids Res. 2019, 47, 1082–1096.

20. Brown, K. M.; Nair, J. K.; Janas, M. M.; Anglero-Rodriguez, Y. I.; Dang, L. T. H.; Peng, H.; Theile, C. S.; Castellanos-Rizaldos, E.; Brown, C.; Foster, D.; Kurz, J.; Allen, J.; Maganti, R.; Li, J.; Matsuda, S.; Stricos, M.; Chickering, T.; Jung, M.; Wassarman, K.; Rollins, J.; Woods, L.; Kelin, A.; Guenther, D. C.; Mobley, M. W.; Petrulis, J.; McDougall, R.; Racie, T.; Bombardier, J.; Cha, D.; Agarwal, S.; Johnson, L.; Jiang, Y.; Lentini, S.; Gilbert, J.; Nguyen, T.; Chigas, S.; LeBlanc, S.; Poreci, U.; Kasper, A.; Rogers, A. B.; Chong, S.; Davis, W.; Sutherland, J. E.; Castoreno, A.; Milstein, S.; Schlegel, M. K.; Zlatev, I.; Charisse, K.; Keating, M.; Manoharan, M.; Fitzgerald, K.; Wu, J.-T.; Maier, M. A.; Jadhav, V. Expanding RNAi Therapeutics to Extrahepatic Tissues with Lipophilic Conjugates. Nat. Biotechnol. 2022, 40, 1500–1508.

21. Biscans, A.; Ly, S.; McHugh, N.; Cooper, D. A.; Khvorova, A. Engineered Ionizable Lipid siRNA Conjugates Enhance Endosomal Escape but Induce Toxicity in Vivo. J. Controlled Release 2022, 349, 831–843.

22. Liang, X.-H.; Shen, W.; Sun, H.; Kinberger, G. A.; Prakash, T. P.; Nichols, J. G.; Crooke, S. T. Hsp90 Protein Interacts with Phosphorothioate Oligonucleotides Containing Hydrophobic 2′-Modifications and Enhances Antisense Activity. Nucleic Acids Res. 2016, 44, 3892–3907.

23. Velema, W. A.; Kietrys, A. M.; Kool, E. T. RNA Control by Photoreversible Acylation. J. Am. Chem. Soc. 2018, 140, 3491–3495.

24. Kadina, A.; Kietrys, A. M.; Kool, E. T. RNA Cloaking by Reversible Acylation. Angew. Chem. Int. Ed. 2018, 57, 3059–3063.

25. Ohtsuki, T.; Kanzaki, S.; Nishimura, S.; Kunihiro, Y.; Sisido, M.; Watanabe, K. Phototriggered Protein Syntheses by Using (7-Diethylaminocoumarin-4-Yl)Methoxycarbonyl-Caged Aminoacyl tRNAs. Nat. Commun. 2016, 7, 12501.

26. Kang, S.-H.; Cho, M.-J.; Kole, R. Up-Regulation of Luciferase Gene Expression with Antisense Oligonucleotides: Implications and Applications in Functional Assay Development. Biochemistry 1998, 37, 6235–6239.

27. Alam, M. R.; Dixit, V.; Kang, H.; Li, Z.-B.; Chen, X.; Trejo, J.; Fisher, M.; Juliano, R. L. Intracellular Delivery of an Anionic Antisense Oligonucleotide via Receptor-Mediated Endocytosis. Nucleic Acids Res. 2008, 36, 2764–2776.

28. Drew, H. R. Structural Specificities of Five Commonly Used DNA Nucleases. J. Mol. Biol. 1984, 176, 535–557.

29. Rosenberg, J. E.; Bambury, R. M.; Van Allen, E. M.; Drabkin, H. A.; Lara, P. N.; Harzstark, L.; Wagle, N.; Figlin, R. A.; Smith, G. W.; Garraway, L. A.; Choueiri, T.; Erlandsson, F.; Laber, D. A. A Phase II Trial of AS1411 (a Novel Nucleolin-Targeted DNA Aptamer) in Metastatic Renal Cell Carcinoma. Invest. New Drugs 2014, 32, 178–187.

30. Kotula, J. W.; Pratico, E. D.; Ming, X.; Nakagawa, O.; Juliano, R. L.; Sullenger, B. A. Aptamer-Mediated Delivery of Splice-Switching Oligonucleotides to the Nuclei of Cancer Cells. Nucleic Acid Ther. 2012, 22, 187–195.

31. Clement, C. C.; Nanaware, P. P.; Stern, L. J.; Santambrogio, L. A Protocol for Qualitative and Quantitative Measurement of Endosomal Processing Using Hot Spot Analysis. STAR Protoc. 2021, 2, 100648.

32. Semple, S. C.; Akinc, A.; Chen, J.; Sandhu, A. P.; Mui, B. L.; Cho, C. K.; Sah, D. W. Y.; Stebbing, D.; Crosley, E. J.; Yaworski, E.; Hafez, I. M.; Dorkin, J. R.; Qin, J.; Lam, K.; Rajeev, K. G.; Wong, K. F.; Jeffs, L. B.; Nechev, L.; Eisenhardt, M. L.; Jayaraman, M.; Kazem, M.; Maier, M. A.; Srinivasulu, M.; Weinstein, M. J.; Chen, Q.; Alvarez, R.; Barros, S. A.; De, S.; Klimuk, S. K.; Borland, T.; Kosovrasti, V.; Cantley, W. L.; Tam, Y. K.; Manoharan, M.; Ciufolini, M. A.; Tracy, M. A.; De Fougerolles, A.; MacLachlan, I.; Cullis, P. R.; Madden, T. D.; Hope, M. J. Rational Design of Cationic Lipids for siRNA Delivery. Nat. Biotechnol. 2010, 28, 172–176.

33. Arral, M. L.; Whitehead, K. A. Design Principles of Lipid Nanoparticles for RNA Delivery. Nat. Rev. Bioeng. 2026, 4, 417–434.

34. Zhang, P.; Gao, D.; An, K.; Shen, Q.; Wang, C.; Zhang, Y.; Pan, X.; Chen, X.; Lyv, Y.; Cui, C.; Liang, T.; Duan, X.; Liu, J.; Yang, T.; Hu, X.; Zhu, J.-J.; Xu, F.; Tan, W. A Programmable Polymer Library That Enables the Construction of Stimuli-Responsive Nanocarriers Containing Logic Gates. Nat. Chem. 2020, 12, 381–390.

35. Liu, Y.; Shi, Y.; Yu, L.; Wu, Z.; Jiang, J.-H. Reversible Acylation of RNA Enables Activatable Biosensing. Anal. Chem. 2023, 95, 6490–6495.

36. Guo, J.; Zhang, S.; Kha, T.; Hu, C.; Zhu, R. Accelerating Responsive RNA Release Through Structural Optimization of Disulfide-Containing Acyl Groups. Angew. Chem. Int. Ed. 2025, 64, e202507581.

