## Supporting Information for "Reversible 2′-OH Lipidation of RNA Therapeutics for Enhanced Cytosolic Delivery"

* Email: quanbing.mou@rice.edu

#### Abbreviations

CDI = 1,1′-Carbonyldiimidazole

DCC = N,N′-dicyclohexylcarbodiimide

DCM = dichloromethane

DMAP = 4-dimethylaminopyridine

DMF = N,N-dimethylformamide

DMSO = dimethyl sulfoxide

EA = ethyl acetate

$Et_3N$ = triethylamine

MeCN = acetonitrile

PE = petroleum ether

PhMe = toluene

*p*TsOH = *p*-toluenesulfonic acid monohydrate

TEAA = triethylammonium acetate

RT = room temperature

TFA = trifluoroacetic acid

THF = tetrahydrofuran

TLC = thin layer chromatography

#### Materials and General Methods

Unless otherwise specified, all chemicals, reagents, and organic solvents were purchased from commercial suppliers and used as received without further purification. DCM (ACS grade) and toluene (ACS grade) were dried over activated 4 Å molecular sieves and stored under nitrogen unless otherwise stated.

Ultramild DNA phosphoramidites, including n-PAC-dA-CE, iPr-PAC-dG-CE, Ac-dC-CE, and dT-CE, and 2′-O-PivOM-protected RNA phosphoramidites, including 2′-O-PivOM-5′-O-DMT-Adenosine, 2′-O-PivOM-5′-O-DMT-Guanosine, 2′-O-PivOM-5′-O-DMT-Cytidine, and 2′-O-PivOM-5′-O-DMT-Uridine, were purchased from Glen Research. Glen UnySupport 1000 was used as the solid support. Other oligonucleotide synthesis reagents, including 5-ethylthio-

1H-tetrazole, 1-methylimidazole-based capping reagent, iodine oxidizing solution, 3% trichloroacetic acid in DCM, and 0.05 M Sulfurizing Reagent II, as well as 5′-Amino-Modifier C6, were also purchased from Glen Research. The AS1411 aptamer containing extended sticky-end sequences and the 20–100 nt single-stranded DNA (ssDNA) ladder were purchased from Integrated DNA Technologies (IDT, USA).

ATTO 647N NHS ester was purchased from ATTO-TEC. LysoTracker Red and 2-(p-toluidino)naphthalene-6-sulfonic acid (TNS) were purchased from Ambeed. SYBR Gold Nucleic Acid Gel Stain was purchased from Invitrogen (Thermo Fisher Scientific), and Percoll was purchased from Sigma-Aldrich.

HeLa-Luc705 cells were obtained from the Tissue Culture Facility at the University of North Carolina at Chapel Hill. Dulbecco's modified Eagle's medium (DMEM), fetal bovine serum (FBS), penicillin–streptomycin, trypsin, phosphate-buffered saline (PBS), and RNase-free water were purchased from Thermo Fisher Scientific. Lipofectamine RNAiMAX was purchased from Invitrogen (Thermo Fisher Scientific). The Cell Counting Kit-8 (CCK-8) was purchased from APExBIO, and the One-Lite Luciferase Assay System was purchased from Vazyme. Milli-Q water (18 MΩ·cm) was used for buffer preparation.

Reaction temperatures refer to the external temperature of the reaction vessel unless otherwise noted. Reactions were monitored by analytical TLC on 0.25 mm silica gel plates with a fluorescent indicator (254 nm). TLC plates were visualized under UV light (254 and/or 400 nm) and/or by staining with $KMnO_4$.

$^{1}H$ and $^{13}C$ NMR spectra were acquired at 600 and 151 MHz, respectively, using either a Bruker AVANCE NEO-X 600 MHz spectrometer equipped with a double-resonance direct-detection DCH cryoprobe or a Bruker NEO 600 MHz spectrometer equipped with a Prodigy BBO BB-H&F-D 5 mm cryoprobe. Chemical shifts were referenced to residual solvent signals from chloroform ($^{1}H$: 7.26 ppm; $^{13}C$: 77.16 ppm) or dimethyl sulfoxide ($^{1}H$: 2.50 ppm; $^{13}C$: 39.52 ppm). Chemical shifts are reported in parts per million (ppm), and multiplicities are indicated as follows: s (singlet), d (doublet), t (triplet), q (quartet), p (pentet), m (multiplet), and br (broad). Coupling constants (J) are reported in hertz (Hz). NMR spectra were processed using MestReNova. $^{13}C$ NMR spectra were processed with automatic phase and baseline correction.

Electrospray ionization mass spectra in positive-ion mode (ESI+) were acquired using a time-of-flight mass analyzer. Mass spectral data are reported as mass-to-charge ratios (m/z).

#### Synthesis of Photoresponsive Ionizable Lipid Acylating Reagents

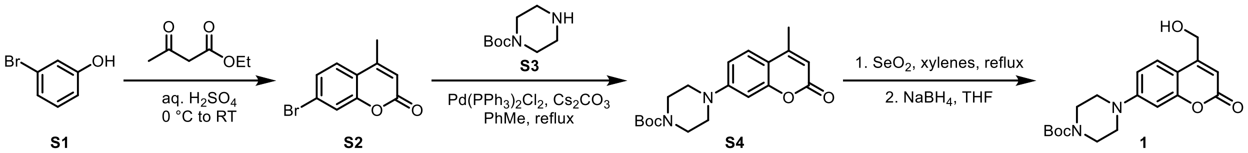


Compound **S2** was synthesized according to a published procedure.[1]

Synthesis of compound **S4**: Under $N_2$, a mixture of 7-bromo-4-methyl-2H-chromen-2-one (**S2**, 239 mg, 1.0 mmol, 1.0 eq.), 1-Boc-piperazine (**S3**, 560 mg, 3.0 mmol, 3.0 eq.), $Cs_2CO_3$ (977 mg, 3.0 mmol, 3.0 eq.) and $Pd(PPh_3)_2Cl_2$ (70.2 mg, 0.1 mmol, 10 mol%) was refluxed in dry degassed PhMe (10 mL, 0.1 M) for 18 h. The reaction mixture was cooled to RT and filtered through a pad of celite, concentrated under reduced pressure and purified by silica gel flash column chromatography (PE/EA = 2:1) to give compound **S4** (142 mg, 0.41 mmol, 41%) as a light-yellow solid.

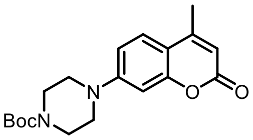


**S4**

**$^1$H NMR** (600 MHz, DMSO-$d_6$) δ 7.57 (d, $J$ = 8.9 Hz, 1H), 6.97 (dd, $J$ = 9.0, 2.5 Hz, 1H), 6.82 (d, $J$ = 2.5 Hz, 1H), 6.06 (q, $J$ = 1.2 Hz, 1H), 3.46 (dd, $J$ = 6.6, 4.0 Hz, 4H), 3.36 – 3.33 (m, 4H), 2.35 (d, $J$ = 1.2 Hz, 3H), 1.43 (s, 9H).

**$^{13}$C{$^1$H} NMR** (151 MHz, DMSO) δ 160.97, 155.47, 154.30, 153.86, 153.61, 126.48, 111.79, 111.17, 110.03, 100.83, 79.58, 47.15, 28.53, 18.43.

**HRMS** (ESI+) m/z: $[M+H]^+$ calcd. for $C_{19}H_{25}N_2O_4^+$, 345.1809; found, 345.1812

Compound **1** was synthesized with literature reported conditions.[2]

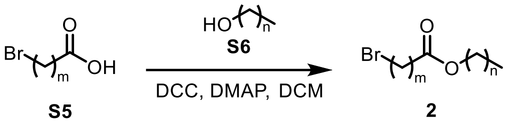


**General procedure A**: Synthesis of bromo-esters **2**

To a stirred solution of bromo-acid (**S5**, 1.2mmol, 1.2 eq.) and aliphatic alcohol (**S6**, 1.0 mmol, 1.0 eq.) in DCM (10 mL, 0.1 M) was added N,N′-dicyclohexylcarbodiimide (310 mg, 1.5 mmol, 1.5 eq.) and DMAP (12.2 mg, 0.1 mmol, 10 mol%), and the resulting solution was stirred at RT for 12 h. The reaction mixture was filtered through a pad of celite, concentrated under reduced pressure and purified by silica gel flash column chromatography to give bromo-ester **2**.

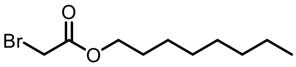


**2-C8-L1**

General procedure A. Yield: 252 mg (1.0 mmol, >99%), Colorless oil, PE/EA = 20:1

**$^1$H NMR** (600 MHz, Chloroform-*d*) δ 4.13 – 4.07 (m, 2H), 3.76 (d, $J$ = 1.3 Hz, 2H), 1.59 (p, $J$ = 6.9 Hz, 2H), 1.32 – 1.14 (m, 10H), 0.81 (t, $J$ = 6.6 Hz, 3H).

**$^{13}$C{$^1$H} NMR** (151 MHz, $CDCl_3$) δ 167.34, 66.49, 31.76, 29.14, 28.42, 25.95, 25.75, 22.63, 14.09.

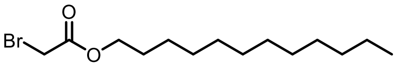


**2-C12-L1**

General procedure A. Yield: 309 mg (1.0 mmol, >99%), Colorless oil, PE/EA = 20:1

**$^1$H NMR** (600 MHz, Chloroform-*d*) δ 4.10 (t, $J$ = 6.8 Hz, 2H), 3.76 (s, 2H), 1.59 (dt, $J$ = 8.4, 6.7 Hz, 2H), 1.29 – 1.15 (m, 18H), 0.81 (t, $J$ = 7.0 Hz, 3H).

**$^{13}$C{$^1$H} NMR** (151 MHz, $CDCl_3$) δ 167.35, 66.49, 31.92, 29.63, 29.55, 29.48, 29.35, 29.18, 28.42, 25.95, 25.75, 22.70, 14.13.

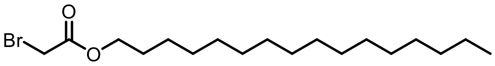


**2-C16-L1**

General procedure A. Yield: 365 mg (1.0 mmol, >99%), White solid, PE/EA = 30:1

**$^1$H NMR** (600 MHz, Chloroform-*d*) δ 4.10 (t, $J$ = 6.7 Hz, 2H), 3.76 (s, 2H), 1.63 – 1.55 (m, 2H), 1.19 (s, 26H), 0.81 (t, $J$ = 7.0 Hz, 3H).

**$^{13}$C{$^1$H} NMR** (151 MHz, $CDCl_3$) δ 167.35, 66.49, 31.94, 29.71, 29.69, 29.67, 29.64, 29.56, 29.49, 29.37, 29.19, 28.42, 25.95, 25.75, 22.70, 14.13.

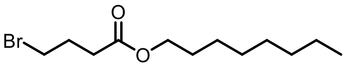


**2-C8-L3**

General procedure A. Yield: 286 mg (1.0 mmol, >99%), Colorless oil, PE/EA = 20:1

**$^1$H NMR** (600 MHz, Chloroform-*d*) δ 4.01 (t, $J$ = 6.8 Hz, 2H), 3.40 (t, $J$ = 6.5 Hz, 2H), 2.43 (t, $J$ = 7.2 Hz, 2H), 2.11 (p, $J$ = 6.8 Hz, 2H), 1.59 – 1.53 (m, 2H), 1.31 – 1.17 (m, 10H), 0.82 (t, $J$ = 7.1 Hz, 3H).

**$^{13}$C{$^1$H} NMR** (151 MHz, $CDCl_3$) δ 172.64, 64.81, 32.76, 32.52, 31.78, 29.20, 29.18, 28.61, 27.81, 25.91, 22.64, 14.09.

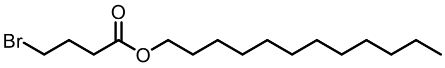


**2-C12-L3**

General procedure A. Yield: 335 mg (1.0 mmol, >99%), Colorless oil, PE/EA = 30:1

**$^1$H NMR** (600 MHz, Chloroform-*d*) δ 4.01 (t, *J* = 6.8 Hz, 2H), 3.40 (t, *J* = 6.4 Hz, 2H), 2.43 (t, *J* = 7.2 Hz, 2H), 2.11 (p, *J* = 6.8 Hz, 2H), 1.59 – 1.52 (m, 2H), 1.32 – 1.11 (m, 18H), 0.81 (t, *J* = 7.0 Hz, 3H).

**$^{13}$C{$^1$H} NMR** (151 MHz, $CDCl_3$) δ 172.64, 64.82, 32.76, 32.52, 31.92, 29.65, 29.63, 29.57, 29.52, 29.35, 29.25, 28.61, 27.81, 25.91, 22.70, 14.13.

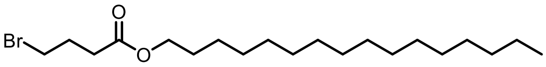


**2-C16-L3**

General procedure A. Yield: 401 mg (1.0 mmol, >99%), White solid, PE/EA = 30:1

**$^1$H NMR** (600 MHz, Chloroform-*d*) δ 4.01 (t, *J* = 6.8 Hz, 2H), 3.40 (t, *J* = 6.4 Hz, 2H), 2.43 (t, *J* = 7.2 Hz, 2H), 2.11 (p, *J* = 6.9 Hz, 2H), 1.59 – 1.51 (m, 2H), 1.19 (s, 26H), 0.81 (t, *J* = 7.0 Hz, 3H).

**$^{13}$C{$^1$H} NMR** (151 MHz, $CDCl_3$) δ 172.64, 64.82, 32.75, 32.52, 31.94, 29.70, 29.68, 29.67, 29.65, 29.58, 29.52, 29.37, 29.25, 28.61, 27.81, 25.92, 22.70, 14.13.

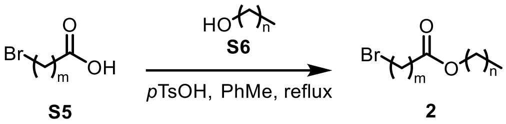


**General procedure B**: Alternative synthesis of bromo-esters **2**

A round-bottom flask containing a solution of bromo-acid (**S5**, 1.2mmol, 1.2 eq.), aliphatic alcohol (**S6**, 1.0 mmol, 1.0 eq.) and *p*-toluenesulfonic acid monohydrate (19 mg, 0.1 mmol, 10 mol%) in PhMe (10 mL, 0.1 M) was equipped with a Dean-Stark apparatus and a reflux condenser. The mixture was then refluxed for 15 h, cooled to RT and concentrated under reduced pressure. The residue was purified by silica gel flash column chromatography to give bromo-ester **2**.

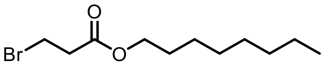


**2-C8-L2**

General procedure B. Yield: 259 mg (1.0 mmol, 98%), Colorless oil, PE/EA = 20:1

**$^1$H NMR** (600 MHz, Chloroform-*d*) δ 4.09 – 4.03 (m, 2H), 3.51 (td, *J* = 6.9, 1.3 Hz, 2H), 2.85 (td, *J* = 6.9, 1.3 Hz, 2H), 1.62 – 1.53 (m, 2H), 1.33 – 1.10 (m, 10H), 0.84 – 0.79 (m, 3H).

**$^{13}C\{^{1}H\}$ NMR** (151 MHz, $CDCl_3$) δ 170.61, 65.21, 37.81, 31.78, 29.17, 28.56, 25.99, 25.87, 22.64, 14.09.

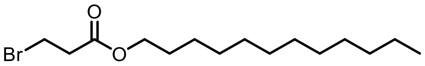


**2-C12-L2**

General procedure B. Yield: 303 mg (1.0 mmol, 95%), Colorless oil, PE/EA = 30:1

**$^{1}H$ NMR** (600 MHz, Chloroform-*d*) δ 4.05 (t, *J* = 6.7 Hz, 2H), 3.51 (t, *J* = 6.9 Hz, 2H), 2.84 (t, *J* = 6.9 Hz, 2H), 1.61 – 1.54 (m, 2H), 1.29 – 1.15 (m, 18H), 0.81 (t, *J* = 7.1 Hz, 3H).

**$^{13}C\{^{1}H\}$ NMR** (151 MHz, $CDCl_3$) δ 170.61, 65.21, 37.81, 31.92, 29.65, 29.63, 29.57, 29.51, 29.35, 29.22, 28.57, 25.99, 25.88, 22.70, 14.13.

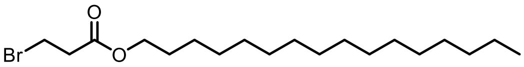


**2-C16-L2**

General procedure B. Yield: 366 mg (1.0 mmol, 97%), White solid, PE/EA = 30:1

**$^{1}H$ NMR** (600 MHz, Chloroform-*d*) δ 4.05 (t, *J* = 6.8 Hz, 2H), 3.51 (t, *J* = 6.9 Hz, 2H), 2.84 (t, *J* = 6.9 Hz, 2H), 1.61 – 1.54 (m, 2H), 1.19 (s, 26H), 0.81 (t, *J* = 7.0 Hz, 3H).

**$^{13}C\{^{1}H\}$ NMR** (151 MHz, $CDCl_3$) δ 170.61, 65.21, 37.81, 31.94, 29.70, 29.68, 29.67, 29.65, 29.58, 29.51, 29.37, 29.22, 28.57, 25.99, 25.88, 22.70, 14.13.

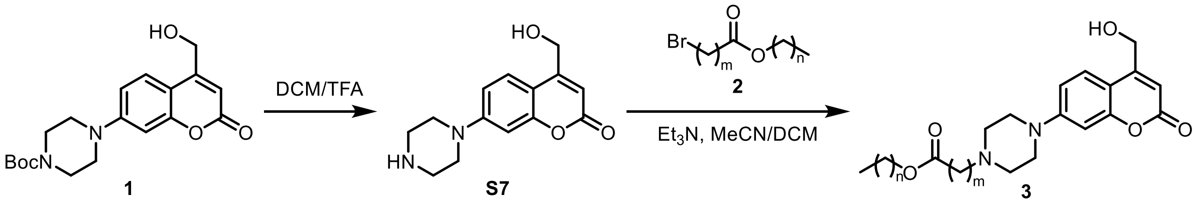


**General procedure C**: Synthesis of lipid-coumarin-OH **3**

Compound **1** (36.0 mg, 0.1 mmol, 1.0 eq) was dissolved in DCM/TFA (2:1, 1 mL in total, 0.1 M), and the resulting solution was stirred at RT for 30 min. The mixture was concentrated under reduced pressure, and the residue was concentrated azeotropically with PhMe three times to give crude product **S7**.

The above crude product was dissolved in MeCN/DCM (1:1, 2 mL in total, 0.05 M). To the solution was added the bromo-ester (0.3 mmol, 3.0 eq.) and $Et_3N$ (50 mg, 0.5 mmol, 5.0 eq.). The resulting mixture was stirred at RT for 18 h, concentrated under reduced pressure and purified by silica gel flash column chromatography to give lipid-coumarin-OH **3**.

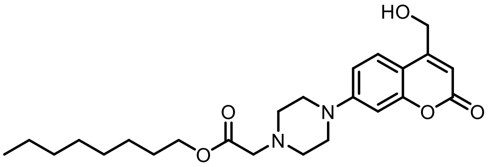


**3-C8-L1**

General procedure C. Yield 31.4 mg (0.07 mmol, 73%), Light-yellow solid, PE/Acetone = 5:1

**$^1$H NMR** (600 MHz, Chloroform-*d*) δ 7.30 (d, *J* = 8.4 Hz, 1H), 6.72 (dd, *J* = 8.4, 2.6 Hz, 1H), 6.65 (d, *J* = 2.5 Hz, 1H), 6.30 (t, *J* = 1.4 Hz, 1H), 4.78 (dd, *J* = 3.1, 1.2 Hz, 2H), 4.07 (t, *J* = 6.8 Hz, 2H), 3.35 – 3.28 (m, 4H), 3.23 (s, 2H), 2.70 (t, *J* = 5.1 Hz, 4H), 1.60 – 1.55 (m, 2H), 1.28 – 1.20 (m, 10H), 0.83 – 0.80 (m, 3H).

**$^{13}$C{$^1$H} NMR** (151 MHz, $CDCl_3$) δ 170.01, 161.97, 155.60, 154.18, 153.41, 124.21, 111.46, 108.94, 107.70, 101.53, 65.07, 60.94, 59.08, 52.38, 47.33, 31.77, 29.18, 28.59, 25.89, 22.65, 14.11.

**HRMS** (ESI+) m/z: $[M+H]^+$ calcd. for $C_{24}H_{35}N_2O_5^+$, 431.2540; found, 431.2543

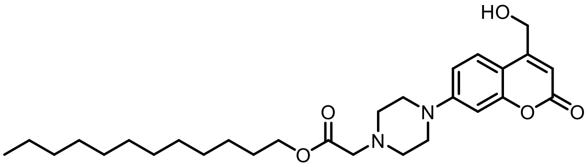


**3-C12-L1**

General procedure C. Yield 34.4 mg (0.07 mmol, 71%), Light-yellow solid, PE/Acetone = 5:1

**$^1$H NMR** (600 MHz, DMSO-$d_6$) δ 7.48 (d, *J* = 9.0 Hz, 1H), 6.94 (dd, *J* = 9.0, 2.5 Hz, 1H), 6.83 (d, *J* = 2.5 Hz, 1H), 6.17 (t, *J* = 1.5 Hz, 1H), 5.54 (t, *J* = 5.6 Hz, 1H), 4.69 (dd, *J* = 5.6, 1.6 Hz, 2H), 4.04 (t, *J* = 6.6 Hz, 2H), 3.34 (dd, *J* = 5.9, 4.3 Hz, 4H), 3.29 (s, 2H), 2.64 (t, *J* = 5.1 Hz, 4H), 1.59 – 1.53 (m, 2H), 1.34 – 1.17 (m, 18H), 0.84 (t, *J* = 7.1 Hz, 3H).

**$^{13}$C{$^1$H} NMR** (151 MHz, DMSO) δ 170.44, 161.37, 157.16, 155.52, 153.65, 125.28, 111.64, 108.47, 106.15, 100.74, 64.32, 59.51, 58.75, 51.94, 47.34, 31.76, 29.51, 29.49, 29.42, 29.39, 29.18, 29.05, 28.57, 25.84, 22.56, 14.42.

**HRMS** (ESI+) m/z: $[M+H]^+$ calcd. for $C_{28}H_{43}N_2O_5^+$, 487.3166; found, 487.3173

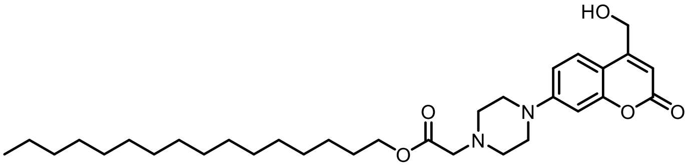


**3-C16-L1**

General procedure C. Yield 39.7 mg (0.07 mmol, 74%), Light-yellow solid, PE/Acetone = 5:1

**$^{1}$H NMR** (600 MHz, Chloroform-*d*) δ 7.30 (d, *J* = 8.9 Hz, 1H), 6.72 (dd, *J* = 8.9, 2.6 Hz, 1H), 6.65 (d, *J* = 2.6 Hz, 1H), 6.31 (t, *J* = 1.5 Hz, 1H), 4.78 (d, *J* = 1.4 Hz, 2H), 4.07 (t, *J* = 6.8 Hz, 2H), 3.37 – 3.29 (m, 4H), 3.24 (s, 2H), 2.76 – 2.63 (m, 4H), 1.60 – 1.55 (m, 2H), 1.18 (s, 26H), 0.81 (t, *J* = 7.0 Hz, 3H).

**$^{13}$C{$^{1}$H} NMR** (151 MHz, $CDCl_3$) δ 170.01, 161.99, 155.67, 154.16, 153.45, 124.27, 111.53, 109.02, 107.77, 101.61, 65.17, 61.01, 52.44, 47.38, 32.01, 29.78, 29.74, 29.72, 29.65, 29.59, 29.45, 29.30, 28.65, 25.96, 22.78, 14.21.

**HRMS** (ESI+) m/z: $[M+H]^+$ calcd. for $C_{32}H_{51}N_2O_5^+$, 543.3792; found, 543.3795

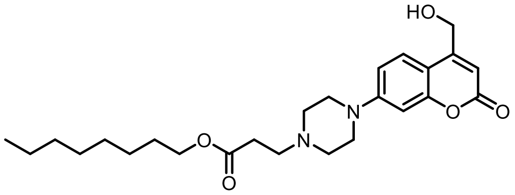


**3-C8-L2**

General procedure C. Yield 33.4 mg (0.08 mmol, 75%), Light-yellow solid, DCM/EA/MeOH = 50:50:1

**$^{1}$H NMR** (600 MHz, DMSO-$d_6$) δ 7.48 (d, *J* = 9.0 Hz, 1H), 6.94 (dd, *J* = 9.0, 2.5 Hz, 1H), 6.82 (d, *J* = 2.5 Hz, 1H), 6.17 (t, *J* = 1.5 Hz, 1H), 5.54 (t, *J* = 5.6 Hz, 1H), 4.69 (dd, *J* = 5.6, 1.6 Hz, 2H), 4.02 (t, *J* = 6.5 Hz, 2H), 3.29 (dd, *J* = 6.0, 4.3 Hz, 4H), 2.61 (t, *J* = 7.0 Hz, 2H), 2.52 – 2.51 (m, 4H), 2.50 – 2.48 (m, 2H), 1.59 – 1.52 (m, 2H), 1.33 – 1.16 (m, 10H), 0.84 – 0.79 (m, 3H).

**$^{13}$C{$^{1}$H} NMR** (151 MHz, DMSO) δ 171.36, 160.29, 156.09, 154.41, 152.64, 124.19, 110.53, 107.42, 105.09, 99.60, 63.12, 58.42, 52.56, 51.45, 46.24, 31.29, 30.62, 28.04, 27.59, 24.80, 21.45, 13.31.

**HRMS** (ESI+) m/z: $[M+H]^+$ calcd. for $C_{25}H_{37}N_2O_5^+$, 445.2697; found, 445.2700

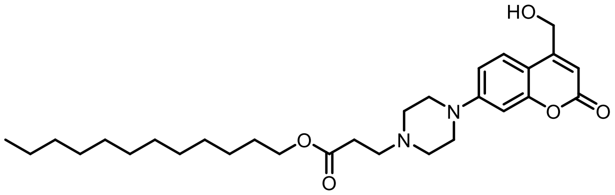


**3-C12-L2**

General procedure C. Yield 37.2 mg (0.07 mmol, 74%), Light-yellow solid, DCM/EA/MeOH = 50:50:1

**$^{1}$H NMR** (600 MHz, DMSO-$d_6$) δ 7.47 (d, *J* = 9.0 Hz, 1H), 6.94 (dd, *J* = 9.1, 2.5 Hz, 1H), 6.82 (d, *J* = 2.5 Hz, 1H), 6.17 (t, *J* = 1.5 Hz, 1H), 5.54 (t, *J* = 5.5 Hz, 1H), 4.68 (dd, *J* = 5.6, 1.6 Hz,

2H), 4.02 (t, *J* = 6.5 Hz, 2H), 3.29 (t, *J* = 5.1 Hz, 4H), 2.61 (t, *J* = 7.0 Hz, 2H), 2.52 – 2.51 (m, 4H), 2.49 (m, 2H), 1.59 – 1.51 (m, 2H), 1.42 – 1.07 (m, 18H), 0.83 (t, *J* = 7.1 Hz, 3H).

**$^{13}C\{^{1}H\}$ NMR** (151 MHz, DMSO) δ 172.44, 161.37, 157.15, 155.50, 153.71, 125.25, 111.60, 108.51, 106.17, 100.67, 64.18, 59.50, 53.66, 52.54, 47.30, 32.39, 31.76, 29.50, 29.48, 29.46, 29.17, 29.14, 28.67, 25.86, 22.55, 14.42.

**HRMS** (ESI+) m/z: $[M+H]^+$ calcd. for $C_{29}H_{45}N_2O_5^+$, 501.3323; found, 501.3325

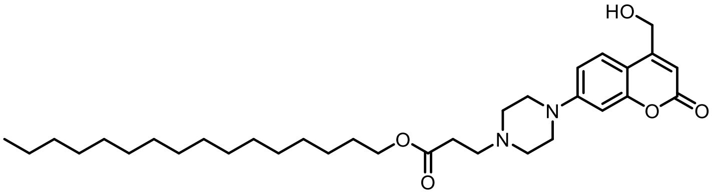


**3-C16-L2**

General procedure C. Yield 37.0 mg (0.07 mmol, 67%), Light-yellow solid, DCM/EA/MeOH = 50:50:1

**$^{1}H$ NMR** (600 MHz, DMSO-$d_6$) δ 7.47 (d, *J* = 9.0 Hz, 1H), 6.93 (dd, *J* = 9.0, 2.6 Hz, 1H), 6.81 (d, *J* = 2.5 Hz, 1H), 6.16 (t, *J* = 1.5 Hz, 1H), 5.54 (t, *J* = 5.6 Hz, 1H), 4.68 (dd, *J* = 5.6, 1.6 Hz, 2H), 4.02 (t, *J* = 6.5 Hz, 2H), 3.29 (dd, *J* = 6.0, 4.2 Hz, 4H), 2.61 (t, *J* = 7.0 Hz, 2H), 2.51 (m, 4H), 2.49 – 2.47 (m, 2H), 1.55 (dt, *J* = 8.2, 6.5 Hz, 2H), 1.35 – 1.12 (m, 26H), 0.85 (t, *J* = 7.1 Hz, 3H).

**$^{13}C\{^{1}H\}$ NMR** (151 MHz, DMSO) δ 171.35, 160.28, 156.06, 154.41, 152.62, 124.16, 110.51, 107.42, 105.09, 99.60, 63.09, 58.42, 52.58, 51.46, 46.22, 31.32, 30.68, 28.42, 28.38, 28.36, 28.09, 28.04, 27.58, 24.77, 21.48, 13.34.

**HRMS** (ESI+) m/z: $[M+H]^+$ calcd. for $C_{33}H_{53}N_2O_5^+$, 557.3949; found, 557.3950

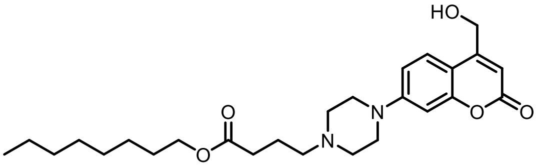


**3-C8-L3**

General procedure C. Yield 15.3 mg (0.03 mmol, 33%), Light-yellow solid, DCM/EA/MeOH = 25:25:1

**$^{1}H$ NMR** (600 MHz, DMSO-$d_6$) δ 7.48 (d, *J* = 9.0 Hz, 1H), 6.94 (dd, *J* = 9.0, 2.5 Hz, 1H), 6.81 (d, *J* = 2.5 Hz, 1H), 6.16 (t, *J* = 1.5 Hz, 1H), 5.54 (t, *J* = 5.6 Hz, 1H), 4.69 (dd, *J* = 5.6, 1.6 Hz, 2H), 3.99 (t, *J* = 6.6 Hz, 2H), 3.30 (t, *J* = 5.2 Hz, 4H), 2.46 (t, *J* = 5.1 Hz, 4H), 2.32 (td, *J* = 7.2, 2.3 Hz, 4H), 1.72 (p, *J* = 7.0 Hz, 2H), 1.58 – 1.53 (m, 2H), 1.30 – 1.19 (m, 10H), 0.86 – 0.81 (m, 3H).

**$^{13}C\{^{1}H\}$ NMR** (151 MHz, DMSO) δ 173.42, 161.38, 157.18, 155.50, 153.75, 125.28, 111.57, 108.46, 106.13, 100.62, 64.17, 59.51, 57.36, 52.77, 47.34, 32.02, 31.66, 29.07, 28.61, 25.89, 22.53, 22.12, 14.41.

**HRMS** (ESI+) m/z: $[M+H]^+$ calcd. for $C_{26}H_{39}N_2O_5^+$, 459.2853; found, 459.2857

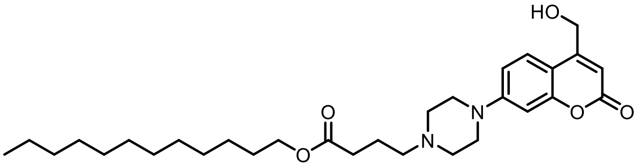


**3-C12-L3**

General procedure C. Yield 15.5 mg (0.03 mmol, 30%), Light-yellow solid, DCM/EA/MeOH = 25:25:1

**$^{1}H$ NMR** (600 MHz, DMSO-$d_6$) δ 7.48 (d, *J* = 9.0 Hz, 1H), 6.93 (dd, *J* = 9.0, 2.5 Hz, 1H), 6.81 (d, *J* = 2.5 Hz, 1H), 6.16 (t, *J* = 1.5 Hz, 1H), 5.54 (t, *J* = 5.5 Hz, 1H), 4.68 (dd, *J* = 5.5, 1.6 Hz, 2H), 3.99 (t, *J* = 6.6 Hz, 2H), 3.30 (t, *J* = 5.2 Hz, 4H), 2.46 (t, *J* = 5.2 Hz, 4H), 2.35 – 2.29 (m, 4H), 1.72 (p, *J* = 7.1 Hz, 2H), 1.58 – 1.52 (m, 2H), 1.21 (s, 18H), 0.84 (t, *J* = 7.0 Hz, 3H).

**$^{13}C\{^{1}H\}$ NMR** (151 MHz, DMSO) δ 173.41, 161.38, 157.17, 155.51, 153.74, 125.26, 111.56, 108.46, 106.14, 100.62, 64.16, 59.50, 57.35, 52.78, 47.34, 32.02, 31.76, 29.49, 29.47, 29.41, 29.18, 29.09, 28.60, 25.88, 22.56, 22.13, 14.42.

**HRMS** (ESI+) m/z: $[M+H]^+$ calcd. for $C_{30}H_{47}N_2O_5^+$, 515.3479; found, 515.3482

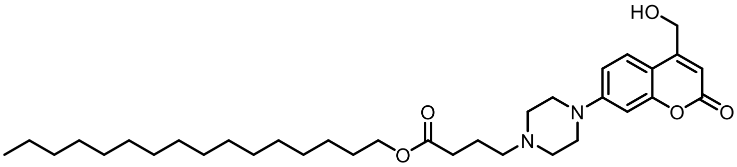


**3-C16-L3**

General procedure C. Yield 21.8 mg (0.04 mmol, 38%), Light-yellow solid, DCM/EA/MeOH = 25:25:1

**$^{1}H$ NMR** (600 MHz, DMSO-$d_6$) δ 7.47 (d, *J* = 9.0 Hz, 1H), 6.93 (dd, *J* = 9.1, 2.5 Hz, 1H), 6.81 (d, *J* = 2.5 Hz, 1H), 6.16 (t, *J* = 1.5 Hz, 1H), 5.54 (t, *J* = 5.5 Hz, 1H), 4.68 (dd, *J* = 5.5, 1.6 Hz, 2H), 3.99 (t, *J* = 6.6 Hz, 2H), 3.30 (t, *J* = 5.2 Hz, 4H), 2.46 (t, *J* = 5.1 Hz, 4H), 2.32 (td, *J* = 7.1, 2.5 Hz, 4H), 1.72 (p, *J* = 7.1 Hz, 2H), 1.55 (p, *J* = 6.5 Hz, 2H), 1.21 (s, 26H), 0.84 (t, *J* = 7.0 Hz, 3H).

**$^{13}C\{^{1}H\}$ NMR** (151 MHz, DMSO) δ 173.40, 161.37, 157.15, 155.50, 153.74, 125.25, 111.56, 108.46, 106.14, 100.62, 64.16, 59.50, 57.35, 52.78, 47.34, 32.02, 31.76, 29.51, 29.49, 29.46, 29.38, 29.17, 29.07, 28.59, 25.87, 22.56, 22.14, 14.43.

**HRMS** (ESI+) m/z: $[M+H]^+$ calcd. for $C_{34}H_{55}N_2O_5^+$, 571.4105; found, 571.4112

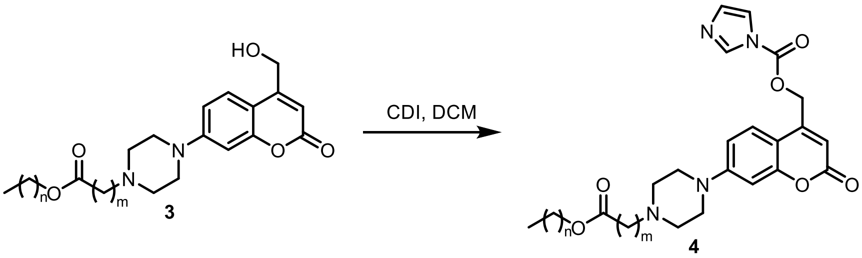


**General procedure D**: Synthesis of coumarin-imidazole carbamate **4**

Under $N_2$, to a solution of lipid-coumarin-OH (**3**, 0.1 mmol, 1.0 eq.) in dry degassed DCM (1.5 mL) cooled to 0 °C was added a solution of 1,1′-Carbonyldiimidazole (26.0 mg, 0.16 mmol, 1.6 eq.) in dry degassed DCM (0.5 mL, 0.05 M in total). The mixture was allowed to warm up to RT and stirred for 3 h. The reaction was washed three times with water, washed again with brine, dried over $MgSO_4$ and filtered. The solvent was then evaporated under reduced pressure to give coumarin-imidazole carbamate **4**, which was deemed sufficiently pure by $^1H$ NMR spectroscopy and was used directly for RNA modification without further purification..

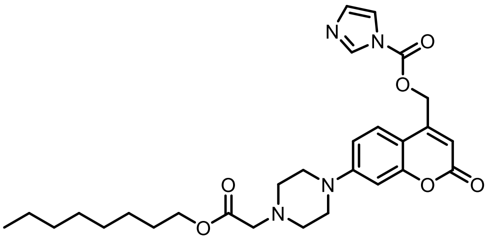

**4-C8-L1**

General procedure D, Light-yellow solid

**$^1H$ NMR** (600 MHz, Chloroform-*d*) δ 8.19 (t, *J* = 1.1 Hz, 1H), 7.47 (t, *J* = 1.5 Hz, 1H), 7.37 (d, *J* = 8.9 Hz, 1H), 7.12 (dd, *J* = 1.7, 0.8 Hz, 1H), 6.84 (dd, *J* = 9.0, 2.6 Hz, 1H), 6.75 (d, *J* = 2.5 Hz, 1H), 6.26 (t, *J* = 1.3 Hz, 1H), 5.54 (d, *J* = 1.3 Hz, 2H), 4.14 (t, *J* = 6.8 Hz, 2H), 3.42 (t, *J* = 5.2 Hz, 4H), 3.29 (s, 2H), 2.81 – 2.71 (m, 4H), 1.68 – 1.62 (m, 2H), 1.33 – 1.25 (m, 10H), 0.90 – 0.85 (m, 3H).

**$^{13}C\{^1H\}$ NMR** (151 MHz, $CDCl_3$) δ 170.12, 160.91, 155.93, 153.80, 148.09, 147.06, 137.15, 131.26, 124.11, 117.08, 111.56, 109.42, 107.91, 101.42, 65.00, 64.67, 59.16, 52.34, 47.25, 31.77, 29.17, 28.60, 25.89, 22.64, 14.10.

**HRMS** (ESI+) m/z: $[M+H]^+$ calcd. for $C_{28}H_{37}N_4O_6^+$, 525.2708; found, 525.2716

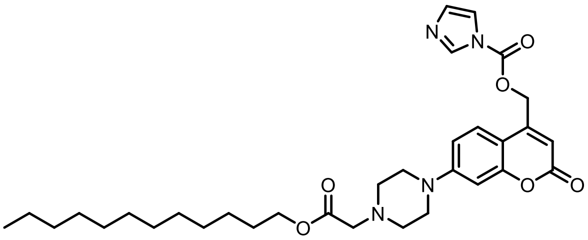


**4-C12-L1**

General procedure D, Light-yellow solid

**$^{1}$H NMR** (600 MHz, Chloroform-*d*) δ 8.19 (s, 1H), 7.47 (t, *J* = 1.5 Hz, 1H), 7.37 (d, *J* = 9.0 Hz, 1H), 7.14 – 7.11 (m, 1H), 6.84 (dd, *J* = 9.0, 2.6 Hz, 1H), 6.76 (d, *J* = 2.5 Hz, 1H), 6.26 (t, *J* = 1.3 Hz, 1H), 5.53 (d, *J* = 1.3 Hz, 2H), 4.14 (t, *J* = 6.8 Hz, 2H), 3.47 – 3.37 (m, 4H), 3.29 (s, 2H), 2.80 – 2.70 (m, 4H), 1.65 (p, *J* = 6.8 Hz, 2H), 1.35 – 1.22 (m, 18H), 0.88 (t, *J* = 7.0 Hz, 3H).

**$^{13}$C{$^{1}$H} NMR** (151 MHz, $CDCl_3$) δ 170.11, 160.89, 155.93, 153.79, 148.10, 147.05, 137.15, 131.27, 124.10, 117.08, 111.56, 109.42, 107.91, 101.43, 65.00, 64.67, 59.16, 52.34, 47.25, 31.92, 29.71, 29.64, 29.57, 29.51, 29.35, 29.22, 28.60, 25.89, 22.69, 14.13.

**HRMS** (ESI+) m/z: $[M+H]^+$ calcd. for $C_{32}H_{45}N_4O_6^+$, 581.3334; found, 581.3346

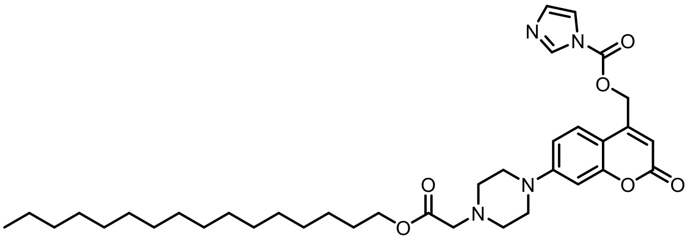


**4-C16-L1**

General procedure D, Light-yellow solid

**$^{1}$H NMR** (600 MHz, Chloroform-*d*) δ 8.20 (s, 1H), 7.47 (t, *J* = 1.5 Hz, 1H), 7.37 (d, *J* = 9.0 Hz, 1H), 7.12 (d, *J* = 2.2 Hz, 1H), 6.84 (dd, *J* = 8.9, 2.6 Hz, 1H), 6.76 (d, *J* = 2.5 Hz, 1H), 6.26 (t, *J* = 1.3 Hz, 1H), 5.53 (d, *J* = 1.4 Hz, 2H), 4.14 (t, *J* = 6.8 Hz, 2H), 3.47 – 3.37 (m, 4H), 3.29 (s, 2H), 2.81 – 2.69 (m, 4H), 1.64 (q, *J* = 6.9 Hz, 2H), 1.26 (s, 26H), 0.88 (t, *J* = 7.0 Hz, 3H).

**$^{13}$C{$^{1}$H} NMR** (151 MHz, $CDCl_3$) δ 170.10, 160.90, 155.93, 153.79, 148.09, 147.04, 137.15, 131.24, 124.10, 117.08, 111.56, 109.42, 107.91, 101.43, 65.01, 64.67, 59.14, 52.33, 47.24, 31.93, 29.70, 29.68, 29.66, 29.65, 29.57, 29.52, 29.37, 29.22, 28.60, 25.89, 22.70, 14.13.

**HRMS** (ESI+) m/z: $[M+H]^+$ calcd. for $C_{36}H_{53}N_4O_6^+$, 637.3960; found, 637.3970

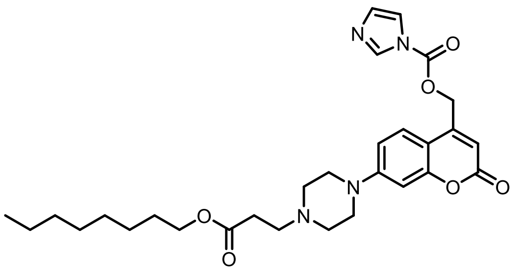


**4-C8-L2**

General procedure D, Light-yellow solid

**$^1$H NMR** (600 MHz, DMSO-$d_6$) δ 8.38 (t, *J* = 1.1 Hz, 1H), 7.70 (t, *J* = 1.5 Hz, 1H), 7.62 (d, *J* = 9.1 Hz, 1H), 7.11 (dd, *J* = 1.7, 0.9 Hz, 1H), 6.99 (dd, *J* = 9.1, 2.5 Hz, 1H), 6.87 (d, *J* = 2.5 Hz, 1H), 6.34 (t, *J* = 1.3 Hz, 1H), 5.65 (d, *J* = 1.3 Hz, 2H), 4.02 (t, *J* = 6.5 Hz, 2H), 3.37 – 3.33 (m, 4H), 2.62 (t, *J* = 7.1 Hz, 2H), 2.54 – 2.51 (m, 4H), 2.50 – 2.48 (m, 2H), 1.59 – 1.53 (m, 2H), 1.32 – 1.20 (m, 10H), 0.83 – 0.80 (m, 3H).

**$^{13}$C{$^1$H} NMR** (151 MHz, DMSO) δ 171.36, 159.69, 154.69, 152.86, 148.11, 147.28, 136.90, 129.86, 124.79, 117.11, 110.64, 107.27, 106.67, 99.53, 64.21, 63.12, 52.54, 51.42, 46.08, 31.27, 30.61, 28.03, 27.58, 24.79, 21.44, 13.30.

**HRMS** (ESI+) m/z: $[M+H]^+$ calcd. for $C_{29}H_{39}N_4O_6^+$, 539.2864; found, 539.2870

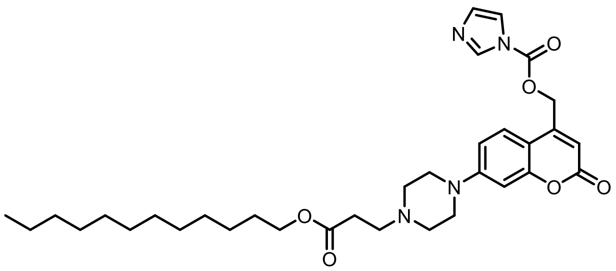


**4-C12-L2**

General procedure D, Light-yellow solid

**$^1$H NMR** (600 MHz, DMSO-$d_6$) δ 8.40 – 8.37 (m, 1H), 7.70 (t, *J* = 1.6 Hz, 1H), 7.62 (d, *J* = 9.0 Hz, 1H), 7.12 – 7.09 (m, 1H), 6.99 (dd, *J* = 9.1, 2.5 Hz, 1H), 6.87 (d, *J* = 2.5 Hz, 1H), 6.34 (t, *J* = 1.4 Hz, 1H), 5.65 (d, *J* = 1.3 Hz, 2H), 4.02 (t, *J* = 6.5 Hz, 2H), 3.35 – 3.33 (m, 4H), 2.62 (t, *J* = 7.0 Hz, 2H), 2.53 – 2.51 (m, 4H), 2.50 – 2.48 (m, 2H), 1.58 – 1.52 (m, 2H), 1.29 – 1.17 (m, 18H), 0.83 (t, *J* = 7.1 Hz, 3H).

**$^{13}$C{$^1$H} NMR** (151 MHz, DMSO) δ 171.34, 159.68, 154.70, 152.86, 148.08, 147.28, 136.89, 129.87, 124.78, 117.10, 110.63, 107.29, 106.68, 99.52, 64.20, 63.10, 52.55, 51.43, 46.07, 31.28, 30.67, 28.42, 28.40, 28.38, 28.09, 28.06, 27.58, 24.78, 21.48, 21.47, 13.32.

**HRMS** (ESI+) m/z: $[M+H]^+$ calcd. for $C_{33}H_{47}N_4O_6^+$, 595.3490; found, 595.3495

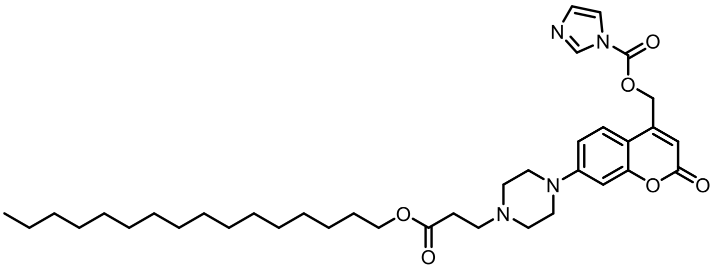


**4-C16-L2**

General procedure D, Light-yellow solid

**$^1$H NMR** (600 MHz, DMSO-$d_6$) δ 8.38 (t, *J* = 1.1 Hz, 1H), 7.70 (t, *J* = 1.5 Hz, 1H), 7.62 (d, *J* = 9.0 Hz, 1H), 7.12 – 7.09 (m, 1H), 6.99 (dd, *J* = 9.1, 2.5 Hz, 1H), 6.87 (d, *J* = 2.5 Hz, 1H), 6.34 (t, *J* = 1.4 Hz, 1H), 5.65 (d, *J* = 1.3 Hz, 2H), 4.02 (t, *J* = 6.5 Hz, 2H), 3.34 – 3.33 (m, 4H), 2.64 – 2.59 (m, 2H), 2.52 – 2.51 (m, 4H), 2.49 – 2.46 (m, 2H), 1.57 – 1.53 (m, 2H), 1.34 – 1.14 (m, 26H), 0.84 (t, *J* = 7.0 Hz, 3H).

**$^{13}$C{$^1$H} NMR** (151 MHz, DMSO) δ 171.35, 159.67, 154.70, 152.86, 148.07, 147.27, 136.89, 134.52, 129.87, 124.77, 117.09, 110.63, 107.28, 106.68, 99.52, 64.20, 63.09, 52.57, 51.44, 46.07, 31.30, 30.66, 28.41, 28.38, 28.36, 28.08, 28.04, 27.58, 24.77, 21.47, 13.33.

**HRMS** (ESI+) m/z: $[M+H]^+$ calcd. for $C_{37}H_{55}N_4O_6^+$, 651.4116; found, 651.4118

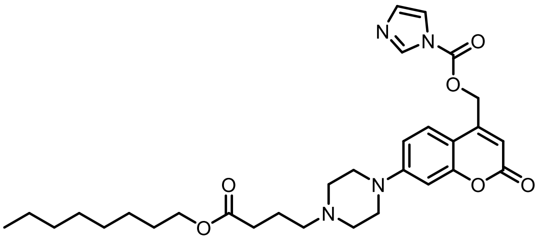


**4-C8-L3**

General procedure D, Light-yellow solid

**$^1$H NMR** (600 MHz, DMSO-$d_6$) δ 8.39 (q, *J* = 1.3 Hz, 1H), 7.71 (q, *J* = 1.9 Hz, 1H), 7.62 (d, *J* = 9.1 Hz, 1H), 7.11 (dt, *J* = 1.7, 1.1 Hz, 1H), 6.99 (dd, *J* = 9.1, 2.5 Hz, 1H), 6.86 (d, *J* = 2.5 Hz, 1H), 6.34 (t, *J* = 1.3 Hz, 1H), 5.65 (d, *J* = 1.4 Hz, 2H), 4.00 (t, *J* = 6.6 Hz, 2H), 3.34 (m, 4H), 2.47 (t, *J* = 5.2 Hz, 4H), 2.33 (td, *J* = 7.1, 2.0 Hz, 4H), 1.72 (p, *J* = 7.1 Hz, 2H), 1.58 – 1.53 (m, 2H), 1.31 – 1.18 (m, 10H), 0.85 – 0.81 (m, 3H).

**$^{13}$C{$^1$H} NMR** (151 MHz, DMSO) δ 172.33, 159.70, 154.70, 152.89, 148.11, 147.28, 136.90, 129.87, 124.79, 117.11, 110.60, 107.22, 106.63, 99.47, 64.21, 63.08, 56.25, 51.66, 46.11, 30.93, 30.57, 27.98, 27.52, 24.80, 21.44, 21.02, 13.32.

**HRMS** (ESI+) m/z: $[M+H]^+$ calcd. for $C_{30}H_{41}N_4O_6^+$, 553.3021; found, 553.3024

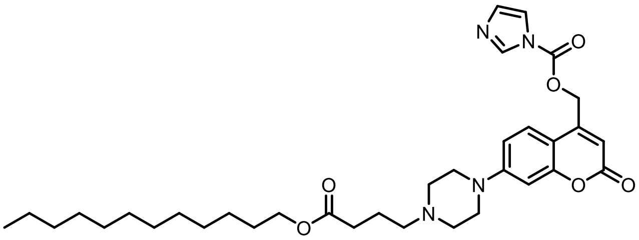


**4-C12-L3**

General procedure D, Light-yellow solid

**$^{1}H$ NMR** (600 MHz, DMSO-$d_6$) δ 8.38 (d, *J* = 1.1 Hz, 1H), 7.70 (t, *J* = 1.5 Hz, 1H), 7.62 (d, *J* = 9.0 Hz, 1H), 7.12 – 7.10 (m, 1H), 6.99 (dd, *J* = 9.1, 2.6 Hz, 1H), 6.86 (d, *J* = 2.5 Hz, 1H), 6.34 (t, *J* = 1.3 Hz, 1H), 5.65 (d, *J* = 1.3 Hz, 2H), 4.00 (t, *J* = 6.6 Hz, 2H), 3.34 (m, 4H), 2.47 (t, *J* = 5.1 Hz, 4H), 2.33 (t, *J* = 7.1 Hz, 4H), 1.72 (p, *J* = 7.1 Hz, 2H), 1.54 (q, *J* = 6.6 Hz, 2H), 1.30 – 1.20 (m, 18H), 0.83 (t, *J* = 7.0 Hz, 3H).

**$^{13}C\{^{1}H\}$ NMR** (151 MHz, DMSO) δ 172.32, 159.69, 154.71, 152.87, 148.09, 147.28, 136.90, 129.87, 124.78, 117.10, 110.60, 107.24, 106.63, 99.47, 64.21, 63.08, 56.24, 51.65, 46.09, 30.92, 30.67, 28.40, 28.39, 28.32, 28.09, 28.00, 27.51, 24.79, 21.47, 21.00, 13.32.

**HRMS** (ESI+) m/z: $[M+H]^+$ calcd. for $C_{34}H_{49}N_4O_6^+$, 609.3647; found, 609.3653

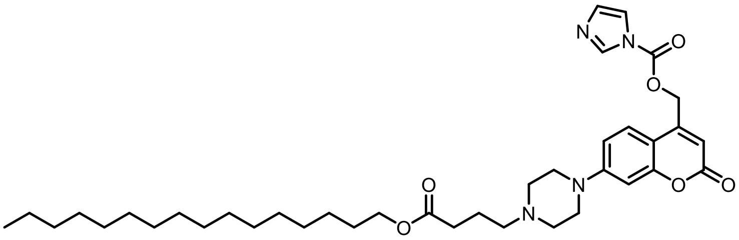


**4-C16-L3**

General procedure D, Light-yellow solid

**$^{1}H$ NMR** (600 MHz, DMSO-$d_6$) δ 8.40 – 8.37 (m, 1H), 7.71 (dt, *J* = 3.1, 1.5 Hz, 1H), 7.62 (d, *J* = 9.0 Hz, 1H), 7.12 – 7.09 (m, 1H), 6.99 (dd, *J* = 9.1, 2.5 Hz, 1H), 6.86 (d, *J* = 2.6 Hz, 1H), 6.34 (t, *J* = 1.3 Hz, 1H), 5.65 (d, *J* = 1.2 Hz, 2H), 4.00 (t, *J* = 6.6 Hz, 2H), 3.34 (m, 4H), 2.46 (t, *J* = 5.2 Hz, 4H), 2.32 (td, *J* = 7.1, 2.1 Hz, 4H), 1.72 (p, *J* = 7.1 Hz, 2H), 1.55 (p, *J* = 6.7 Hz, 2H), 1.22 (m, 26H), 0.84 (t, *J* = 7.0 Hz, 3H).

**$^{13}C\{^{1}H\}$ NMR** (151 MHz, DMSO) δ 172.32, 159.68, 154.70, 152.88, 148.09, 147.28, 136.89, 129.87, 124.78, 117.09, 110.59, 107.23, 106.63, 99.47, 64.20, 63.07, 56.25, 51.67, 46.11, 30.94, 30.66, 28.40, 28.37, 28.34, 28.29, 28.08, 27.98, 27.50, 24.78, 21.47, 21.03, 13.33.

**HRMS** (ESI+) m/z: $[M+H]^+$ calcd. for $C_{38}H_{57}N_4O_6^+$, 665.4273; found, 665.4276

#### Determination of Apparent pKa by TNS Assay

The apparent pKa values of the lipid–coumarin precursors bearing a free hydroxyl group were determined using a TNS fluorescence assay adapted from a previously reported method.[3] A series of buffers containing 10 mM each of citrate, phosphate, and borate, and 150 mM NaCl, with pH values ranging from 3.0 to 9.5 in 0.5-unit increments, was prepared. TNS was dissolved in DMSO to prepare a 300 μM stock solution. Each acylation reagent in its free-hydroxyl form was dissolved in DMSO to prepare a 1 mM stock solution and subsequently diluted with water to 50 μM. For each measurement, 90 μL of buffer, 2 μL of TNS stock solution, and 10 μL of acylation reagent solution were added to a 96-well plate. Fluorescence was measured using a Synergy H1 microplate reader (BioTek, USA) at excitation and emission wavelengths of 325 and 435 nm, respectively. Fluorescence intensity was plotted as a function of pH and fitted using a three-parameter logistic equation in GraphPad Prism 10.6.0 (GraphPad Software). The pH corresponding to half of the maximum fluorescence intensity was reported as the apparent pKa.

#### Oligonucleotide Synthesis and ATTO 647N Labeling

Oligonucleotides were synthesized on an ABI 394 DNA/RNA synthesizer (Applied Biosystems, USA) using standard solid-phase phosphoramidite chemistry. Phosphodiester and phosphorothioate linkages were introduced by oxidation with 0.02 M iodine and sulfurization with 0.05 M DDTT, respectively, following the manufacturer's protocols. For fluorescent labeling, 5′-Amino-Modifier C6 was incorporated at the 5′ terminus during synthesis. Following cleavage from the solid support and nucleobase deprotection, the monomethoxytrityl protecting group was removed according to the manufacturer's protocol. The amino-modified oligonucleotide (50 μL, 0.1 mM in 0.2 M carbonate buffer, pH 8–9) was reacted with freshly prepared ATTO 647N NHS ester (30 μL, 5 mg/mL in anhydrous DMSO) at room temperature for 2 h with shaking according to the manufacturer's protocol.

All oligonucleotides were purified by reversed-phase high-performance liquid chromatography (HPLC) using an Agilent HPLC system (Agilent Technologies, USA) equipped with a C18 column. The mobile phases consisted of 0.1 M TEAA (pH 7.0) containing 5% MeCN (solvent A) and 100% MeCN (solvent B). Oligonucleotide concentrations were determined using a NanoDrop OneC Microvolume UV–Vis Spectrophotometer (Thermo Fisher Scientific, USA).

#### Postsynthetic 2′-OH Acylation of SSO

SSO acylation was performed using a previously reported method with modifications.[4] Briefly, 25 μL of 0.1 M acylation reagent in DMF, 50 μL of 80 mM DMAP in DMF, 125 μL of DMF, and 100 μL of SSO solution (20 μM in water) were mixed and incubated at 37 °C for 3 h. Following the reaction, 800 μL of water was added, and the mixture was extracted five times with n-butanol. The aqueous phase was collected and concentrated using an Eppendorf 5301

Vacufuge Concentrator (Eppendorf, Germany) at 45 °C. The resulting acylated SSO was redissolved in RNase-free water, and its concentration was determined by measuring the absorbance at 260 nm using a NanoDrop OneC Microvolume UV–Vis Spectrophotometer (Thermo Fisher Scientific, USA).

#### Preparation of AS1411-SSO Constructs

AS1411–sticky-end constructs (8 μM, 100 μL) in 1× Tris-HCl buffer (pH 7.4) containing 100 mM KCl were heated to 95 °C and gradually cooled to 25 °C at a rate of 1 °C/min using a T100 Thermal Cycler (Bio-Rad, USA). The annealed constructs were then mixed with an equal volume of SSO (8 μM, 100 μL) in the same buffer and incubated at 37 °C for 2 h to allow hybridization. The same procedure was used for both modified and unmodified SSOs. All AS1411–SSO constructs were freshly prepared before use. The oligonucleotide sequences are listed in Tables S1.

#### Circular Dichroism (CD) Spectroscopy

CD measurements were performed following a previously reported method with modifications.[5] Spectra were recorded using a J-1500 circular dichroism spectropolarimeter (JASCO, Japan) at room temperature. AS1411 constructs were prepared as described above and measured at a concentration of 10 μM in 1× Tris-HCl buffer (pH 7.4) containing 100 mM KCl, using a 10 mm quartz cuvette. Spectra were collected over a wavelength range of 220–340 nm at a scan rate of 100 nm/min, with a bandwidth of 1 nm and an integration time of 1 s. Four accumulations were averaged for each measurement.

#### Photoirradiation

Unless otherwise specified, all photoirradiation experiments were performed using an UltraFire 502UV flashlight (395–405 nm) for 5 min.

#### Polyacrylamide Gel Electrophoresis (PAGE)

Denaturing and native PAGE were performed using polyacrylamide gels prepared in 1× Tris-borate-EDTA buffer. Denaturing PAGE was performed using 20% polyacrylamide gels containing 8 M urea, whereas native PAGE was performed using 12% polyacrylamide gels without urea. Electrophoresis was conducted at 300 V for 75 min for denaturing PAGE and at 150 V for 40 min for native PAGE. Following electrophoresis, the gels were stained with 1× SYBR Gold for 5 min and imaged using a GelDoc Go imaging system (Bio-Rad, USA).

#### Cell Culture

HeLa-Luc705 cells were cultured in DMEM supplemented with 10% FBS and 1% penicillin–streptomycin at 37 °C in a humidified atmosphere containing 5% $CO_2$.

#### Confocal Imaging of Intracellular Distribution

HeLa-Luc705 cells were seeded onto the central glass-bottom area of 35 mm glass-bottom dishes (Cellvis, USA) at a density of $2.5 \times 10^4$ cells per dish and cultured for 24 h. Cells were then incubated with the respective modified AS1411–SSO constructs at a final concentration of 400 nM for 24 h. Lysosomes were stained with LysoTracker Red (50 nM) for 10 min at 37 °C. After staining, cells were washed with 1× PBS and imaged in fresh culture medium. Images were acquired using a Zeiss LSM 800 confocal laser scanning microscope (Carl Zeiss, Germany). The coumarin signal was excited at 405 nm and collected at 420–550 nm, whereas LysoTracker Red was excited at 561 nm and collected at 580–650 nm. DIC transmitted-light images were also acquired to assist in assessing cytoplasmic localization.

#### Subcellular Fractionation and Fluorescence Spectroscopy

Subcellular fractionation was performed based on a previously reported Percoll gradient centrifugation method with modifications.[6] HeLa-Luc705 cells ($3 \times 10^6$) were seeded in T75 flasks and cultured for 24 h, followed by incubation with AS1411–SSO constructs (400 nM) for an additional 24 h. Cells were harvested using 0.5% trypsin, collected by centrifugation, and washed once with 1× PBS. The cell pellet was resuspended in 1 mL of 1× PBS containing 0.25 M sucrose and 20 mM 4-(2-hydroxyethyl)-1-piperazineethanesulfonic acid (HEPES, pH 7.4), followed by homogenization on ice for 10 min using a KIMBLE Dounce tissue grinder (2 mL, DWK Life Sciences).

The resulting homogenate was loaded onto a Percoll gradient consisting of 3.7 mL of 27% Percoll layered over a 0.5 mL cushion of 2.5 M sucrose in 20 mM HEPES (pH 7.4). Samples were centrifuged at 17,000 rpm for 1 h at 4 °C in open-top polycarbonate ultracentrifuge tubes using an SW Ti55 rotor in an Optima L-90K ultracentrifuge (Beckman Coulter, USA). Five fractions, corresponding to the cytosolic (top layer), endosomal (interface band), intermediate, lysosomal (band above the sucrose cushion), and nuclear (bottom) fractions, were collected separately by pipetting. Each fraction was diluted to a final volume of 2 mL with 1× PBS and sonicated in a bath sonicator for 1 min before fluorescence measurement.

Fluorescence emission spectra were recorded using a Cary Eclipse fluorescence spectrophotometer (Agilent Technologies, USA) with excitation at 600 nm and emission scanned from 640 to 690 nm. Both excitation and emission slit widths were set to 10 nm, and the scan rate was set to slow. Background fluorescence was corrected by subtracting the signal obtained from a 27% Percoll blank.

#### Luciferase Assay

HeLa-Luc705 cells were seeded in 96-well plates at $0.3 \times 10^4$ cells per well and cultured for 24 h. Cells were then treated with AS1411–SSO constructs (400 nM) for 24 h. Where indicated, cells were irradiated at 400 nm for 5 min; otherwise, they were maintained in the dark. Cells were subsequently cultured for an additional 48 h. For comparison, unmodified SSO (100 nM) was delivered using Lipofectamine RNAiMAX according to the manufacturer's instructions. After transfection, cells were cultured for 24 h and then incubated for an additional 48 h before luciferase measurement.

Luciferase activity was measured using the One-Lite Luciferase Assay System according to the manufacturer's instructions. An equal volume of assay reagent was added directly to the culture medium, followed by incubation at room temperature for 5 min. Luminescence was measured using a Synergy H1 microplate reader (BioTek, USA) in luminescence mode. 1× PBS was used as the background control. Background-subtracted luminescence values were normalized to the mean value of the untreated group to obtain relative luciferase activity. Statistical significance was determined by one-way ANOVA using GraphPad Prism 10.6.0 (GraphPad Software). Significance levels were indicated as follows: $p < 0.05$ (*), $p < 0.01$ (**), $p < 0.001$ (***), and $p < 0.0001$ (****).

#### Cell Viability Assay

HeLa-Luc705 cells were seeded in 96-well plates at $0.5 \times 10^4$ cells per well and cultured for 24 h. Cells were then treated with AS1411–SSO constructs (400 nM) for 24 h, followed by either irradiation at 400 nm for 5 min or incubation in the dark, as indicated. Cells were subsequently cultured for an additional 24 h. For the untreated and irradiation-only groups, 1× PBS was added instead of AS1411–SSO constructs, with the irradiation-only group receiving 400 nm irradiation for 5 min.

Cell viability was assessed using the CCK-8 assay according to the manufacturer's instructions. Briefly, 10 μL of CCK-8 reagent was added to each well, followed by incubation for 2 h. Absorbance was measured at 450 nm using a Synergy H1 microplate reader (BioTek, USA). Cell viability was calculated according to the manufacturer's formula:

$$\text{Cell viability} = \frac{A_s - A_b}{A_c - A_b}$$

where $A_s$, $A_b$, and $A_c$ represent the absorbance values of the experimental, blank, and control groups, respectively. Statistical significance was determined by one-way ANOVA using GraphPad Prism 10.6.0 (GraphPad Software). Significance levels were indicated as follows: $p < 0.05$ (*), $p < 0.01$ (**), $p < 0.001$ (***), and $p < 0.0001$ (****).

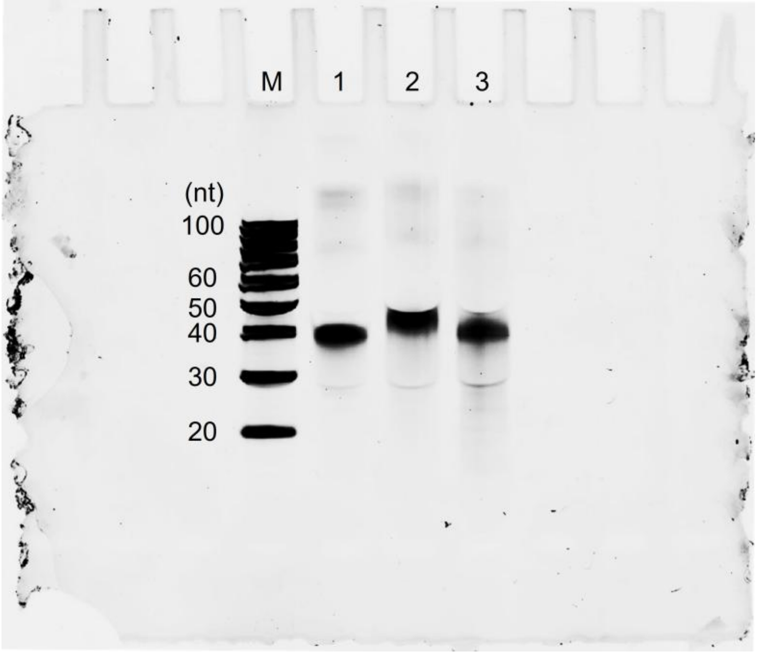


**Figure S1. Denaturing PAGE analysis of unmodified and C12-L3-modified SSO before and after photoirradiation.** M, ssDNA ladder; lane 1, unmodified SSO; lane 2, C12-L3-modified SSO; lane 3, photo-irradiated C12-L3-modified SSO.

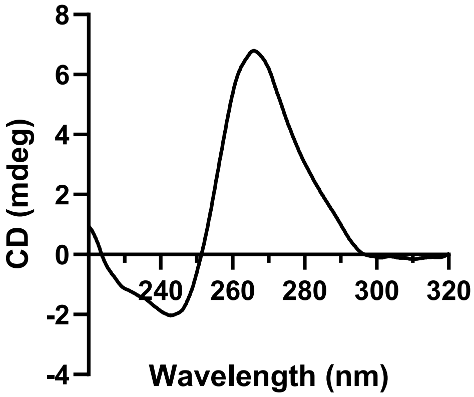


**Figure S2.** Circular dichroism spectrum of the AS1411 construct measured in 1× Tris-HCl buffer (pH 7.4) containing 100 mM KCl at room temperature.

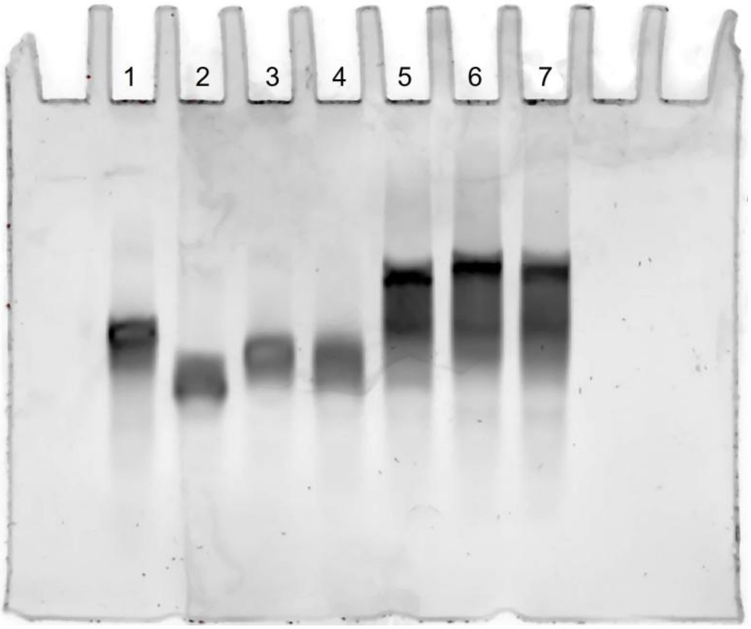


**Figure S3. Native PAGE analysis of AS1411–SSO hybridization.** Lane 1, AS1411 sticky-end construct; lane 2, unmodified SSO; lane 3, C12-L3-modified SSO; lane 4, photo-irradiated C12-L3-modified SSO; lane 5, hybrid of AS1411 and unmodified SSO; lane 6, hybrid of AS1411 and C12-L3-modified SSO; lane 7, photo-irradiated hybrid of AS1411 and C12-L3-modified SSO.

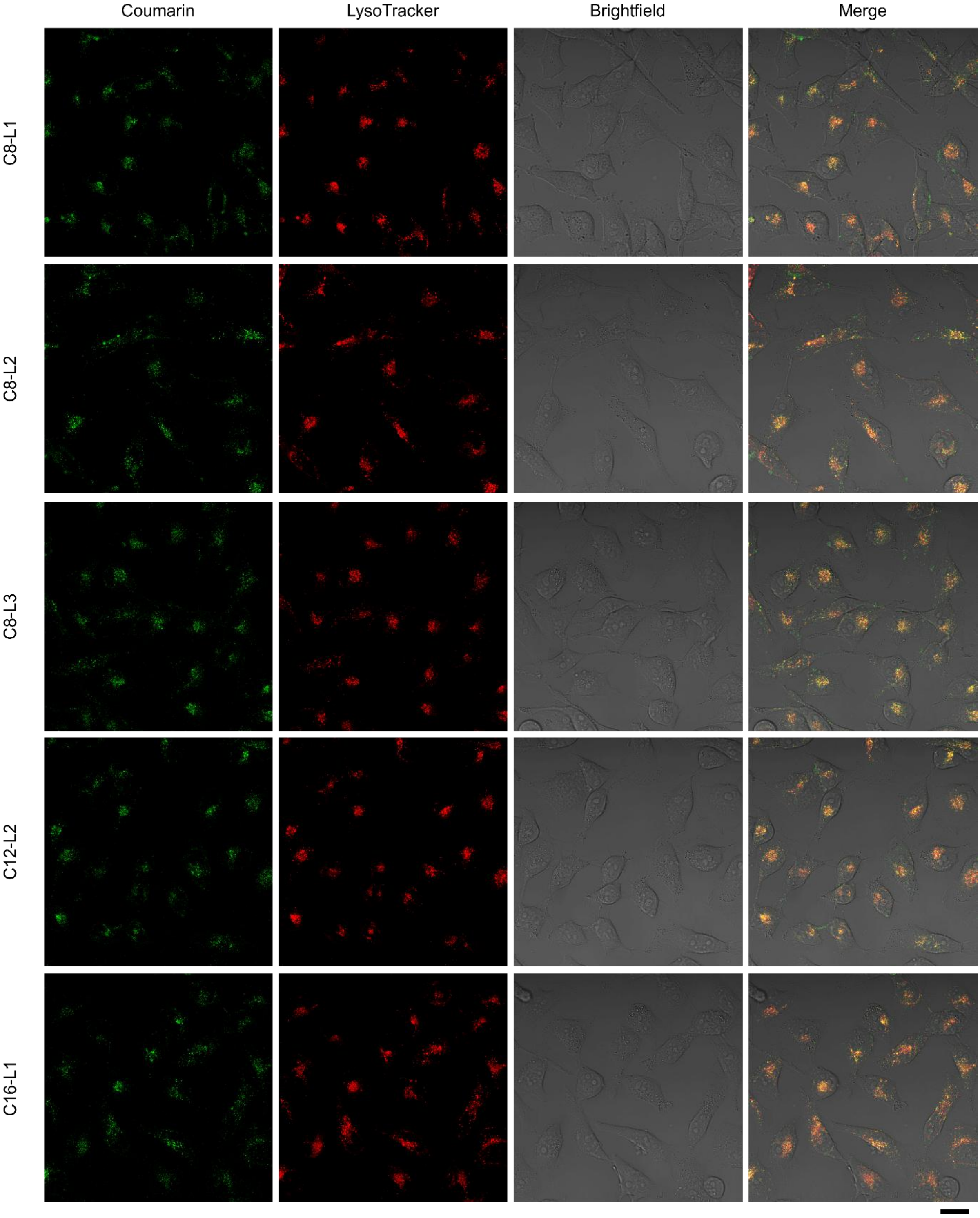


**Figure S4. Intracellular localization of additional lipid-modified AS1411-SSO constructs.** Representative confocal images of HeLa-Luc705 cells treated with AS1411-SSO constructs modified with C8-L1, C8-L2, C8-L3, C12-L2, or C16-L1. Coumarin fluorescence (green) indicates the distribution of modified SSO, while LysoTracker Red fluorescence (red) labels acidic intracellular compartments. Scale bar: 20 μm.

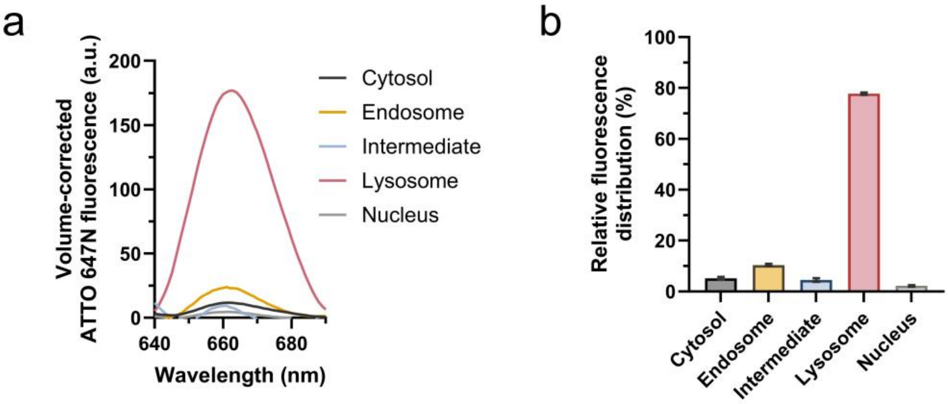


**Figure S5. Subcellular distribution of ATTO 647N-labeled AS1411–SSO without 2′-acylation.** (a) Volume-corrected fluorescence emission spectra of ATTO 647N-labeled AS1411–SSO in the cytosolic, endosomal, intermediate, lysosomal, and nuclear fractions. (b) Relative distribution of ATTO 647N-associated fluorescence across the five subcellular fractions. Data are expressed as mean ± S.D. (n = 3).

### NMR Spectra

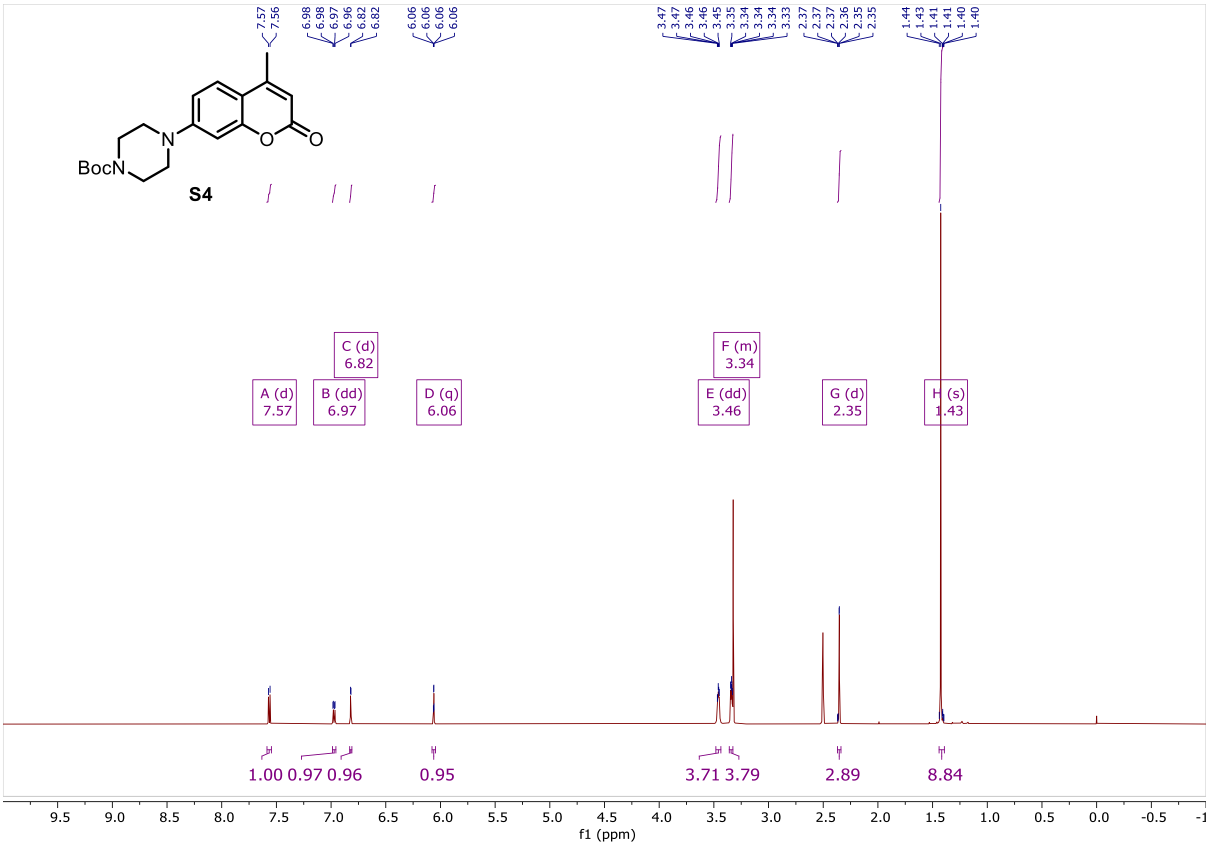

7.57 7.56
6.98 6.98 6.97 6.96 6.82 6.82
6.06 6.06 6.06 6.06
3.47 3.47 3.46 3.46 3.45 3.35 3.34 3.34 3.34 3.33
2.37 2.37 2.37 2.36 2.35 2.35
1.44 1.43 1.41 1.41 1.40 1.40
BocN
N
O
O
S4
A (d) 7.57
B (dd) 6.97
C (d) 6.82
D (q) 6.06
E (dd) 3.46
F (m) 3.34
G (d) 2.35
H (s) 1.43
1.00 0.97 0.96 0.95 3.71 3.79 2.89 8.84
9.5 9.0 8.5 8.0 7.5 7.0 6.5 6.0 5.5 5.0 4.5 4.0 3.5 3.0 2.5 2.0 1.5 1.0 0.5 0.0 -0.5
f1 (ppm)


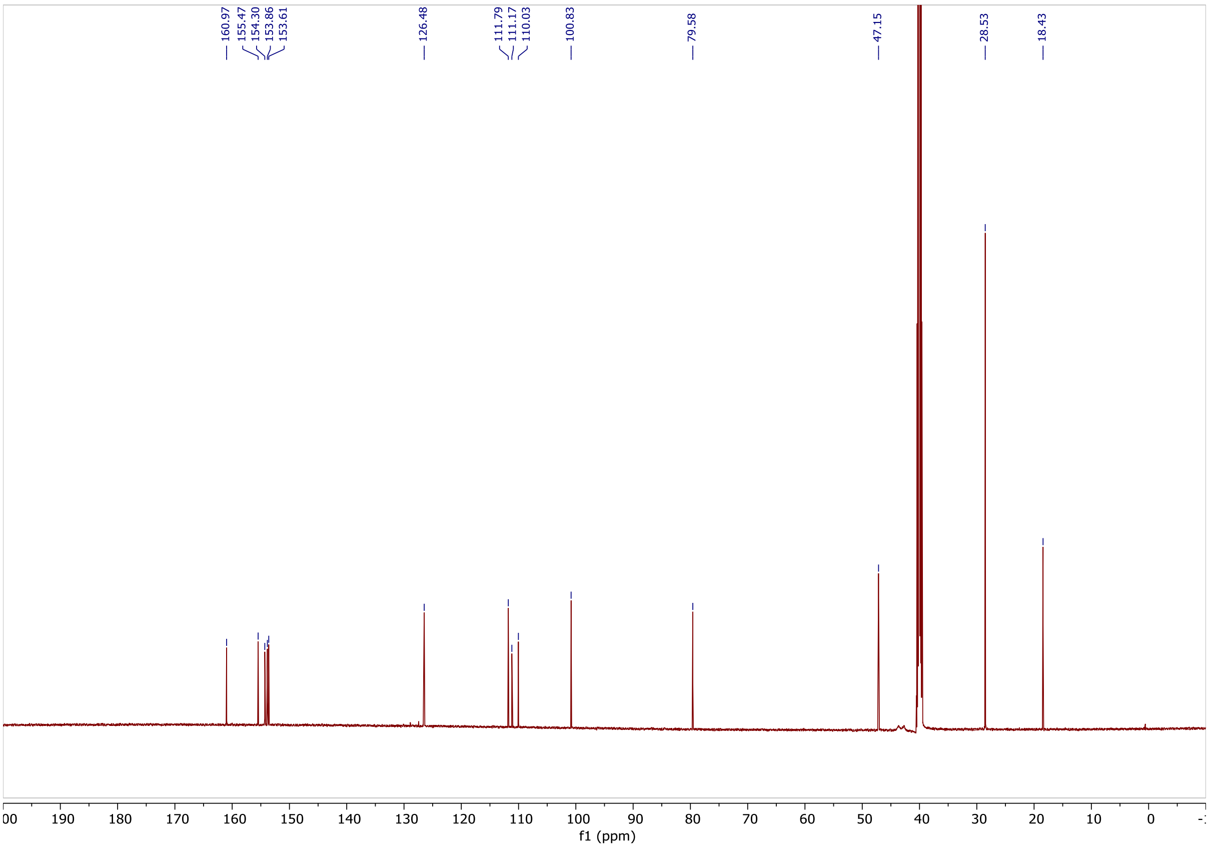

160.97 155.47 154.30 153.86 153.61
126.48
111.79 111.17 110.03
100.83
79.58
47.15
28.53
18.43
190 180 170 160 150 140 130 120 110 100 90 80 70 60 50 40 30 20 10 0
f1 (ppm)

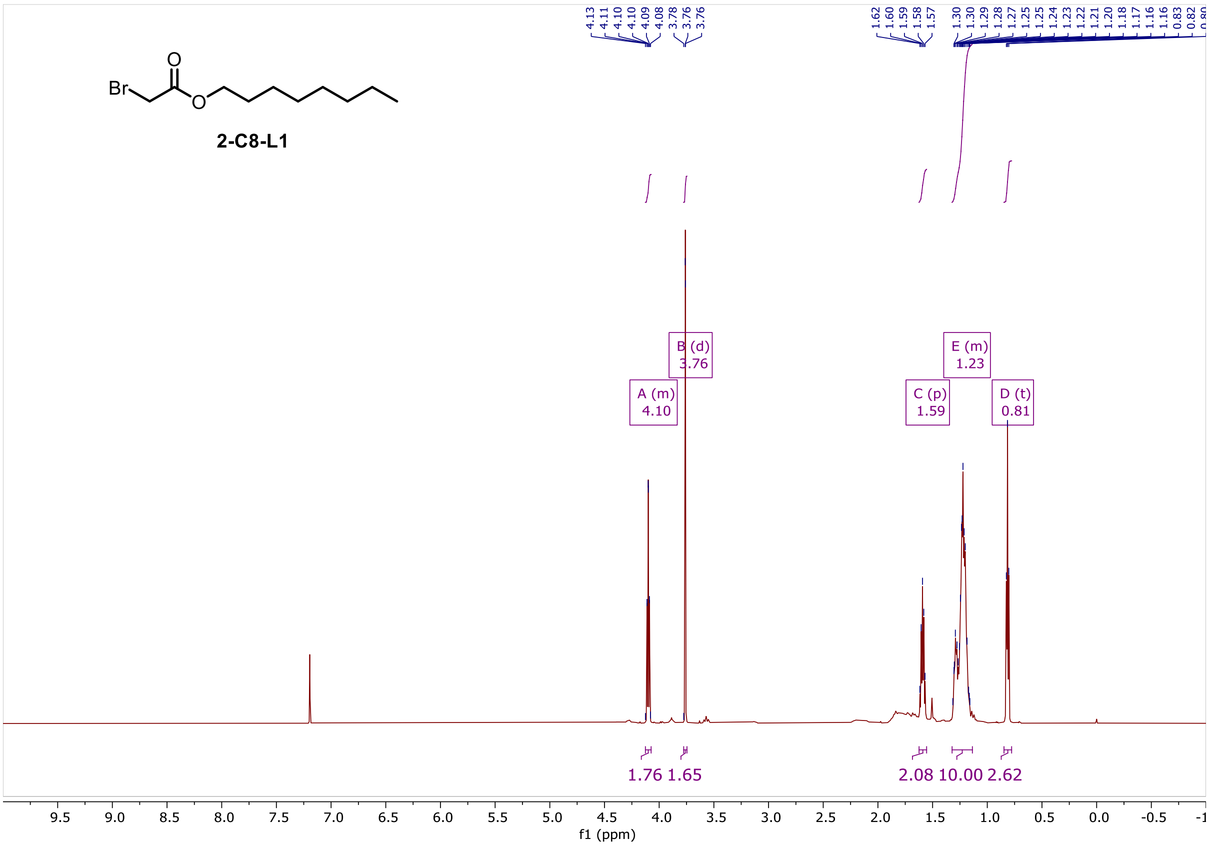

4.13 4.11 4.10 4.10 4.09 4.08 3.78 3.76 3.76
1.62 1.60 1.59 1.58 1.57
1.30 1.30 1.29 1.28 1.27 1.25 1.25 1.24 1.23 1.22 1.21 1.20 1.18 1.17 1.16 1.16 0.83 0.82 0.80
Br
O
O
2-C8-L1
A (m) 4.10
B (d) 3.76
C (p) 1.59
E (m) 1.23
D (t) 0.81
1.76 1.65 2.08 10.00 2.62
9.5 9.0 8.5 8.0 7.5 7.0 6.5 6.0 5.5 5.0 4.5 4.0 3.5 3.0 2.5 2.0 1.5 1.0 0.5 0.0 -0.5
f1 (ppm)


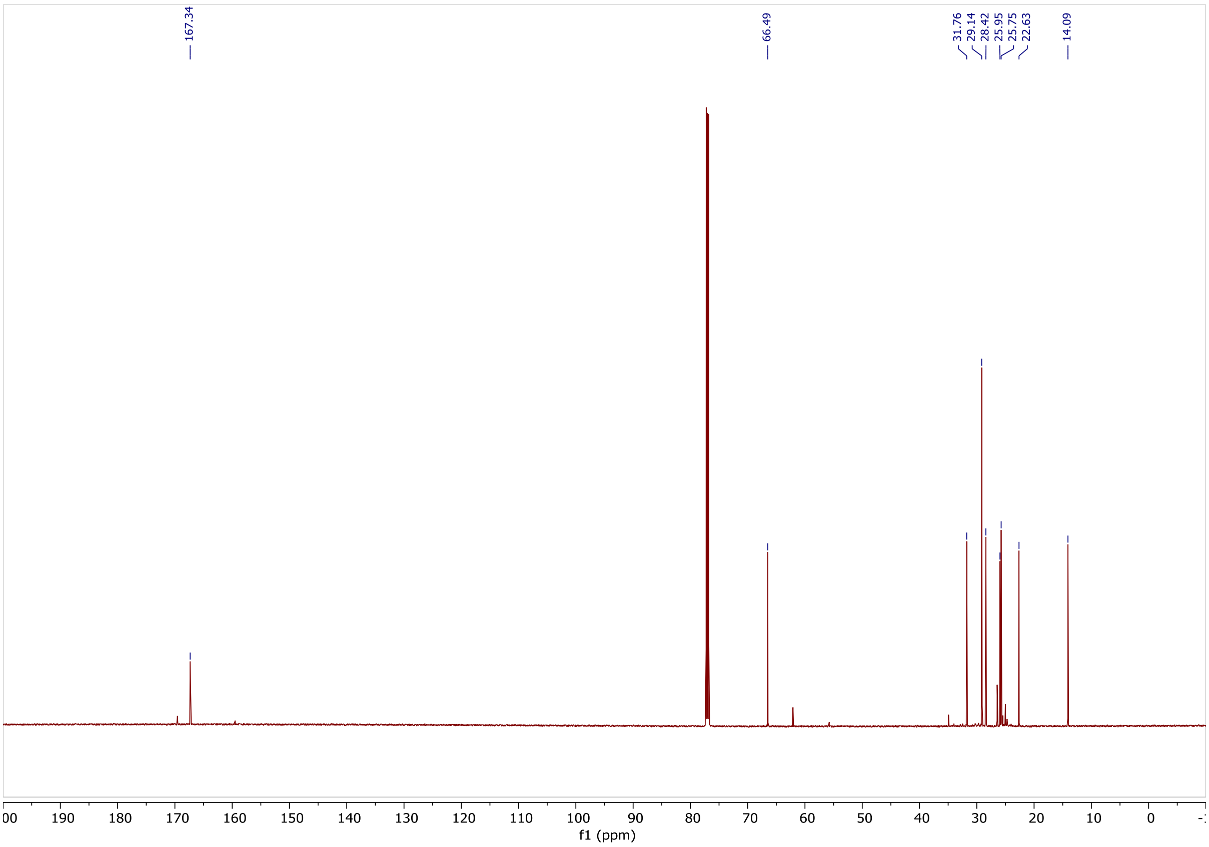

167.34
66.49
31.76 29.14 28.42 25.95 25.75 22.63
14.09
190 180 170 160 150 140 130 120 110 100 90 80 70 60 50 40 30 20 10 0
f1 (ppm)

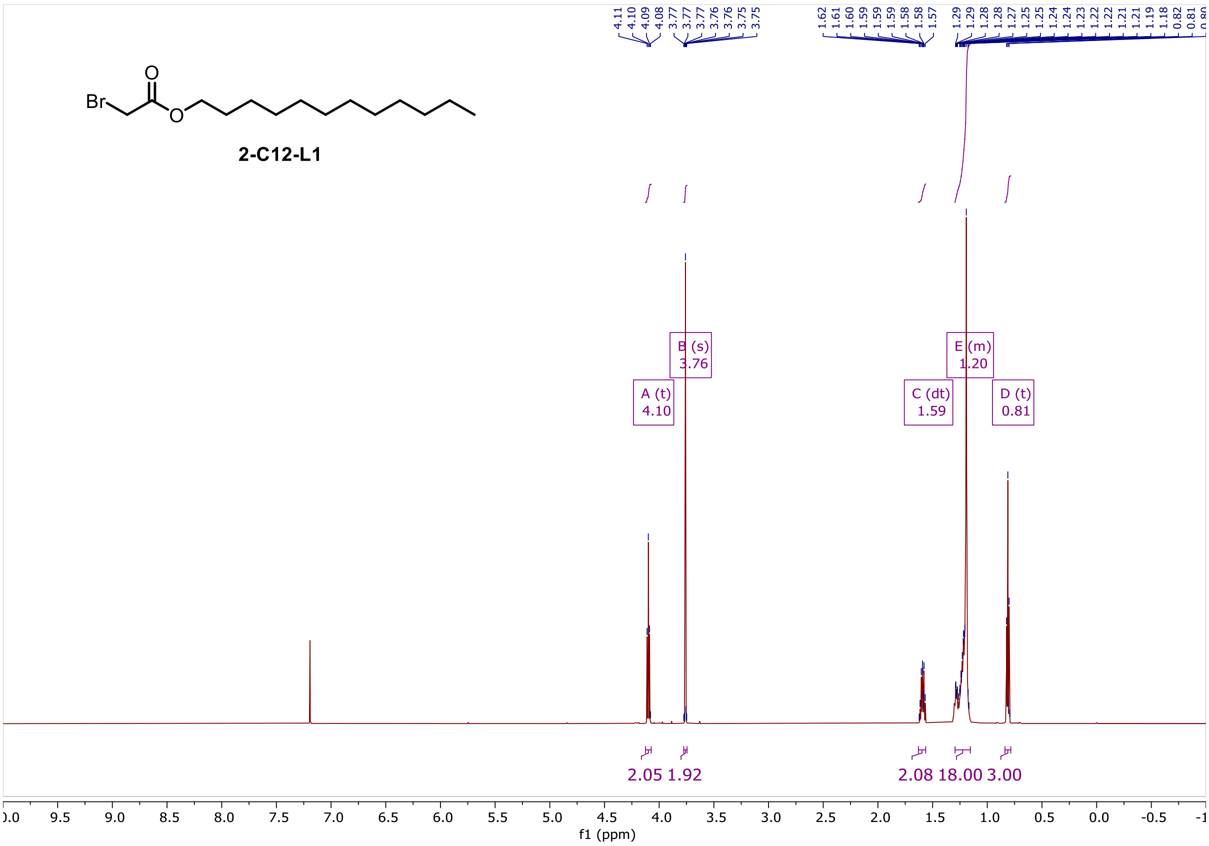

4.11 4.10 4.09 4.08 3.77 3.77 3.77 3.76 3.76 3.75 3.75
1.62 1.61 1.60 1.59 1.59 1.59 1.58 1.58 1.57
1.29 1.29 1.28 1.28 1.27 1.25 1.25 1.24 1.24 1.23 1.22 1.22 1.21 1.21 1.19 1.18 0.82 0.81 0.80
Br O O
2-C12-L1
A (t) 4.10
B (s) 3.76
C (dt) 1.59
E (m) 1.20
D (t) 0.81
2.05 1.92 2.08 18.00 3.00
9.5 9.0 8.5 8.0 7.5 7.0 6.5 6.0 5.5 5.0 4.5 4.0 3.5 3.0 2.5 2.0 1.5 1.0 0.5 0.0 -0.5
f1 (ppm)


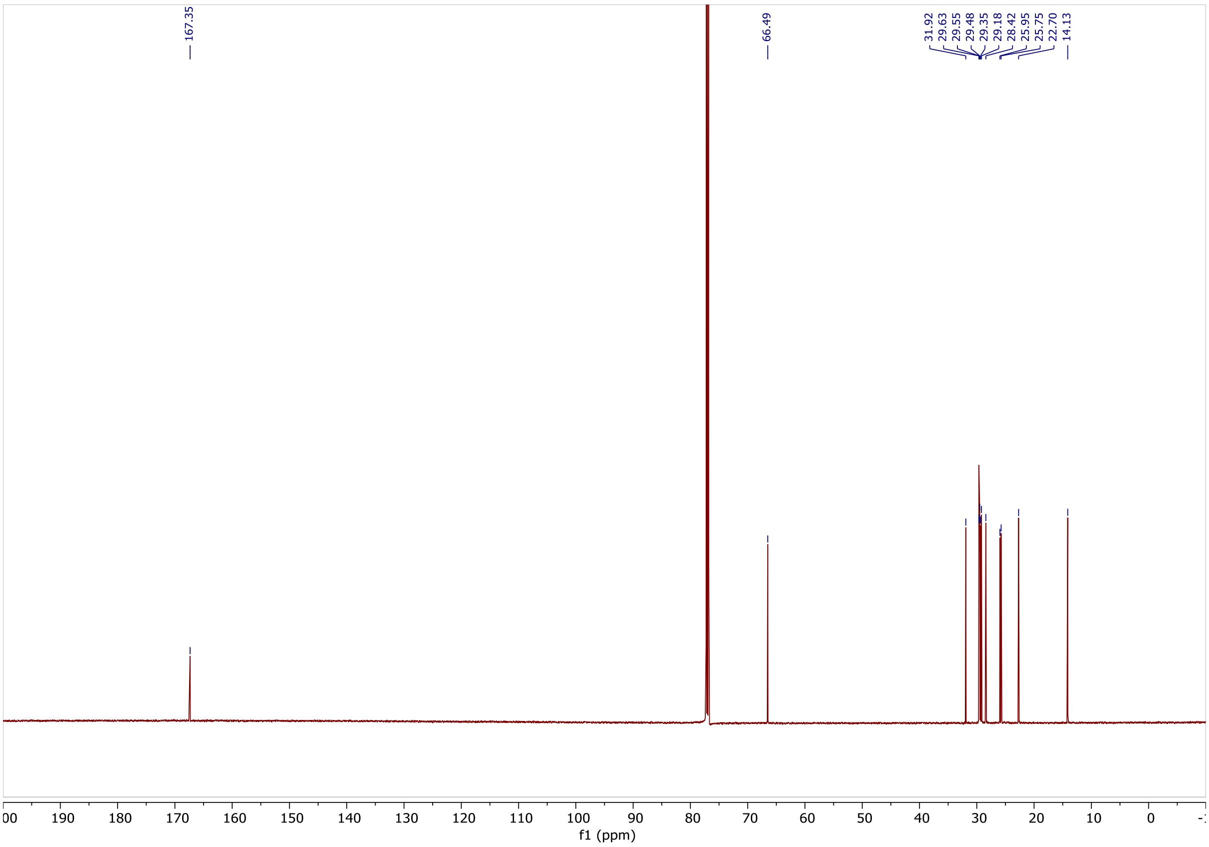

167.35
66.49
31.92 29.63 29.55 29.48 29.35 29.18 28.42 25.95 25.75 22.70 14.13
190 180 170 160 150 140 130 120 110 100 90 80 70 60 50 40 30 20 10 0
f1 (ppm)

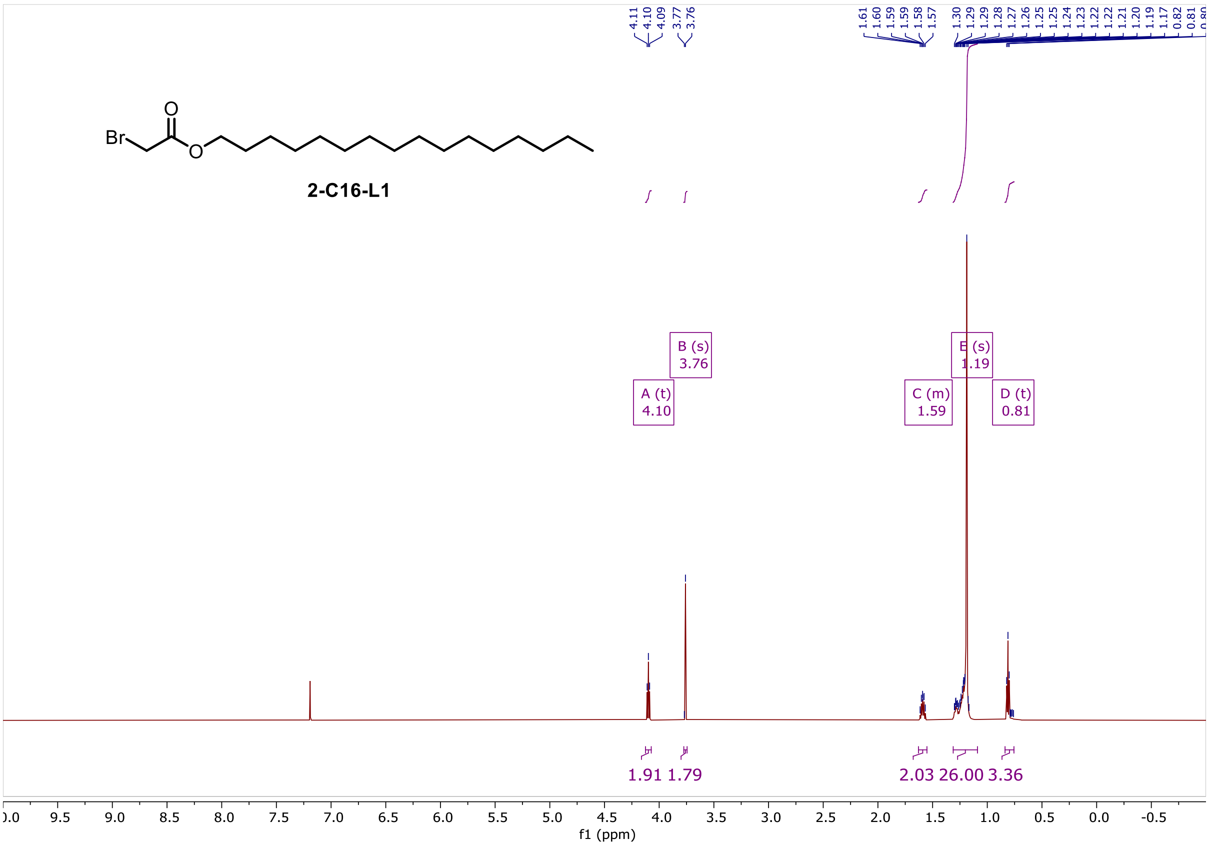

4.11 4.10 4.09 3.77 3.76
1.61 1.60 1.59 1.59 1.58 1.57
1.30 1.29 1.29 1.28 1.27 1.26 1.25 1.25 1.24 1.23 1.22 1.22 1.21 1.20 1.19 1.17 0.82 0.81 0.80
Br O O
2-C16-L1
A (t) 4.10
B (s) 3.76
C (m) 1.59
E (s) 1.19
D (t) 0.81
1.91 1.79 2.03 26.00 3.36
9.5 9.0 8.5 8.0 7.5 7.0 6.5 6.0 5.5 5.0 4.5 4.0 3.5 3.0 2.5 2.0 1.5 1.0 0.5 0.0 -0.5
f1 (ppm)


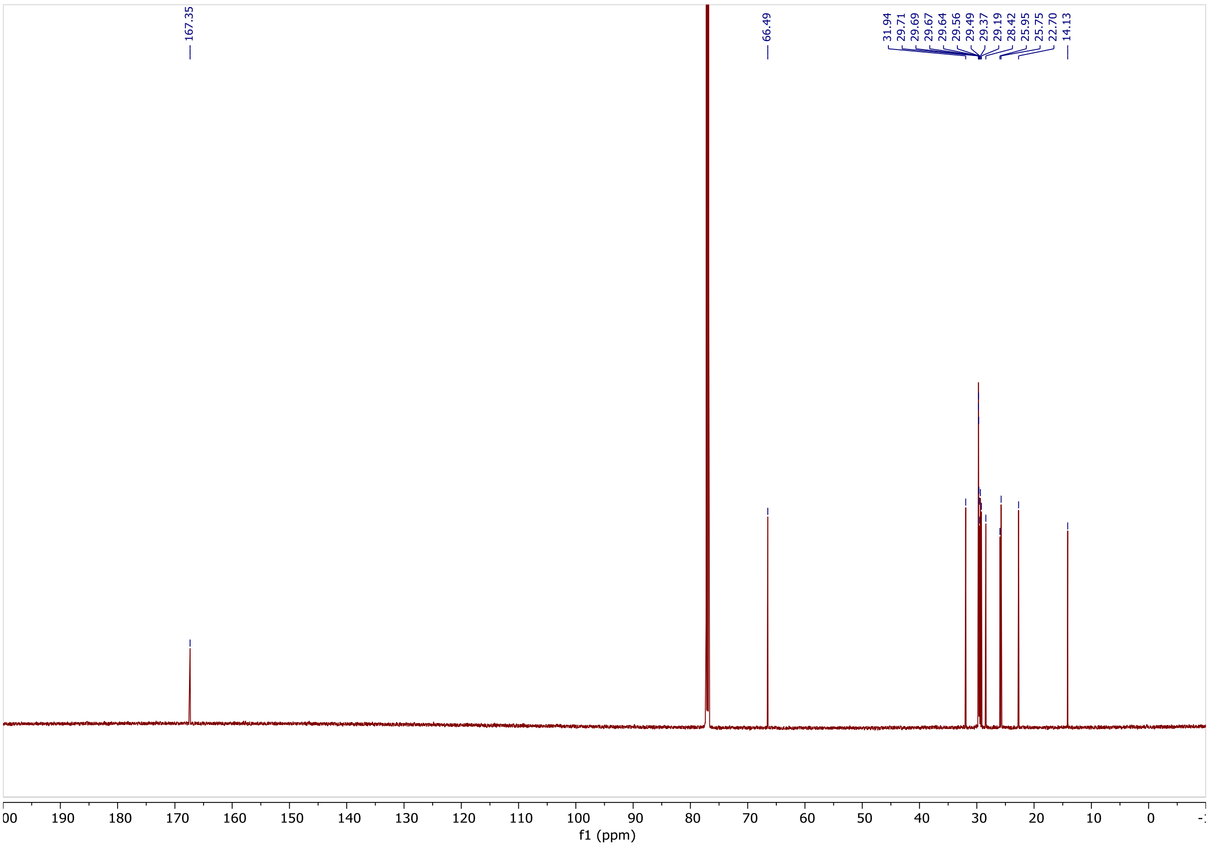

167.35
66.49
31.94 29.71 29.69 29.67 29.64 29.56 29.49 29.37 29.19 28.42 25.95 25.75 22.70 14.13
190 180 170 160 150 140 130 120 110 100 90 80 70 60 50 40 30 20 10 0
f1 (ppm)

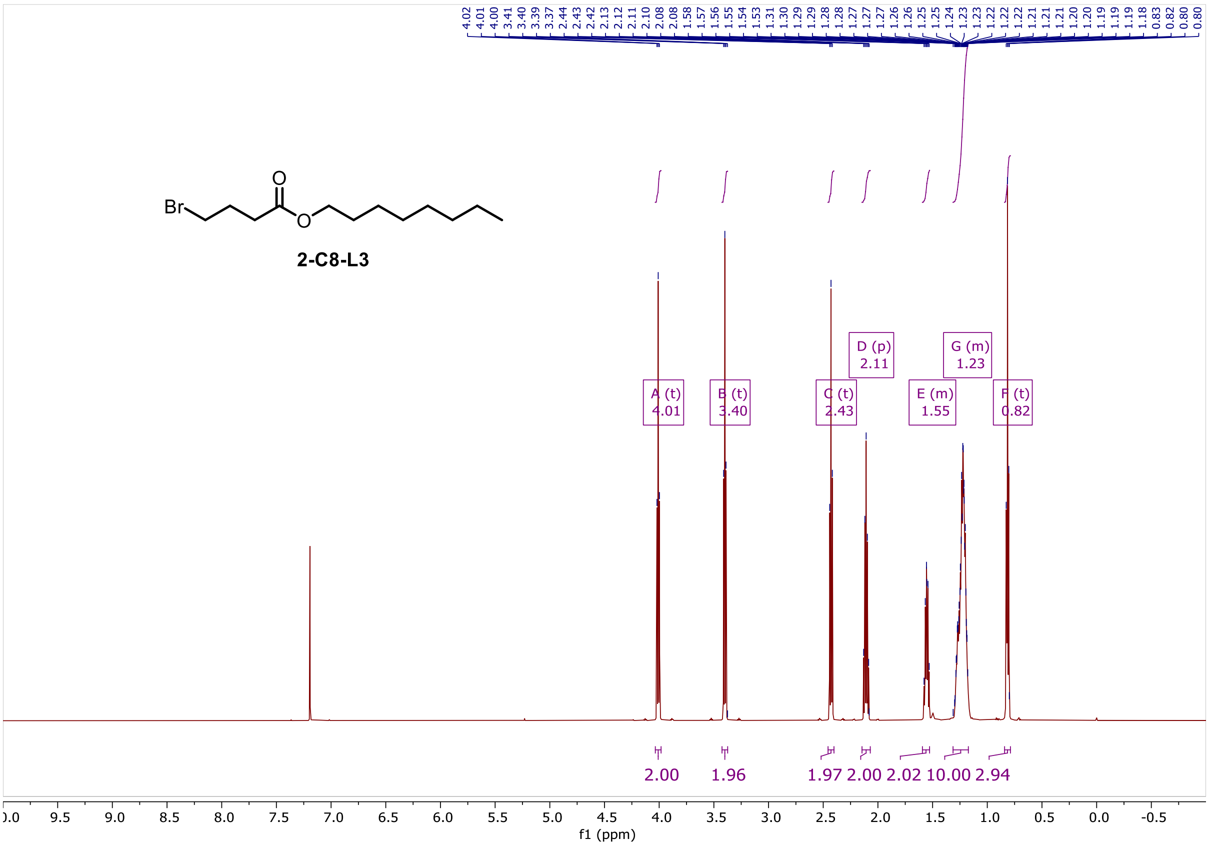

4.02 4.01 4.00 3.41 3.40 3.39 3.37 2.44 2.43 2.42 2.13 2.12 2.11 2.10 2.08 2.08 1.58 1.57 1.56 1.55 1.54 1.53 1.31 1.30 1.29 1.29 1.28 1.28 1.27 1.27 1.27 1.26 1.26 1.25 1.25 1.24 1.23 1.23 1.22 1.22 1.22 1.21 1.21 1.21 1.20 1.20 1.19 1.19 1.19 1.18 0.83 0.82 0.80 0.80
Br
O
O
2-C8-L3
A (t) 4.01
B (t) 3.40
C (t) 2.43
D (p) 2.11
E (m) 1.55
G (m) 1.23
F (t) 0.82
2.00 1.96 1.97 2.00 2.02 10.00 2.94
9.5 9.0 8.5 8.0 7.5 7.0 6.5 6.0 5.5 5.0 4.5 4.0 3.5 3.0 2.5 2.0 1.5 1.0 0.5 0.0 -0.5
f1 (ppm)


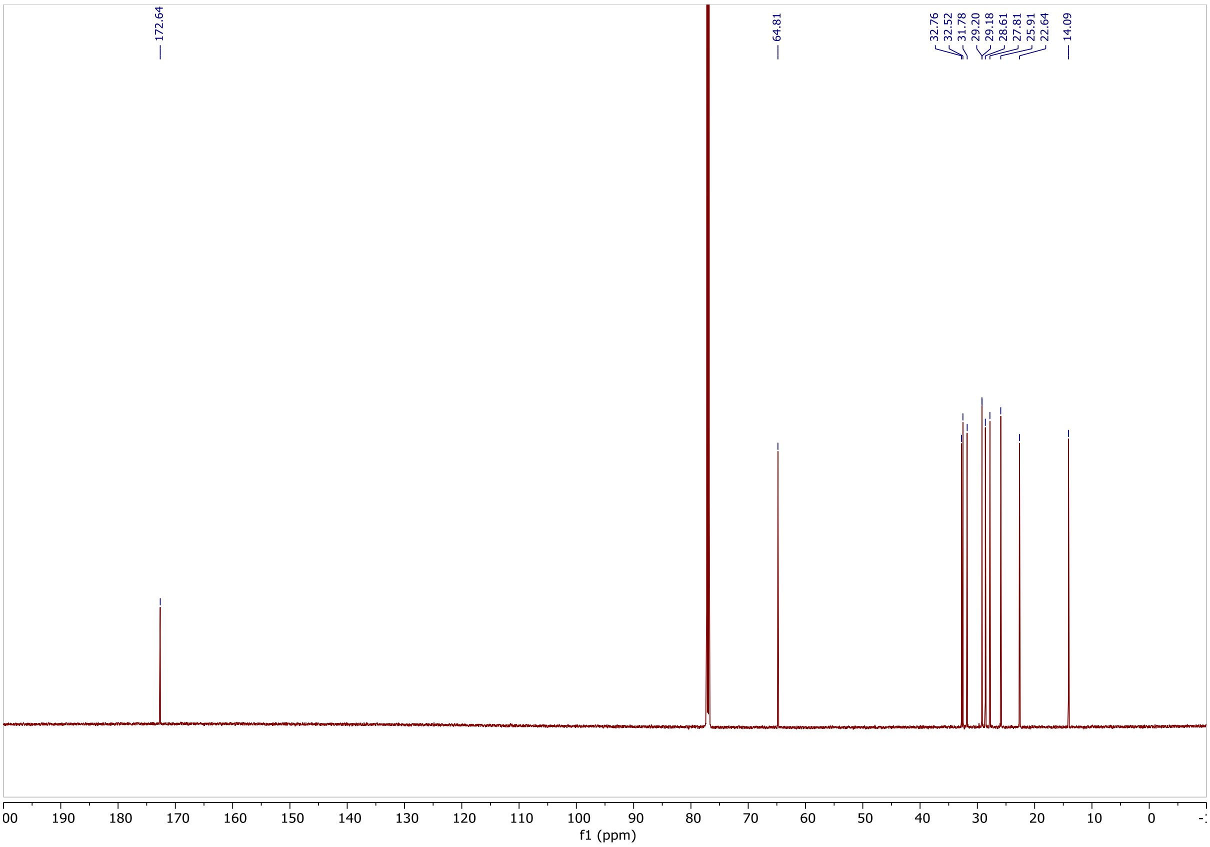

172.64
64.81
32.76 32.52 31.78 29.20 29.18 28.61 27.81 25.91 22.64
14.09
190 180 170 160 150 140 130 120 110 100 90 80 70 60 50 40 30 20 10 0
f1 (ppm)

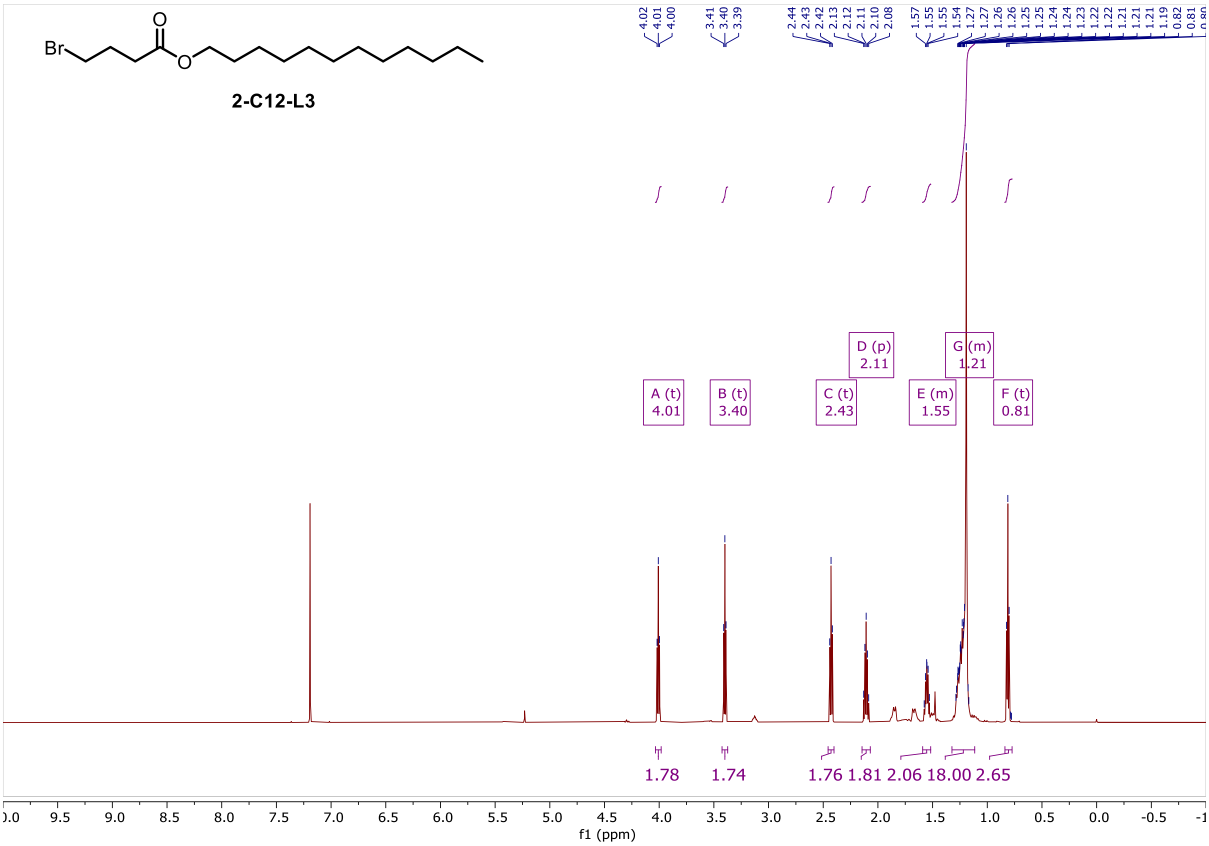


Br
O
O
2-C12-L3
4.02 4.01 4.00 3.41 3.40 3.39 2.44 2.43 2.42 2.13 2.12 2.11 2.10 2.08 1.57 1.55 1.55 1.54 1.27 1.27 1.26 1.26 1.25 1.25 1.24 1.24 1.23 1.22 1.22 1.21 1.21 1.21 1.19 0.82 0.81 0.80
A (t) 4.01
B (t) 3.40
C (t) 2.43
D (p) 2.11
E (m) 1.55
G (m) 1.21
F (t) 0.81
1.78 1.74 1.76 1.81 2.06 18.00 2.65
9.5 9.0 8.5 8.0 7.5 7.0 6.5 6.0 5.5 5.0 4.5 4.0 3.5 3.0 2.5 2.0 1.5 1.0 0.5 0.0 -0.5
f1 (ppm)


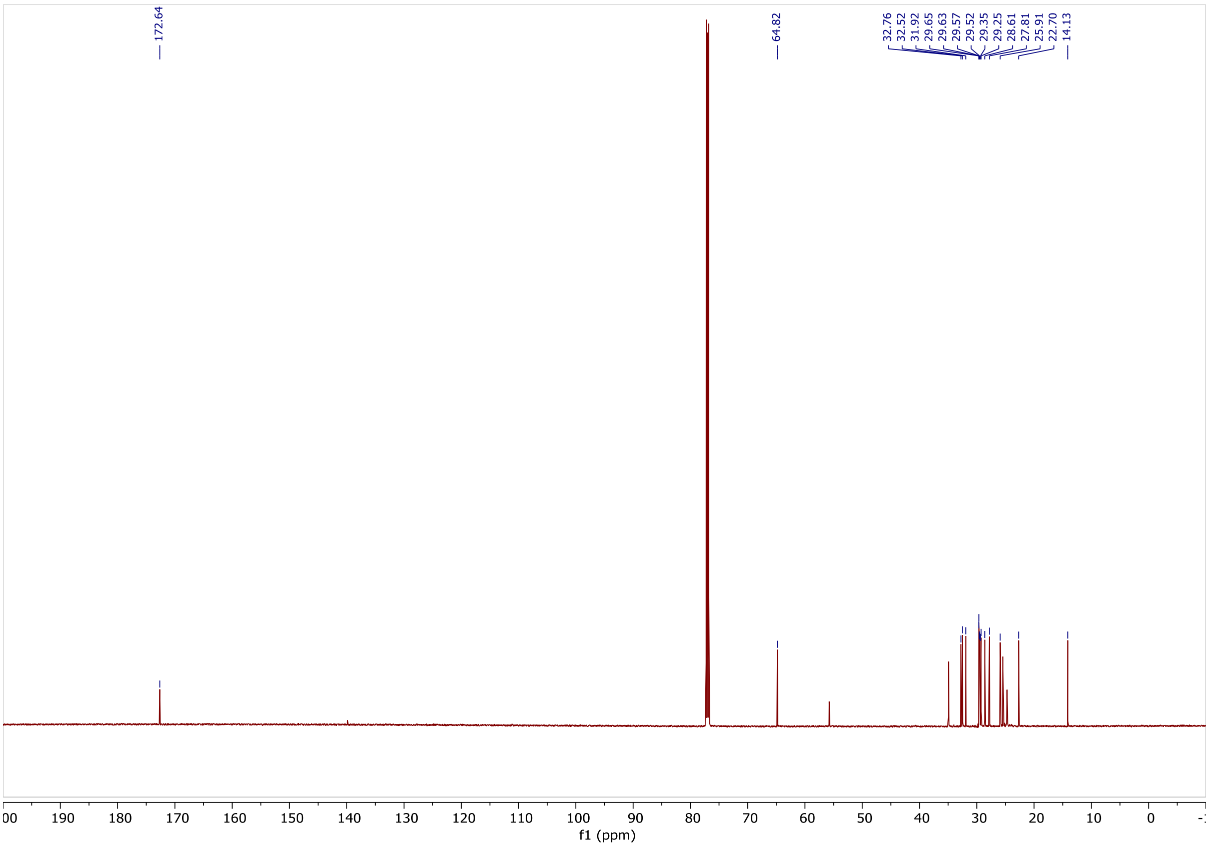


172.64 64.82 32.76 32.52 31.92 29.65 29.63 29.57 29.52 29.35 29.25 28.61 27.81 25.91 22.70 14.13
190 180 170 160 150 140 130 120 110 100 90 80 70 60 50 40 30 20 10 0
f1 (ppm)

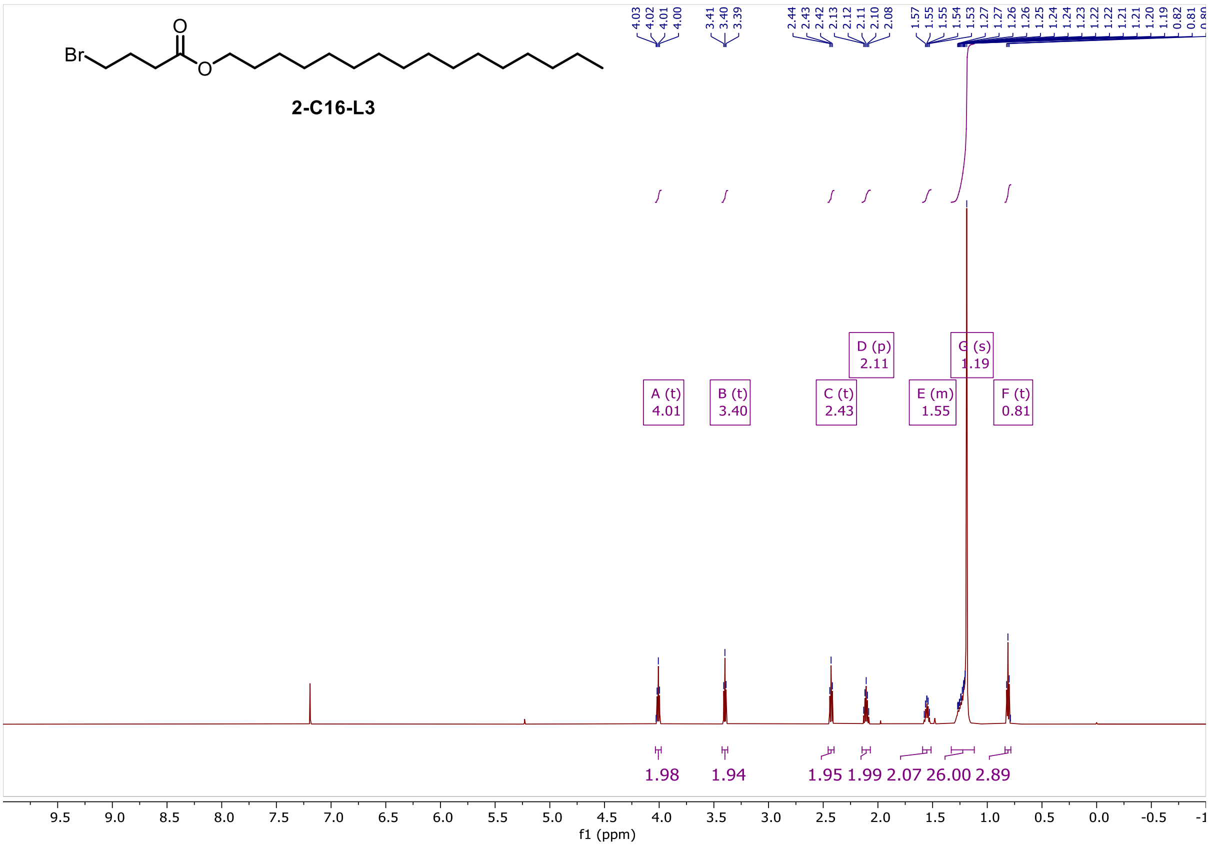

Br
O
O
2-C16-L3
4.03 4.02 4.01 4.00
3.41 3.40 3.39
2.44 2.43 2.42 2.13 2.12 2.11 2.10 2.08
1.57 1.55 1.55 1.54 1.53 1.27 1.27 1.26 1.26 1.25 1.24 1.24 1.23 1.22 1.22 1.21 1.21 1.20 1.19 0.82 0.81 0.80
A (t) 4.01
B (t) 3.40
C (t) 2.43
D (p) 2.11
E (m) 1.55
G (s) 1.19
F (t) 0.81
1.98 1.94 1.95 1.99 2.07 26.00 2.89
9.5 9.0 8.5 8.0 7.5 7.0 6.5 6.0 5.5 5.0 4.5 4.0 3.5 3.0 2.5 2.0 1.5 1.0 0.5 0.0 -0.5
f1 (ppm)


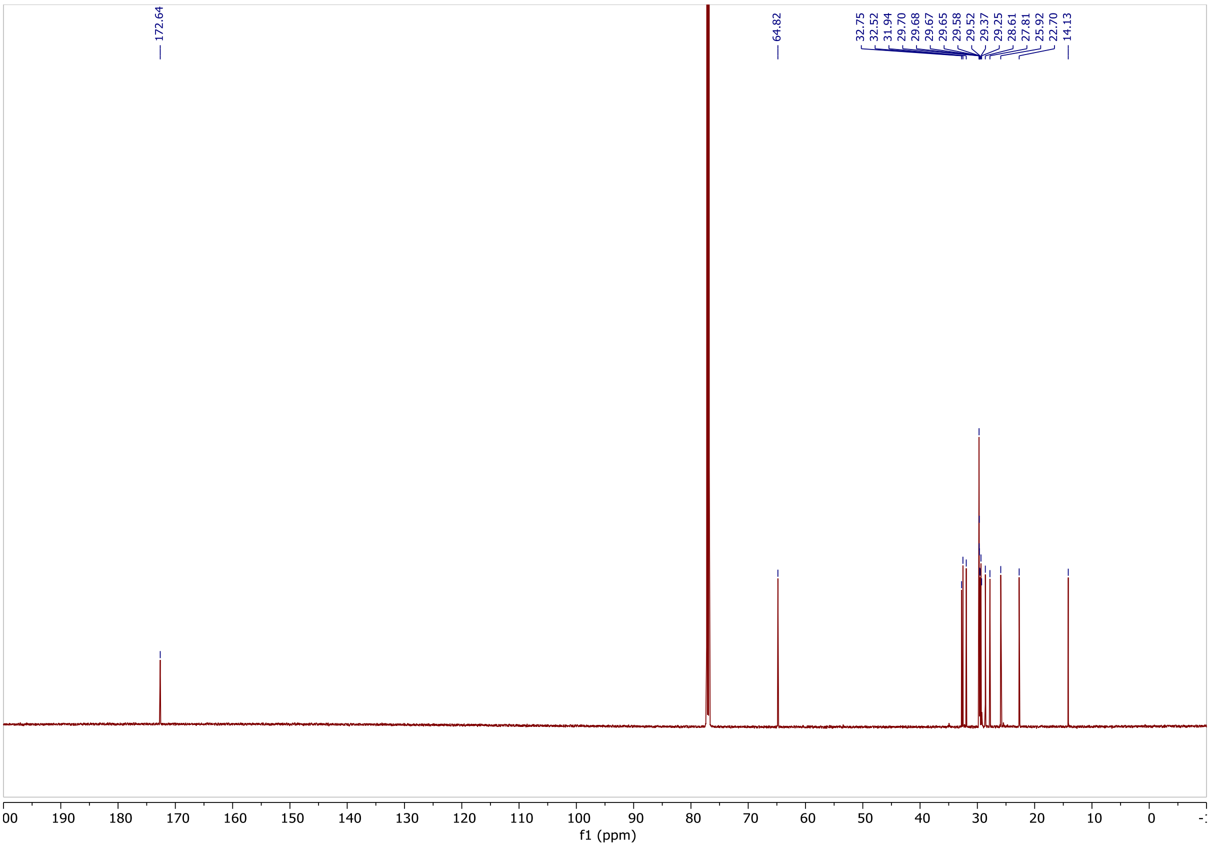

172.64
64.82
32.75 32.52 31.94 29.70 29.68 29.67 29.65 29.58 29.52 29.37 29.25 28.61 27.81 25.92 22.70 14.13
190 180 170 160 150 140 130 120 110 100 90 80 70 60 50 40 30 20 10 0
f1 (ppm)

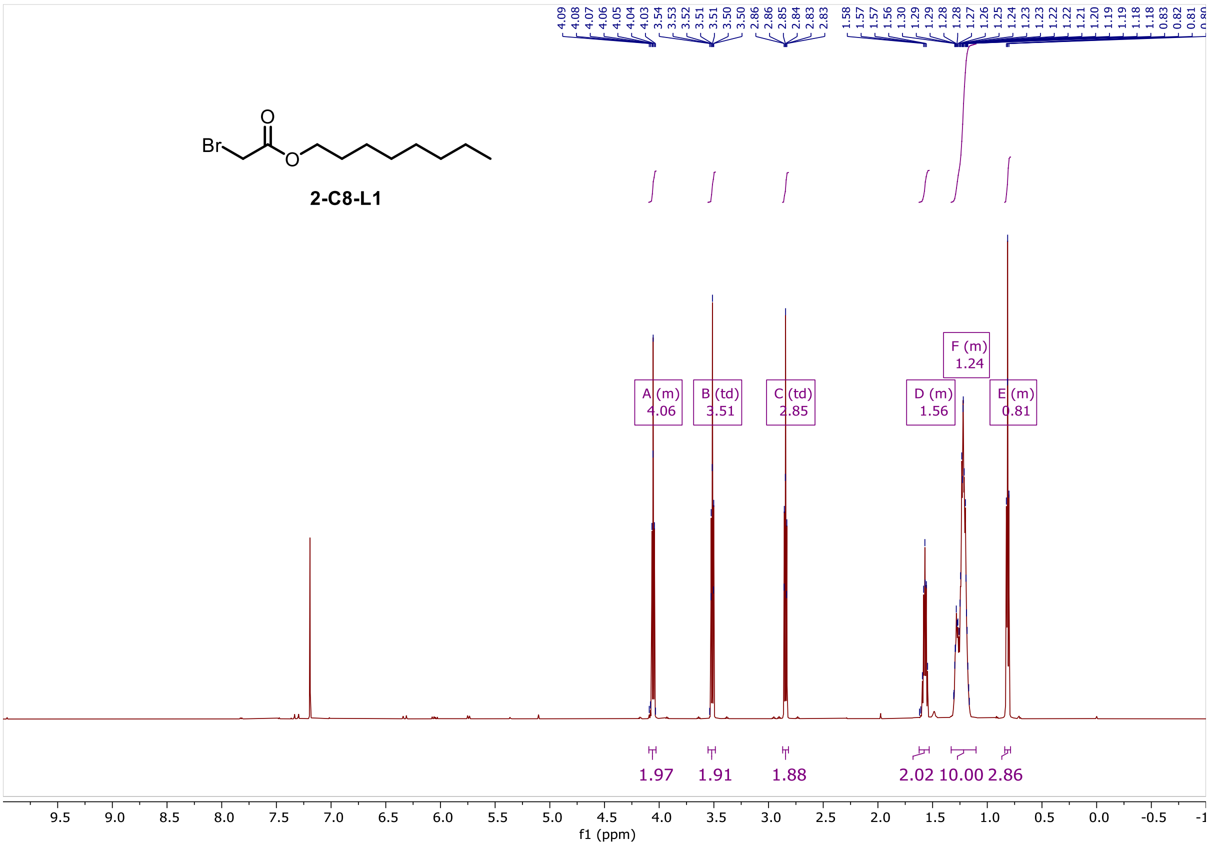

4.09 4.08 4.07 4.06 4.05 4.04 4.03 3.54 3.53 3.52 3.51 3.51 3.50 3.50 2.86 2.86 2.85 2.84 2.83 2.83 1.58 1.57 1.57 1.56 1.30 1.29 1.29 1.28 1.28 1.27 1.26 1.25 1.24 1.23 1.23 1.22 1.22 1.21 1.20 1.19 1.19 1.18 1.18 0.83 0.82 0.81 0.80
Br
O
O
2-C8-L1
A (m) 4.06
B (td) 3.51
C (td) 2.85
D (m) 1.56
F (m) 1.24
E (m) 0.81
1.97 1.91 1.88 2.02 10.00 2.86
9.5 9.0 8.5 8.0 7.5 7.0 6.5 6.0 5.5 5.0 4.5 4.0 3.5 3.0 2.5 2.0 1.5 1.0 0.5 0.0 -0.5
f1 (ppm)


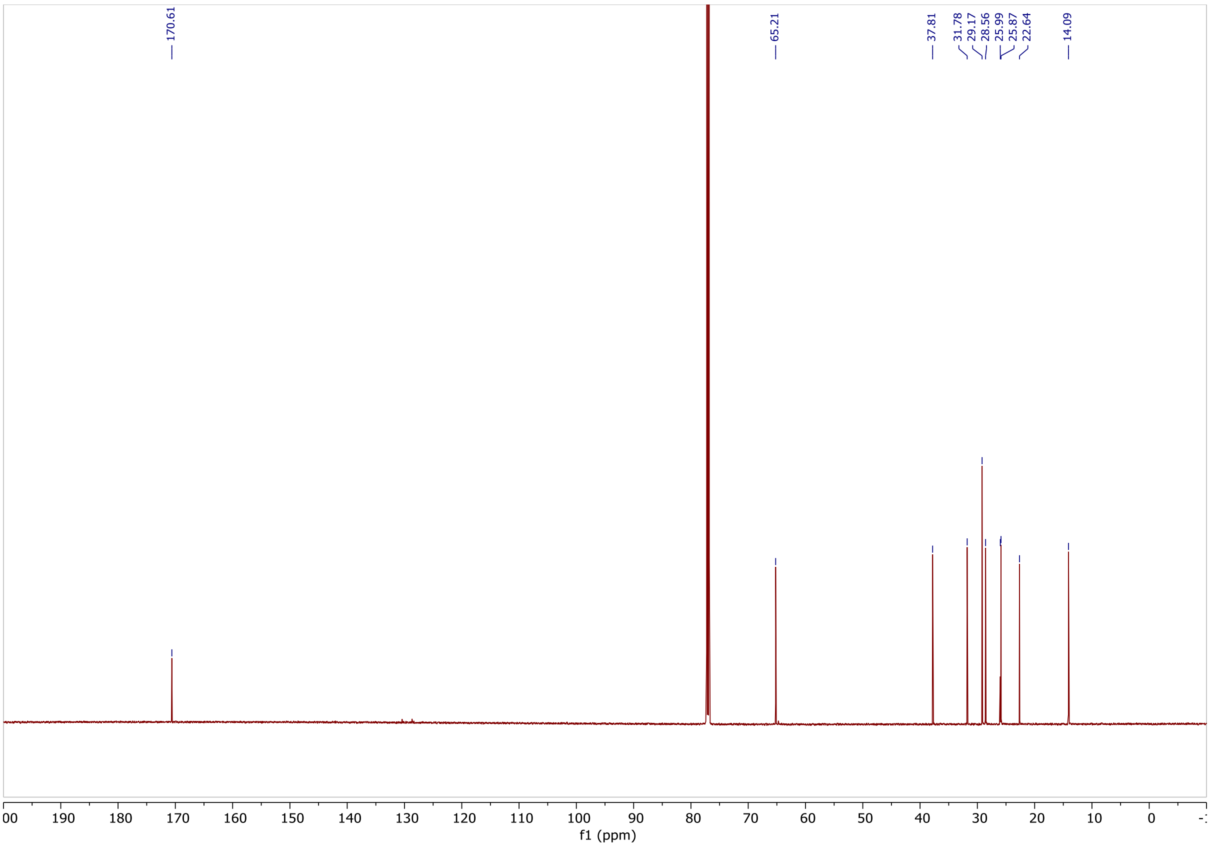

170.61 65.21 37.81 31.78 29.17 28.56 25.99 25.87 22.64 14.09
190 180 170 160 150 140 130 120 110 100 90 80 70 60 50 40 30 20 10 0
f1 (ppm)

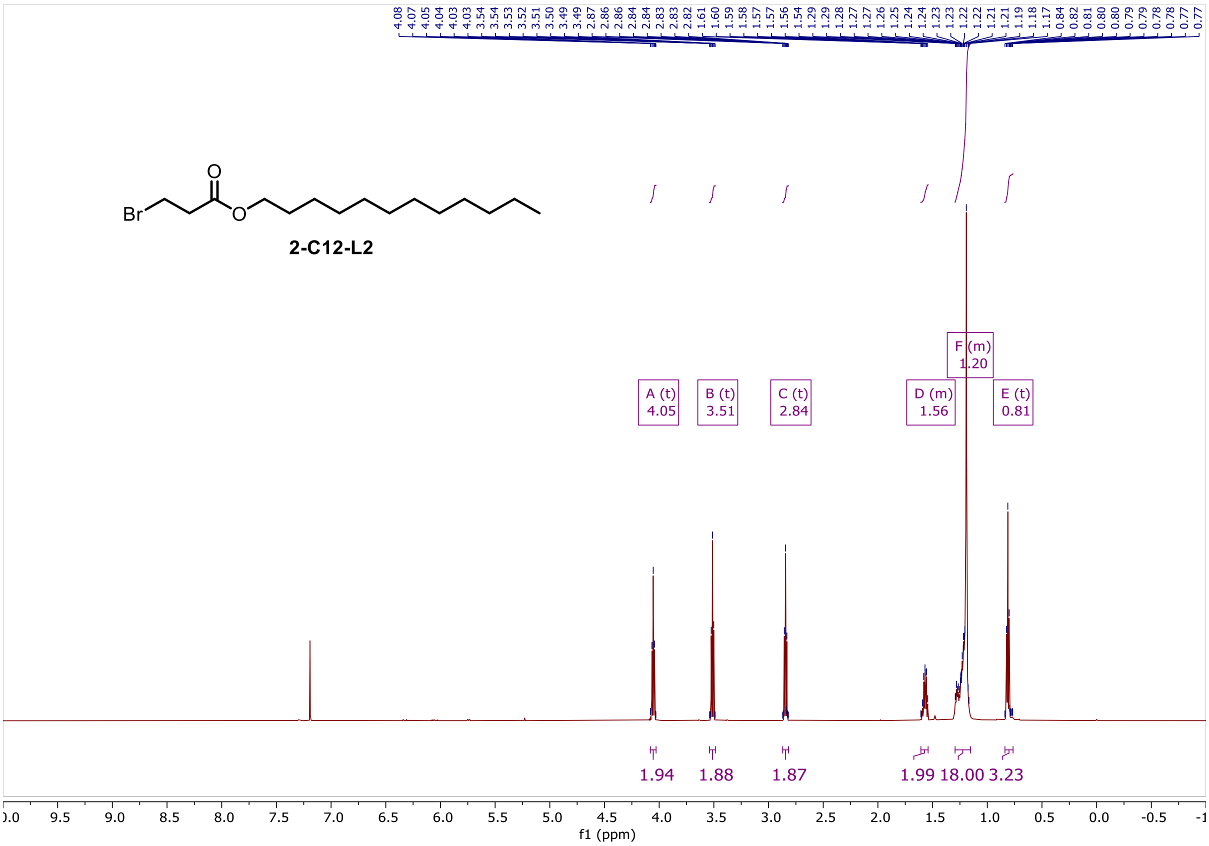


4.08 4.07 4.05 4.04 4.03 4.03 3.54 3.54 3.53 3.52 3.51 3.50 3.49 3.49 2.87 2.86 2.86 2.84 2.84 2.83 2.83 2.82 1.61 1.60 1.59 1.58 1.57 1.57 1.56 1.54 1.29 1.29 1.28 1.27 1.27 1.26 1.25 1.24 1.24 1.23 1.23 1.22 1.22 1.21 1.21 1.19 1.18 1.17 0.84 0.82 0.81 0.80 0.80 0.79 0.79 0.78 0.78 0.77 0.77
Br O O
2-C12-L2
A (t) 4.05
B (t) 3.51
C (t) 2.84
D (m) 1.56
F (m) 1.20
E (t) 0.81
1.94 1.88 1.87 1.99 18.00 3.23
9.5 9.0 8.5 8.0 7.5 7.0 6.5 6.0 5.5 5.0 4.5 4.0 3.5 3.0 2.5 2.0 1.5 1.0 0.5 0.0 -0.5
f1 (ppm)


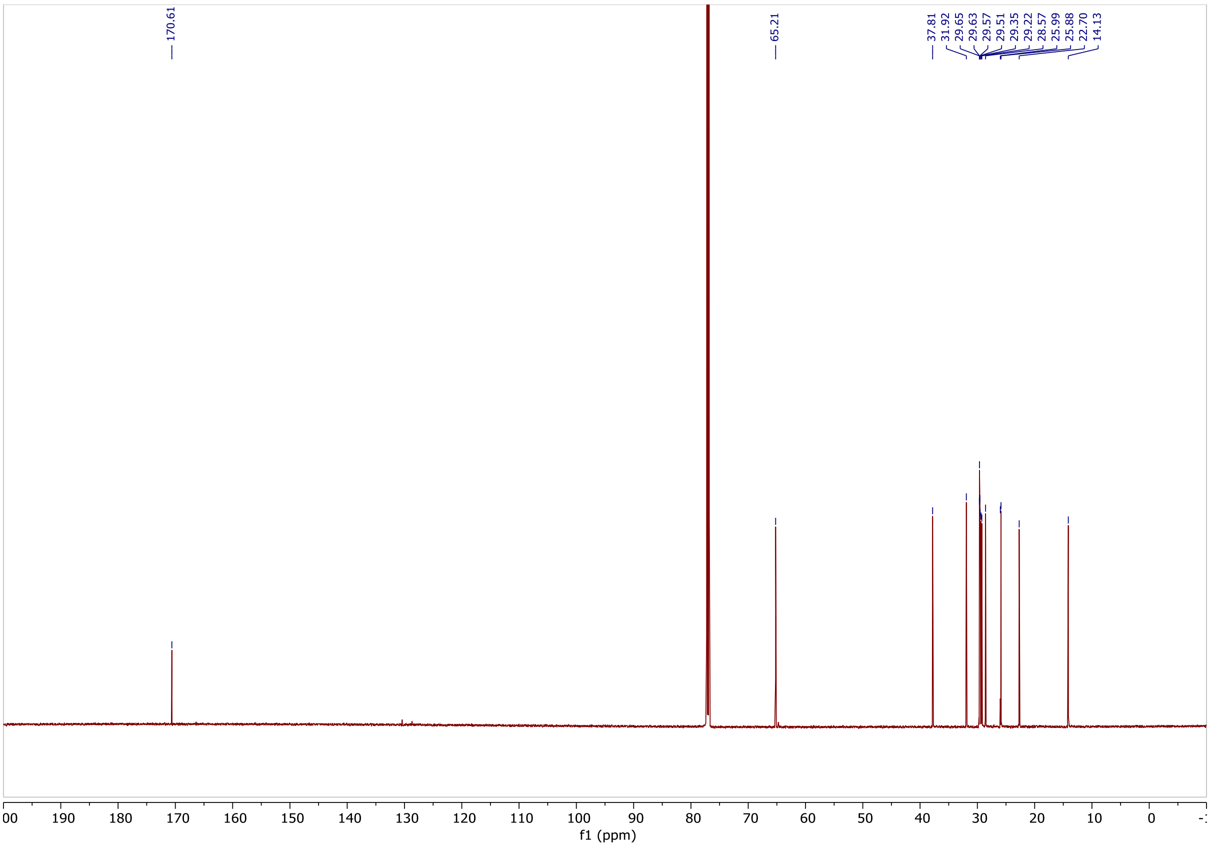


170.61 65.21 37.81 31.92 29.65 29.63 29.57 29.51 29.35 29.22 28.57 25.99 25.88 22.70 14.13
190 180 170 160 150 140 130 120 110 100 90 80 70 60 50 40 30 20 10 0
f1 (ppm)

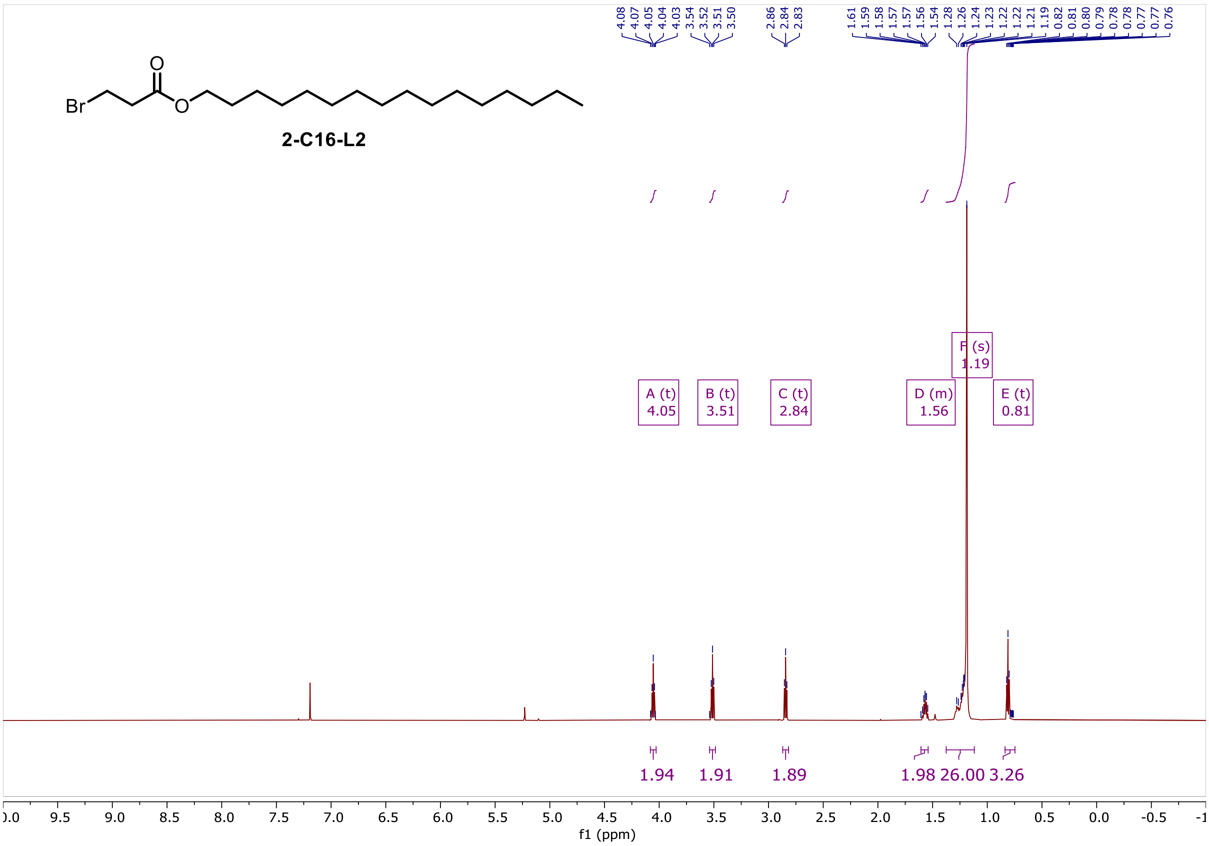

4.08 4.07 4.05 4.04 4.03 3.54 3.52 3.51 3.50 2.86 2.84 2.83 1.61 1.59 1.58 1.57 1.57 1.56 1.54 1.28 1.26 1.24 1.23 1.22 1.22 1.21 1.19 0.82 0.81 0.80 0.79 0.78 0.78 0.77 0.77 0.76
Br O O
2-C16-L2
A (t) 4.05
B (t) 3.51
C (t) 2.84
D (m) 1.56
F (s) 1.19
E (t) 0.81
1.94 1.91 1.89 1.98 26.00 3.26
9.5 9.0 8.5 8.0 7.5 7.0 6.5 6.0 5.5 5.0 4.5 4.0 3.5 3.0 2.5 2.0 1.5 1.0 0.5 0.0 -0.5
f1 (ppm)


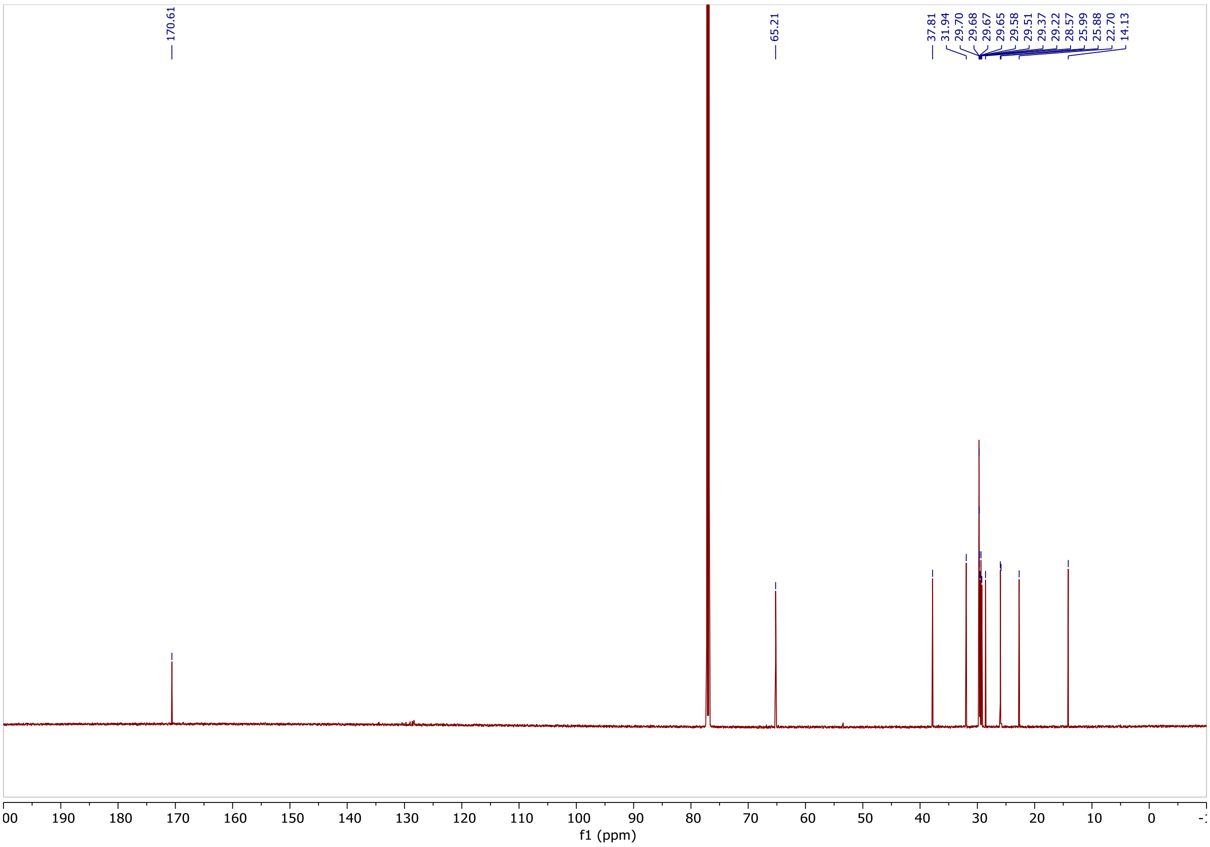

170.61 65.21 37.81 31.94 29.70 29.68 29.67 29.65 29.58 29.51 29.37 29.22 28.57 25.99 25.88 22.70 14.13
190 180 170 160 150 140 130 120 110 100 90 80 70 60 50 40 30 20 10 0
f1 (ppm)

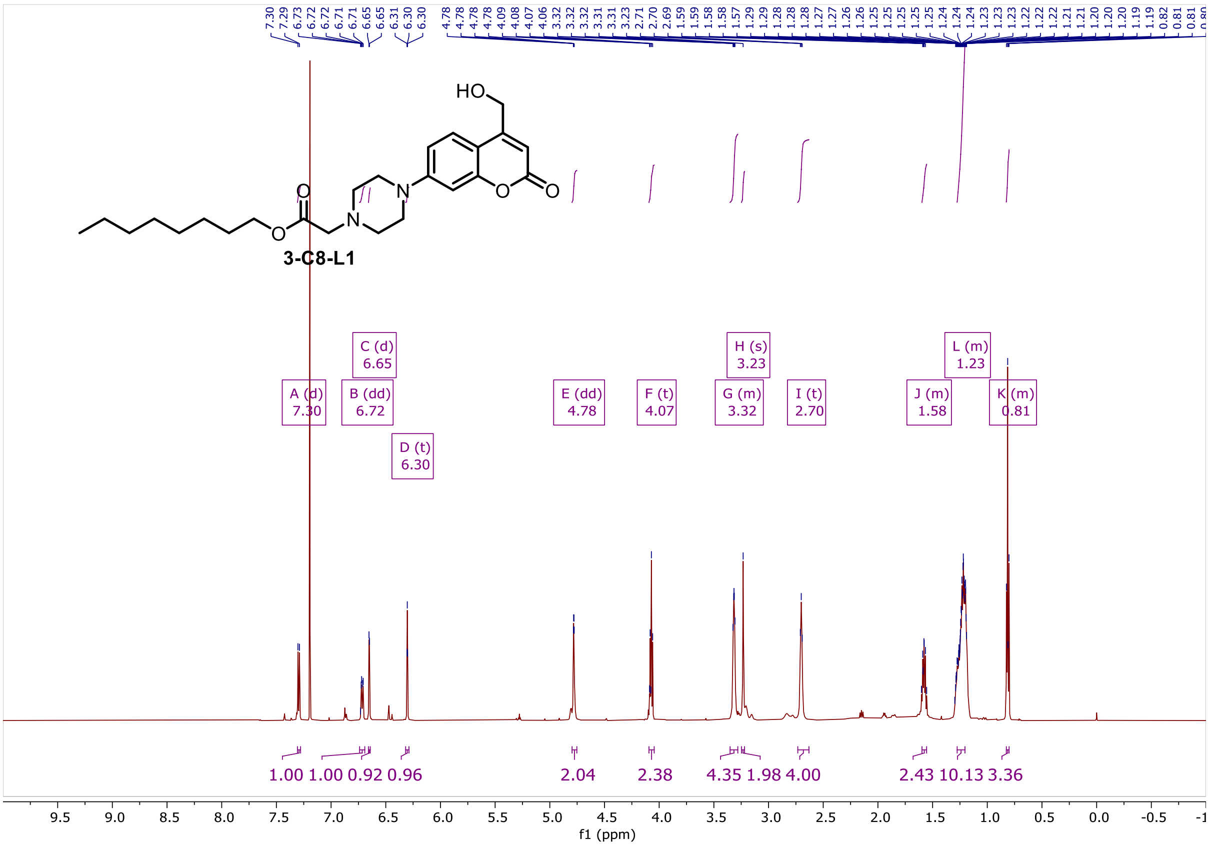

7.30 7.29 6.73 6.72 6.72 6.71 6.71 6.65 6.65 6.31 6.30 6.30 4.78 4.78 4.78 4.78 4.09 4.08 4.07 4.06 3.32 3.32 3.32 3.31 3.31 3.23 2.71 2.70 2.69 1.59 1.59 1.58 1.58 1.57 1.29 1.29 1.28 1.28 1.28 1.27 1.27 1.26 1.26 1.25 1.25 1.25 1.25 1.25 1.24 1.24 1.24 1.23 1.23 1.23 1.22 1.22 1.22 1.21 1.21 1.20 1.20 1.20 1.19 1.19 0.82 0.81 0.81 0.80
HO
O
O
N
N
O
O
3-C8-L1
A (d) 7.30
B (dd) 6.72
C (d) 6.65
D (t) 6.30
E (dd) 4.78
F (t) 4.07
G (m) 3.32
H (s) 3.23
I (t) 2.70
J (m) 1.58
L (m) 1.23
K (m) 0.81
1.00 1.00 0.92 0.96 2.04 2.38 4.35 1.98 4.00 2.43 10.13 3.36
9.5 9.0 8.5 8.0 7.5 7.0 6.5 6.0 5.5 5.0 4.5 4.0 3.5 3.0 2.5 2.0 1.5 1.0 0.5 0.0 -0.5
f1 (ppm)


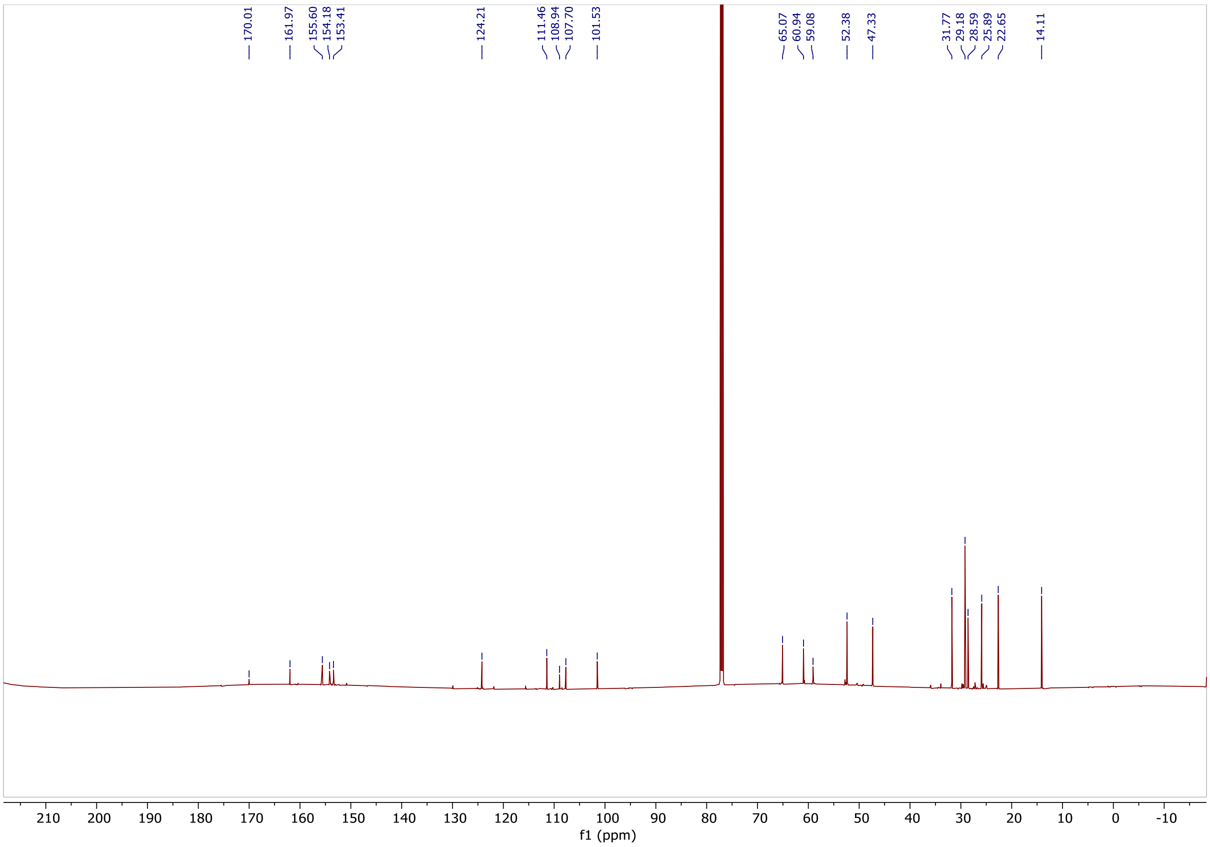

170.01 161.97 155.60 154.18 153.41 124.21 111.46 108.94 107.70 101.53 65.07 60.94 59.08 52.38 47.33 31.77 29.18 28.59 25.89 22.65 14.11
210 200 190 180 170 160 150 140 130 120 110 100 90 80 70 60 50 40 30 20 10 0 -10
f1 (ppm)

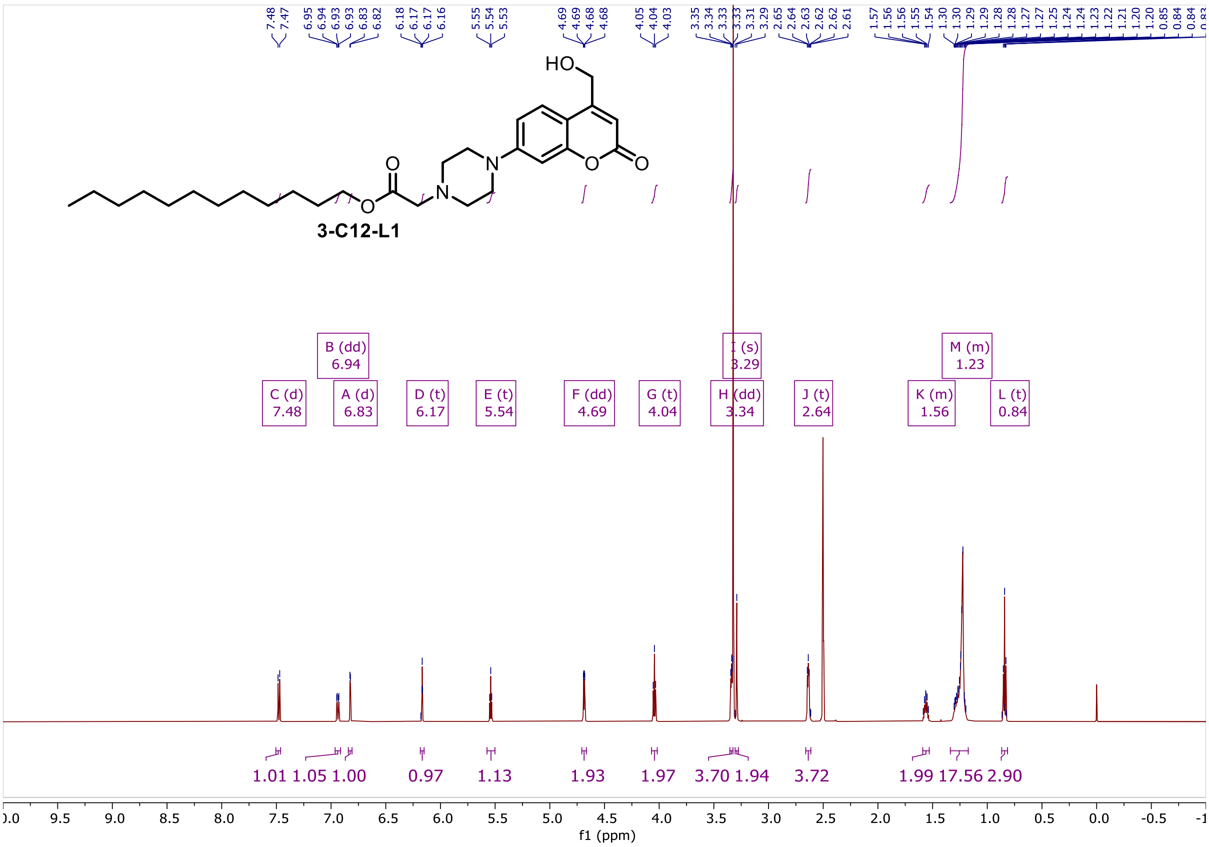

7.48 7.47 6.95 6.94 6.93 6.93 6.83 6.82 6.18 6.17 6.17 6.16 5.55 5.54 5.53 4.69 4.69 4.68 4.68 4.05 4.04 4.03 3.35 3.34 3.33 3.33 3.31 3.29 2.65 2.64 2.63 2.62 2.62 2.61 1.57 1.56 1.56 1.55 1.54 1.30 1.30 1.29 1.29 1.28 1.28 1.27 1.27 1.25 1.24 1.24 1.23 1.22 1.21 1.20 1.20 0.85 0.84 0.84 0.83
HO
O
O
N
N
O
O
3-C12-L1
B (dd) 6.94
I (s) 3.29
M (m) 1.23
C (d) 7.48
A (d) 6.83
D (t) 6.17
E (t) 5.54
F (dd) 4.69
G (t) 4.04
H (dd) 3.34
J (t) 2.64
K (m) 1.56
L (t) 0.84
1.01 1.05 1.00 0.97 1.13 1.93 1.97 3.70 1.94 3.72 1.99 17.56 2.90
9.5 9.0 8.5 8.0 7.5 7.0 6.5 6.0 5.5 5.0 4.5 4.0 3.5 3.0 2.5 2.0 1.5 1.0 0.5 0.0 -0.5
f1 (ppm)


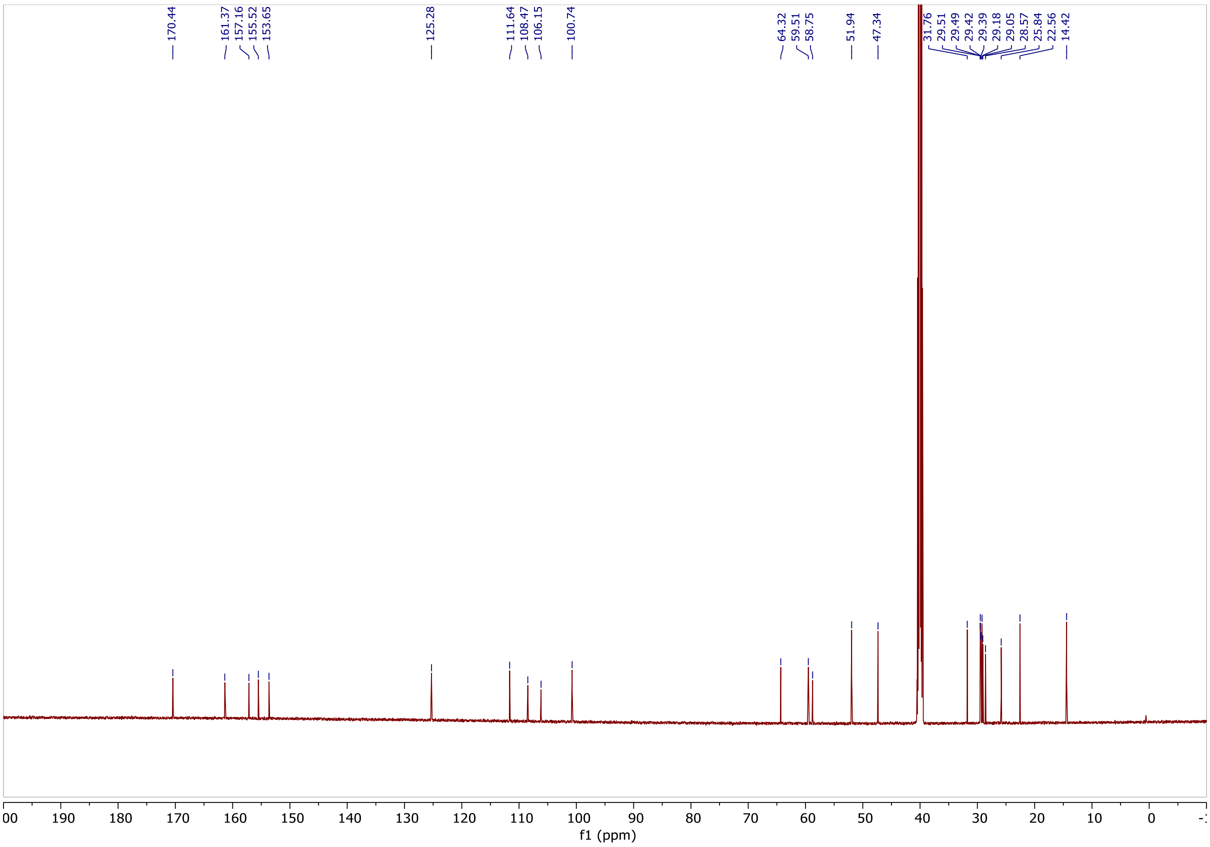

170.44 161.37 157.16 155.52 153.65 125.28 111.64 108.47 106.15 100.74 64.32 59.51 58.75 51.94 47.34 31.76 29.51 29.49 29.42 29.39 29.18 29.05 28.57 25.84 22.56 14.42
190 180 170 160 150 140 130 120 110 100 90 80 70 60 50 40 30 20 10 0
f1 (ppm)

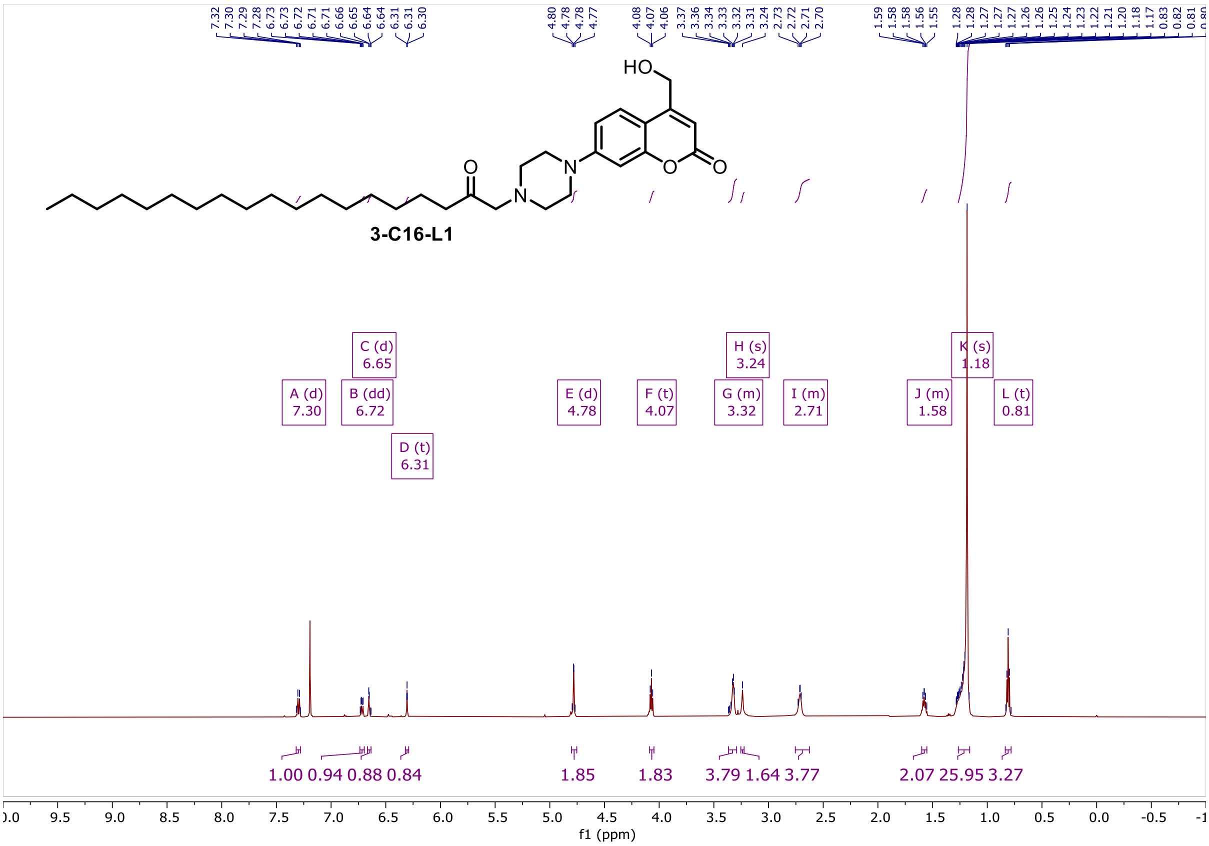

7.32 7.30 7.29 7.28 6.73 6.73 6.72 6.71 6.71 6.66 6.65 6.64 6.64 6.31 6.31 6.30
4.80 4.78 4.78 4.77
4.08 4.07 4.06 3.37 3.36 3.34 3.33 3.32 3.31 3.24 2.73 2.72 2.71 2.70
1.59 1.58 1.58 1.56 1.55
1.28 1.28 1.27 1.27 1.27 1.26 1.26 1.25 1.24 1.23 1.22 1.21 1.20 1.18 1.17 0.83 0.82 0.81 0.80
HO
O
O
O
N
N
3-C16-L1
A (d) 7.30
B (dd) 6.72
C (d) 6.65
D (t) 6.31
E (d) 4.78
F (t) 4.07
G (m) 3.32
H (s) 3.24
I (m) 2.71
J (m) 1.58
K (s) 1.18
L (t) 0.81
1.00 0.94 0.88 0.84 1.85 1.83 3.79 1.64 3.77 2.07 25.95 3.27
9.5 9.0 8.5 8.0 7.5 7.0 6.5 6.0 5.5 5.0 4.5 4.0 3.5 3.0 2.5 2.0 1.5 1.0 0.5 0.0 -0.5
f1 (ppm)


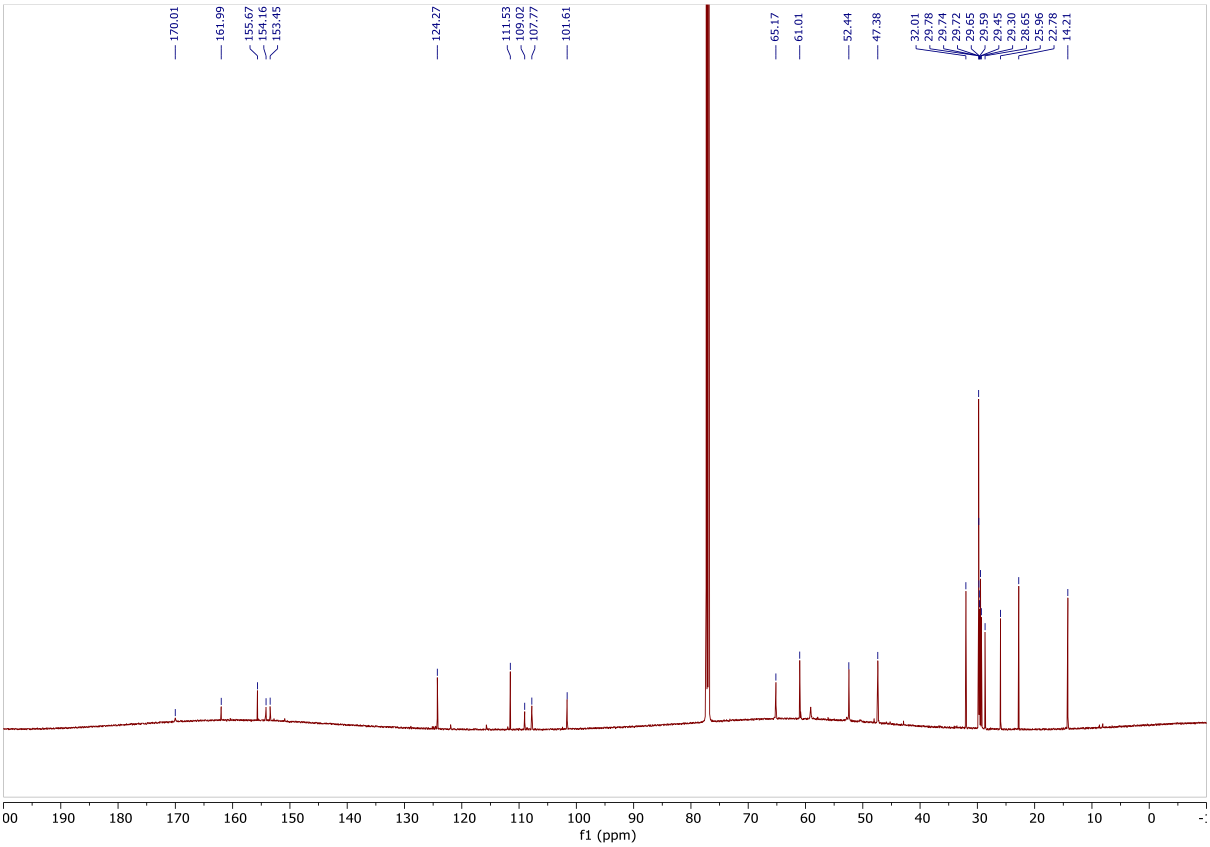

170.01 161.99 155.67 154.16 153.45 124.27 111.53 109.02 107.77 101.61
65.17 61.01 52.44 47.38
32.01 29.78 29.74 29.72 29.65 29.59 29.45 29.30 28.65 25.96 22.78 14.21
190 180 170 160 150 140 130 120 110 100 90 80 70 60 50 40 30 20 10 0
f1 (ppm)

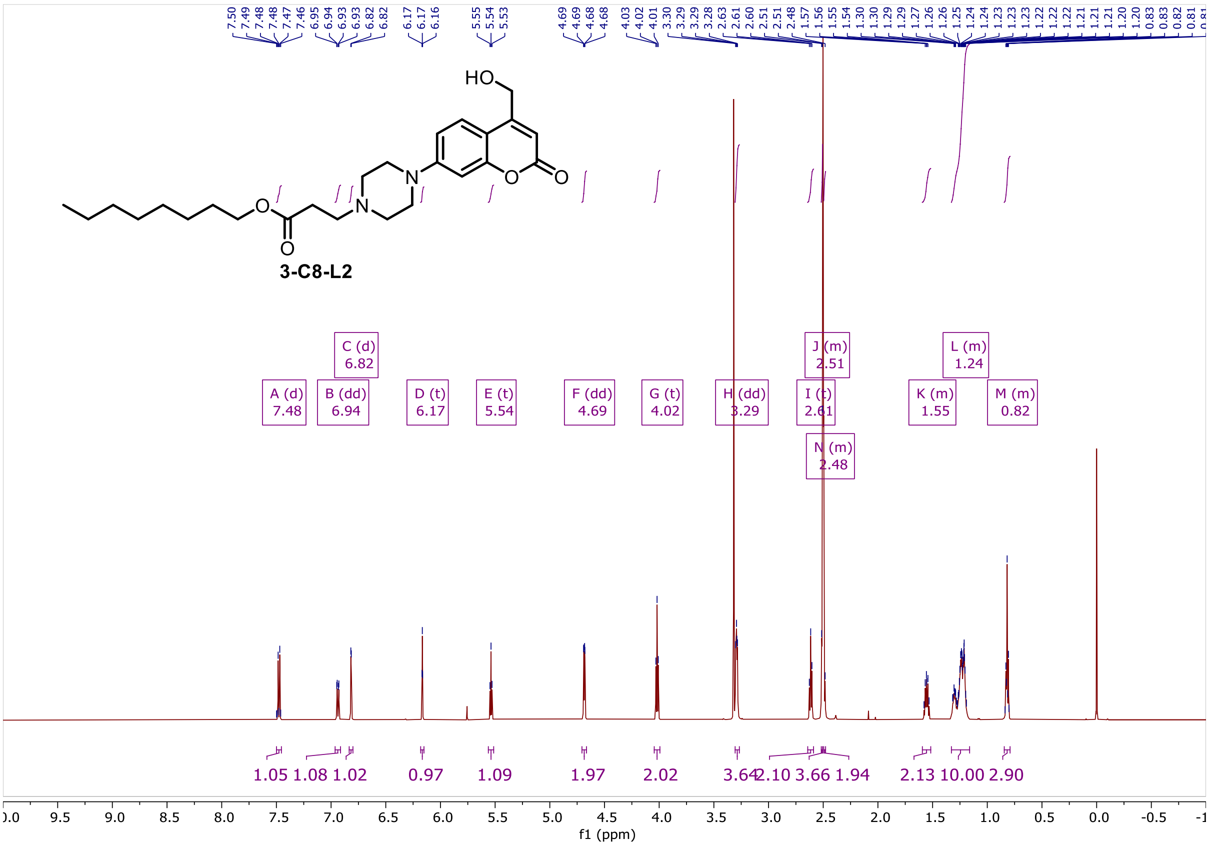

7.50 7.49 7.48 7.48 7.47 7.46 6.95 6.94 6.93 6.93 6.82 6.82 6.17 6.17 6.16 5.55 5.54 5.53 4.69 4.69 4.68 4.68 4.03 4.02 4.01 3.30 3.29 3.29 3.28 2.63 2.61 2.60 2.51 2.51 2.48 1.57 1.56 1.55 1.54 1.30 1.30 1.29 1.29 1.27 1.26 1.26 1.25 1.24 1.24 1.23 1.23 1.23 1.22 1.22 1.22 1.21 1.21 1.21 1.20 1.20 0.83 0.83 0.82 0.81 0.81
HO
O
O
N
N
O
O
**3-C8-L2**
A (d) 7.48
B (dd) 6.94
C (d) 6.82
D (t) 6.17
E (t) 5.54
F (dd) 4.69
G (t) 4.02
H (dd) 3.29
I (t) 2.61
J (m) 2.51
N (m) 2.48
K (m) 1.55
L (m) 1.24
M (m) 0.82
1.05 1.08 1.02 0.97 1.09 1.97 2.02 3.64 2.10 3.66 1.94 2.13 10.00 2.90
9.5 9.0 8.5 8.0 7.5 7.0 6.5 6.0 5.5 5.0 4.5 4.0 3.5 3.0 2.5 2.0 1.5 1.0 0.5 0.0 -0.5
f1 (ppm)


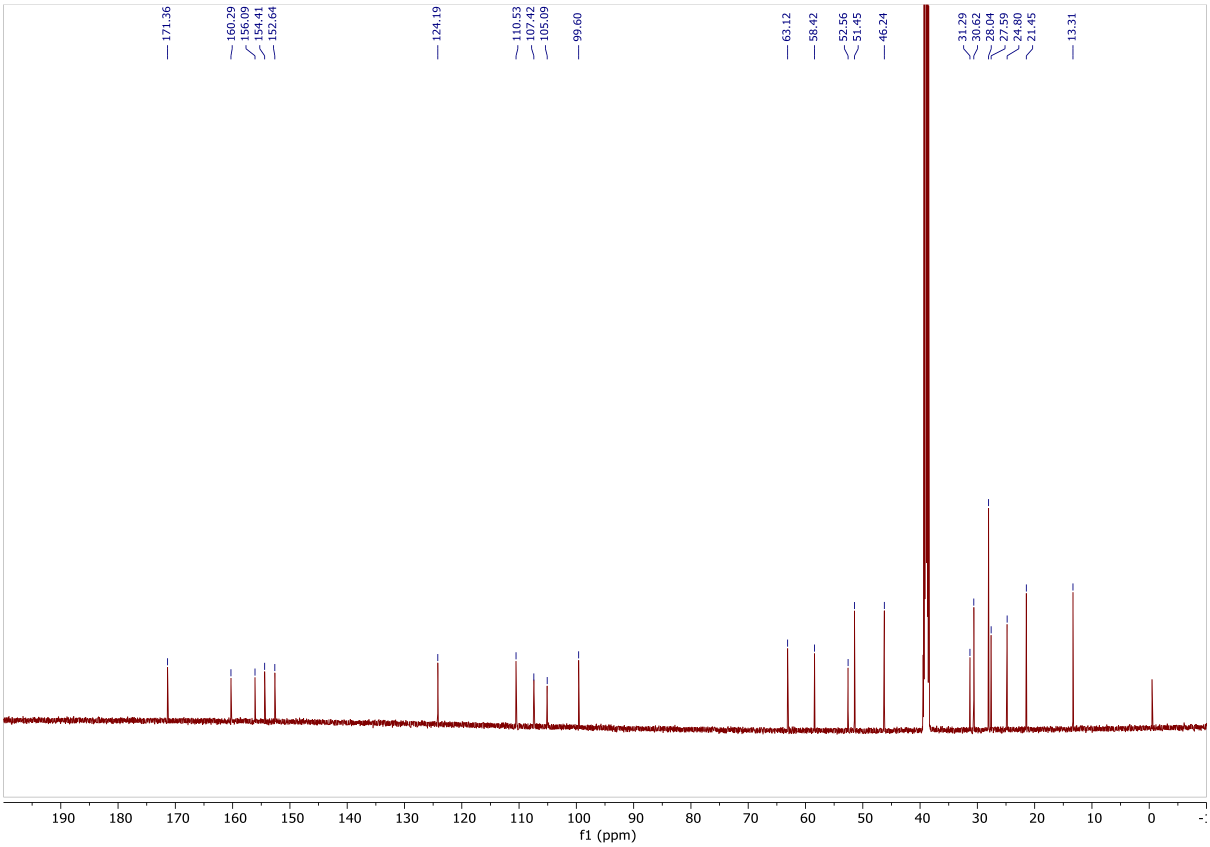

171.36 160.29 156.09 154.41 152.64 124.19 110.53 107.42 105.09 99.60 63.12 58.42 52.56 51.45 46.24 31.29 30.62 28.04 27.59 24.80 21.45 13.31
190 180 170 160 150 140 130 120 110 100 90 80 70 60 50 40 30 20 10 0
f1 (ppm)

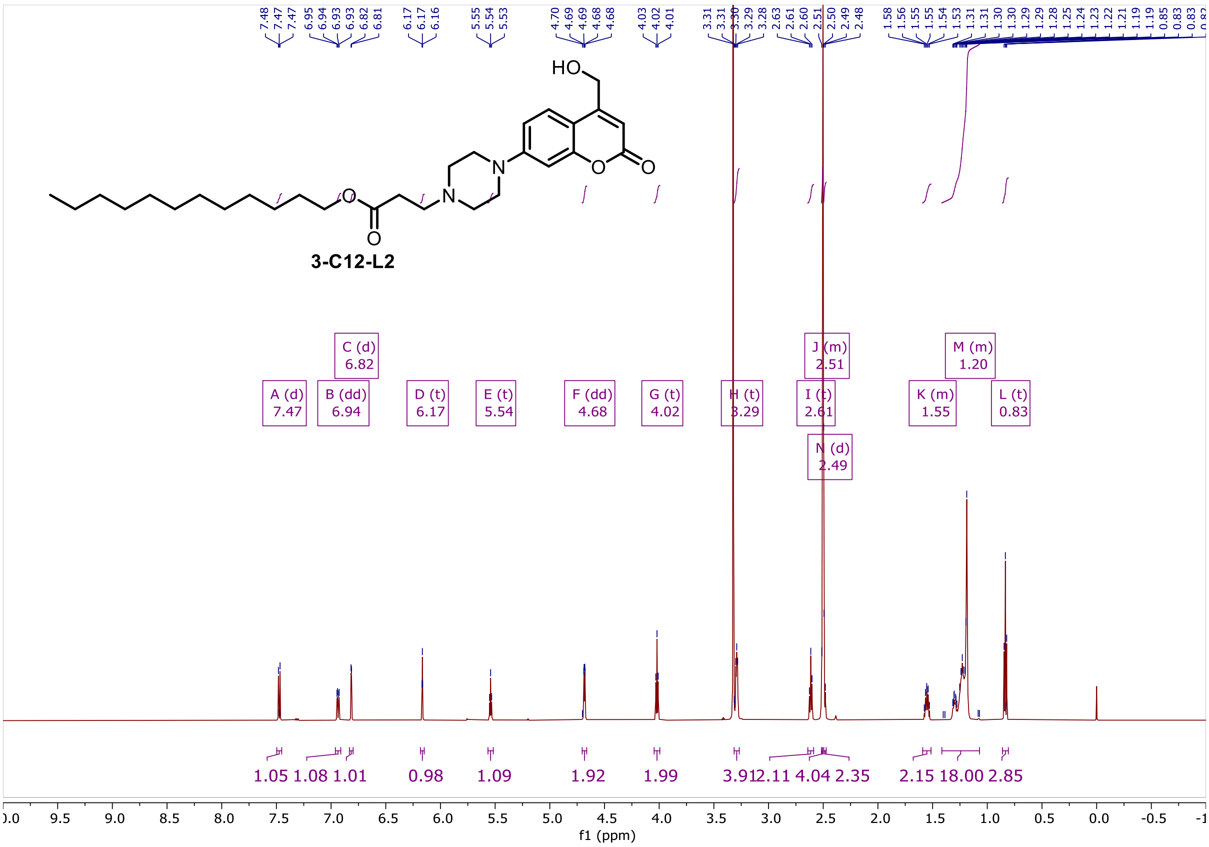

7.48 7.47 7.47 6.95 6.94 6.93 6.93 6.82 6.81 6.17 6.17 6.16 5.55 5.54 5.53 4.70 4.69 4.69 4.68 4.68 4.03 4.02 4.01 3.31 3.31 3.30 3.29 3.28 2.63 2.61 2.60 2.51 2.50 2.49 2.48 1.58 1.56 1.55 1.55 1.54 1.53 1.31 1.31 1.30 1.30 1.29 1.29 1.28 1.25 1.24 1.23 1.22 1.21 1.19 1.19 0.85 0.83 0.83 0.82
HO
N
N
O
O
O
O
3-C12-L2
A (d) 7.47
B (dd) 6.94
C (d) 6.82
D (t) 6.17
E (t) 5.54
F (dd) 4.68
G (t) 4.02
H (t) 3.29
I (t) 2.61
J (m) 2.51
N (d) 2.49
K (m) 1.55
M (m) 1.20
L (t) 0.83
1.05 1.08 1.01 0.98 1.09 1.92 1.99 3.91 2.11 4.04 2.35 2.15 18.00 2.85
9.5 9.0 8.5 8.0 7.5 7.0 6.5 6.0 5.5 5.0 4.5 4.0 3.5 3.0 2.5 2.0 1.5 1.0 0.5 0.0 -0.5
f1 (ppm)


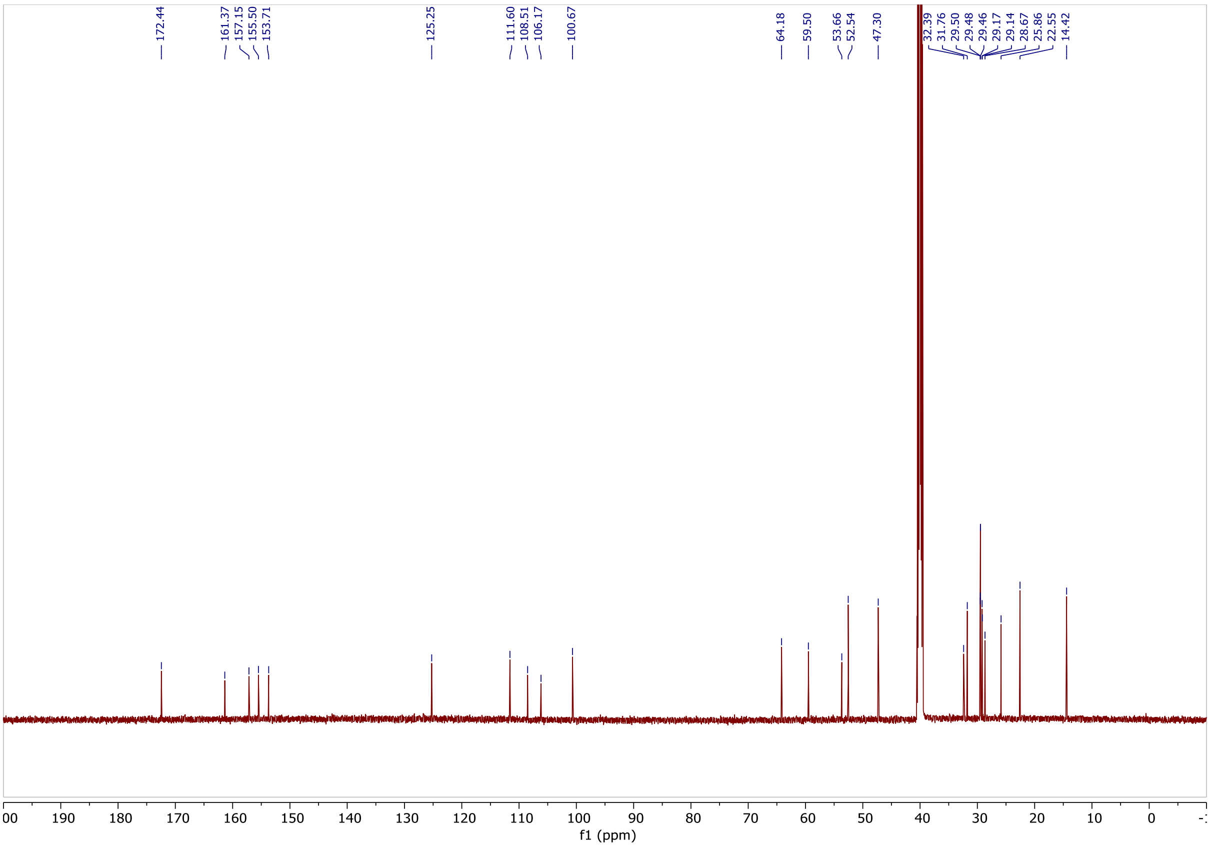

172.44 161.37 157.15 155.50 153.71 125.25 111.60 108.51 106.17 100.67 64.18 59.50 53.66 52.54 47.30 32.39 31.76 29.50 29.48 29.46 29.17 29.14 28.67 25.86 22.55 14.42
190 180 170 160 150 140 130 120 110 100 90 80 70 60 50 40 30 20 10 0
f1 (ppm)

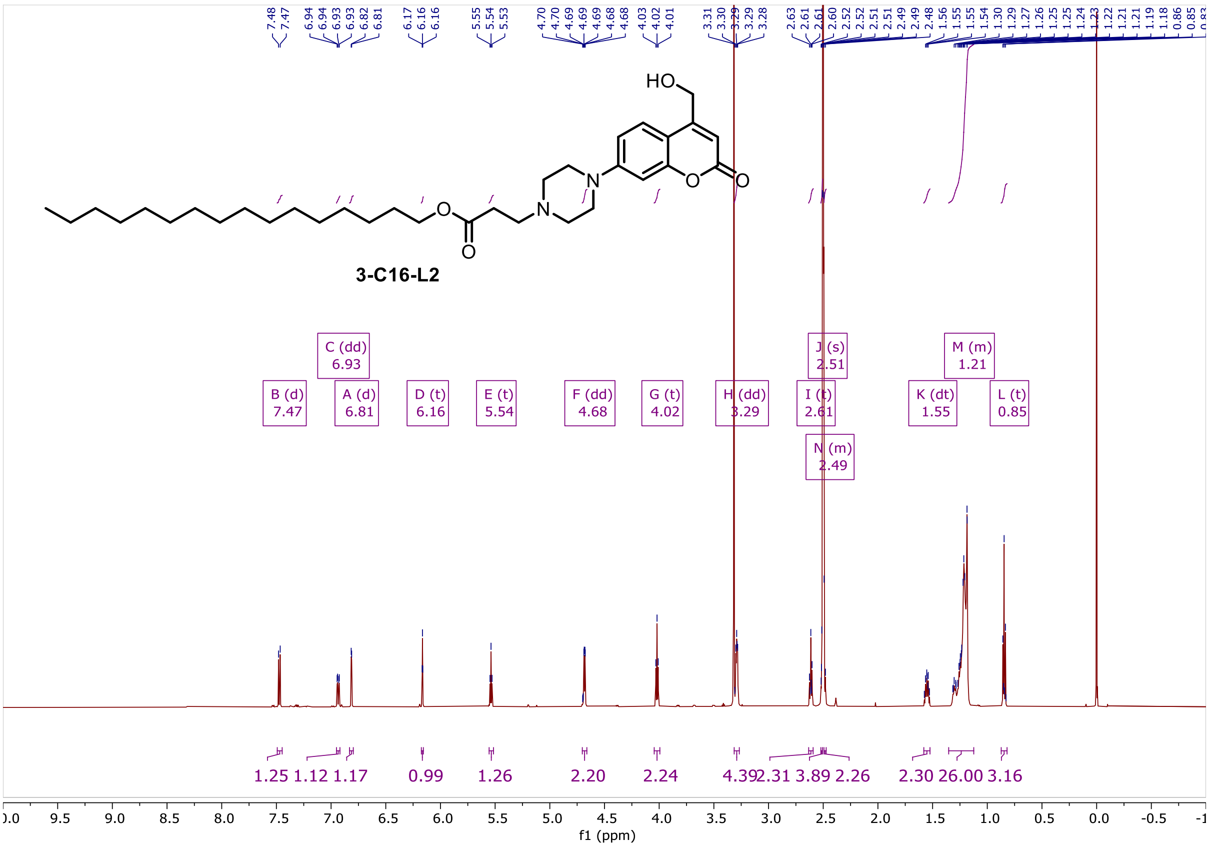

7.48 7.47 6.94 6.94 6.93 6.93 6.82 6.81 6.17 6.16 6.16 5.55 5.54 5.53 4.70 4.70 4.69 4.69 4.69 4.68 4.68 4.03 4.02 4.01 3.31 3.30 3.29 3.29 3.28 2.63 2.61 2.61 2.60 2.52 2.52 2.51 2.51 2.49 2.49 2.48 1.56 1.55 1.55 1.54 1.30 1.29 1.27 1.26 1.25 1.25 1.24 1.23 1.22 1.21 1.21 1.19 1.18 0.86 0.85 0.83
HO
N
N
O
O
O
O
**3-C16-L2**
C (dd) 6.93
J (s) 2.51
M (m) 1.21
B (d) 7.47
A (d) 6.81
D (t) 6.16
E (t) 5.54
F (dd) 4.68
G (t) 4.02
H (dd) 3.29
I (t) 2.61
K (dt) 1.55
L (t) 0.85
N (m) 2.49
1.25 1.12 1.17 0.99 1.26 2.20 2.24 4.39 2.31 3.89 2.26 2.30 26.00 3.16
9.5 9.0 8.5 8.0 7.5 7.0 6.5 6.0 5.5 5.0 4.5 4.0 3.5 3.0 2.5 2.0 1.5 1.0 0.5 0.0 -0.5
f1 (ppm)


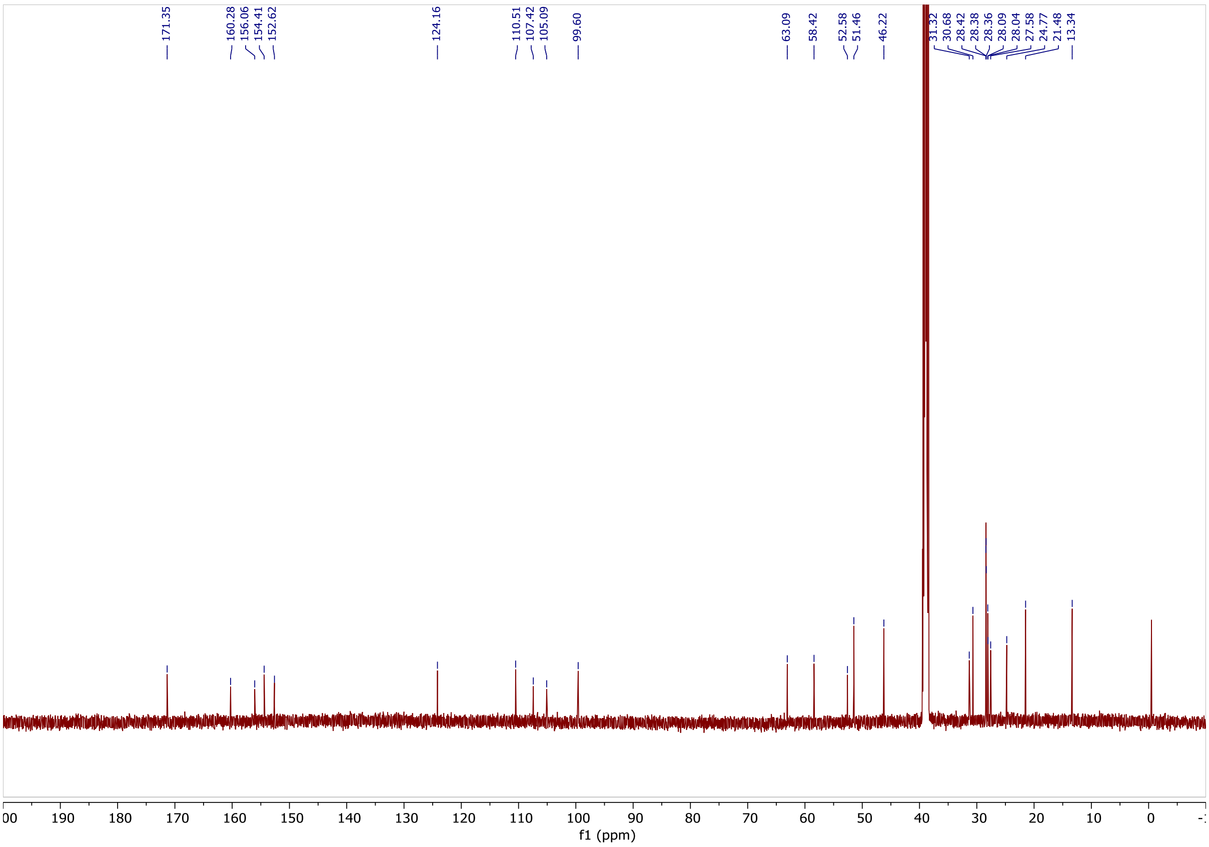

171.35 160.28 156.06 154.41 152.62 124.16 110.51 107.42 105.09 99.60 63.09 58.42 52.58 51.46 46.22 31.32 30.68 28.42 28.38 28.36 28.09 28.04 27.58 24.77 21.48 13.34
190 180 170 160 150 140 130 120 110 100 90 80 70 60 50 40 30 20 10 0
f1 (ppm)

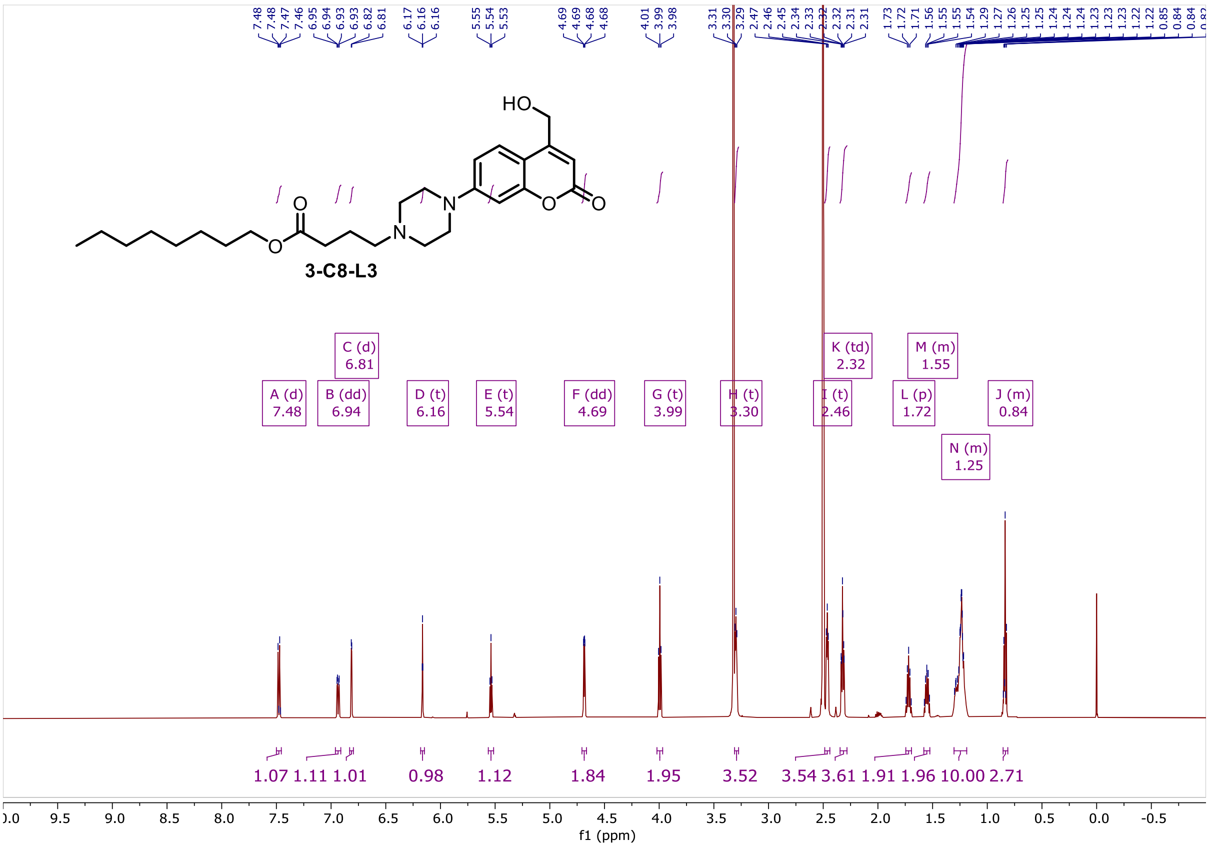

7.48 7.48 7.47 7.46 6.95 6.94 6.93 6.93 6.82 6.81 6.17 6.16 6.16 5.55 5.54 5.53 4.69 4.69 4.68 4.68 4.01 3.99 3.98 3.31 3.30 3.29 2.47 2.46 2.45 2.34 2.33 2.32 2.32 2.31 2.31 1.73 1.72 1.71 1.56 1.55 1.55 1.54 1.29 1.27 1.26 1.25 1.25 1.24 1.24 1.24 1.23 1.23 1.23 1.22 1.22 0.85 0.84 0.84 0.82
HO
O
O
O
O
N
N
3-C8-L3
C (d) 6.81
K (td) 2.32
M (m) 1.55
A (d) 7.48
B (dd) 6.94
D (t) 6.16
E (t) 5.54
F (dd) 4.69
G (t) 3.99
H (t) 3.30
I (t) 2.46
L (p) 1.72
J (m) 0.84
N (m) 1.25
1.07 1.11 1.01 0.98 1.12 1.84 1.95 3.52 3.54 3.61 1.91 1.96 10.00 2.71
9.5 9.0 8.5 8.0 7.5 7.0 6.5 6.0 5.5 5.0 4.5 4.0 3.5 3.0 2.5 2.0 1.5 1.0 0.5 0.0 -0.5
f1 (ppm)


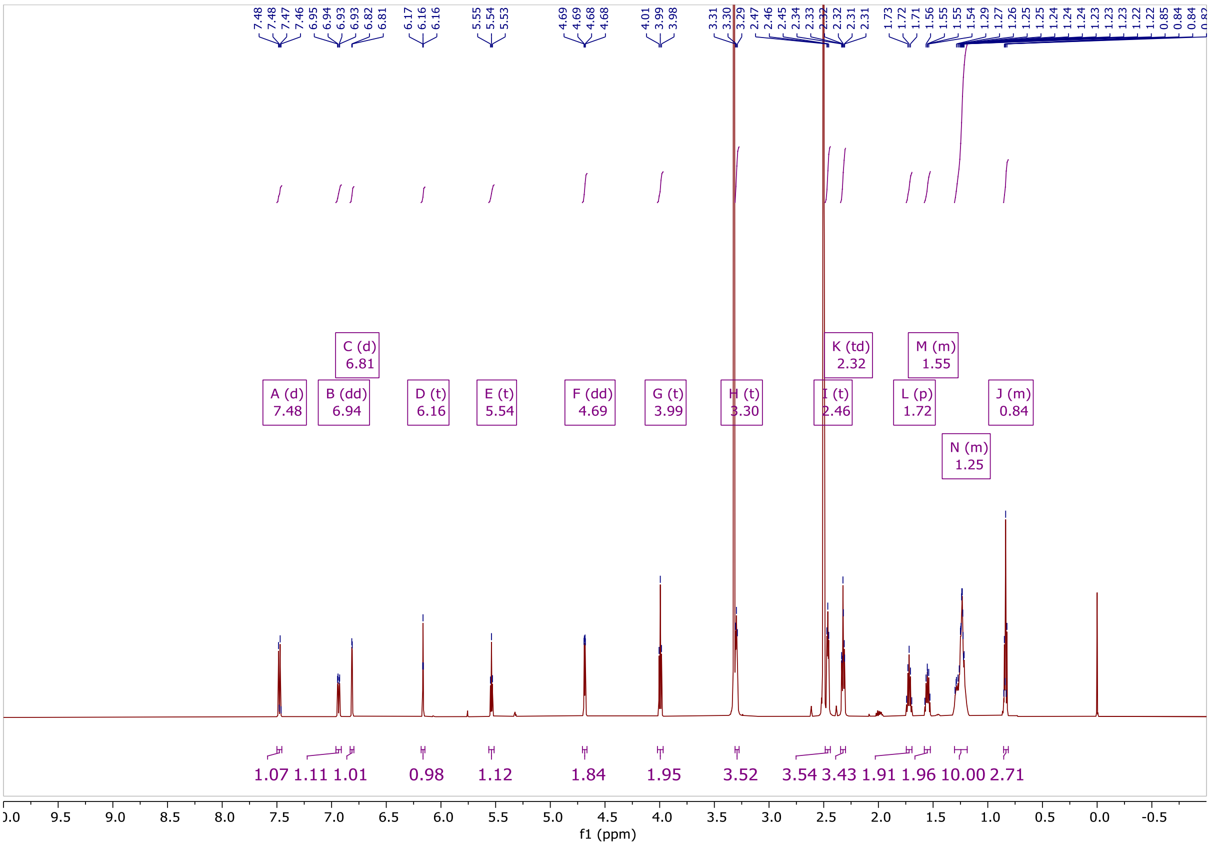

7.48 7.48 7.47 7.46 6.95 6.94 6.93 6.93 6.82 6.81 6.17 6.16 6.16 5.55 5.54 5.53 4.69 4.69 4.68 4.68 4.01 3.99 3.98 3.31 3.30 3.29 2.47 2.46 2.45 2.34 2.33 2.32 2.32 2.31 2.31 1.73 1.72 1.71 1.56 1.55 1.55 1.54 1.29 1.27 1.26 1.25 1.25 1.24 1.24 1.24 1.23 1.23 1.23 1.22 1.22 0.85 0.84 0.84 0.82
C (d) 6.81
K (td) 2.32
M (m) 1.55
A (d) 7.48
B (dd) 6.94
D (t) 6.16
E (t) 5.54
F (dd) 4.69
G (t) 3.99
H (t) 3.30
I (t) 2.46
L (p) 1.72
J (m) 0.84
N (m) 1.25
1.07 1.11 1.01 0.98 1.12 1.84 1.95 3.52 3.54 3.43 1.91 1.96 10.00 2.71
9.5 9.0 8.5 8.0 7.5 7.0 6.5 6.0 5.5 5.0 4.5 4.0 3.5 3.0 2.5 2.0 1.5 1.0 0.5 0.0 -0.5
f1 (ppm)

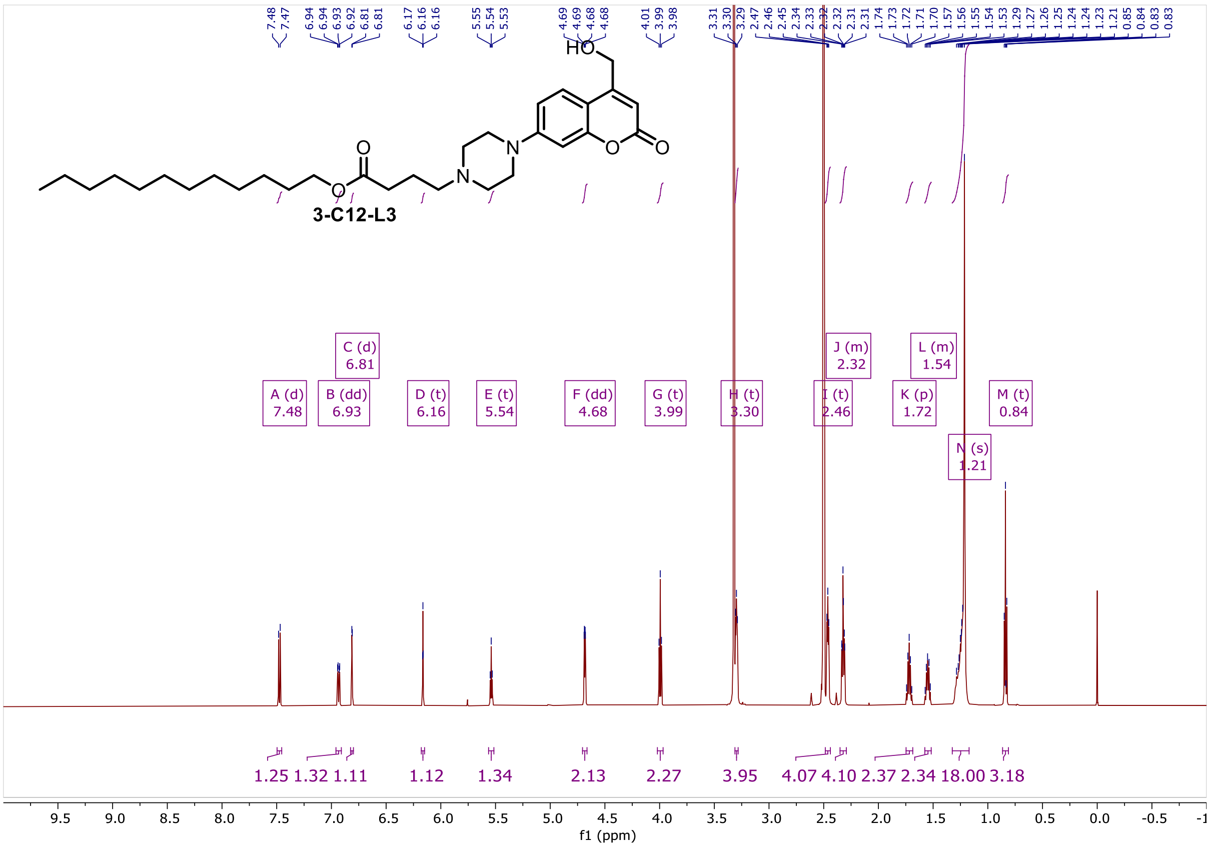

7.48 7.47 6.94 6.94 6.93 6.92 6.81 6.81 6.17 6.16 6.16 5.55 5.54 5.53 4.69 4.69 4.68 4.68 4.01 3.99 3.98 3.31 3.30 3.29 2.47 2.46 2.45 2.34 2.33 2.32 2.32 2.31 2.31 1.74 1.73 1.72 1.71 1.70 1.57 1.56 1.55 1.54 1.53 1.29 1.27 1.26 1.25 1.24 1.24 1.23 1.21 0.85 0.84 0.83 0.83
HO
O
O
N
N
O
O
3-C12-L3
A (d) 7.48
B (dd) 6.93
C (d) 6.81
D (t) 6.16
E (t) 5.54
F (dd) 4.68
G (t) 3.99
H (t) 3.30
I (t) 2.46
J (m) 2.32
K (p) 1.72
L (m) 1.54
M (t) 0.84
N (s) 1.21
1.25 1.32 1.11 1.12 1.34 2.13 2.27 3.95 4.07 4.10 2.37 2.34 18.00 3.18
9.5 9.0 8.5 8.0 7.5 7.0 6.5 6.0 5.5 5.0 4.5 4.0 3.5 3.0 2.5 2.0 1.5 1.0 0.5 0.0 -0.5
f1 (ppm)


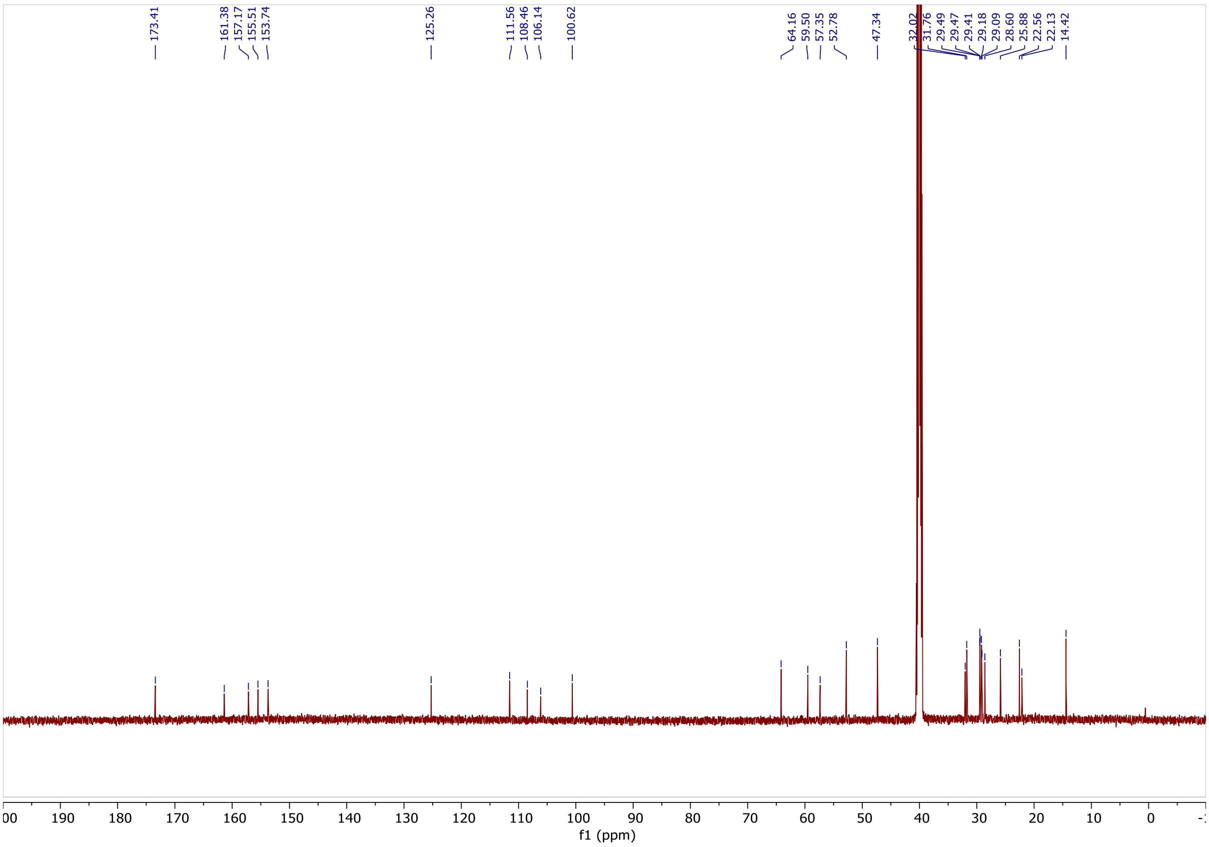

173.41 161.38 157.17 155.51 153.74 125.26 111.56 108.46 106.14 100.62 64.16 59.50 57.35 52.78 47.34 32.02 31.76 29.49 29.47 29.41 29.18 29.09 28.60 25.88 22.56 22.13 14.42
190 180 170 160 150 140 130 120 110 100 90 80 70 60 50 40 30 20 10 0
f1 (ppm)

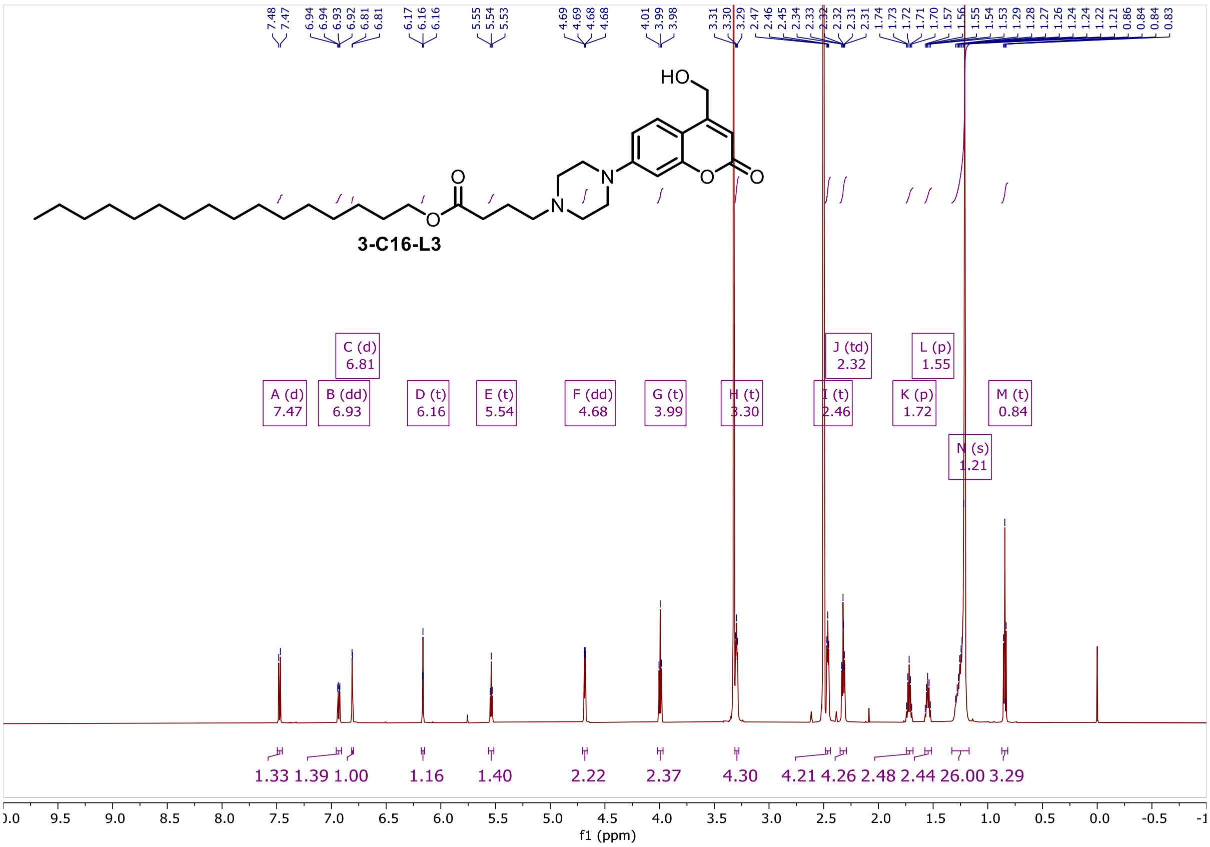

7.48 7.47 6.94 6.94 6.93 6.92 6.81 6.81 6.17 6.16 6.16 5.55 5.54 5.53 4.69 4.69 4.68 4.68 4.01 3.99 3.98 3.31 3.30 3.29 2.47 2.46 2.45 2.34 2.33 2.32 2.32 2.31 2.31 1.74 1.73 1.72 1.71 1.70 1.57 1.56 1.55 1.54 1.53 1.29 1.28 1.27 1.26 1.24 1.24 1.22 1.21 0.86 0.84 0.84 0.83
HO
O
O
O
O
N
N
3-C16-L3
A (d) 7.47
B (dd) 6.93
C (d) 6.81
D (t) 6.16
E (t) 5.54
F (dd) 4.68
G (t) 3.99
H (t) 3.30
I (t) 2.46
J (td) 2.32
K (p) 1.72
L (p) 1.55
M (t) 0.84
N (s) 1.21
1.33 1.39 1.00 1.16 1.40 2.22 2.37 4.30 4.21 4.26 2.48 2.44 26.00 3.29
9.5 9.0 8.5 8.0 7.5 7.0 6.5 6.0 5.5 5.0 4.5 4.0 3.5 3.0 2.5 2.0 1.5 1.0 0.5 0.0 -0.5
f1 (ppm)


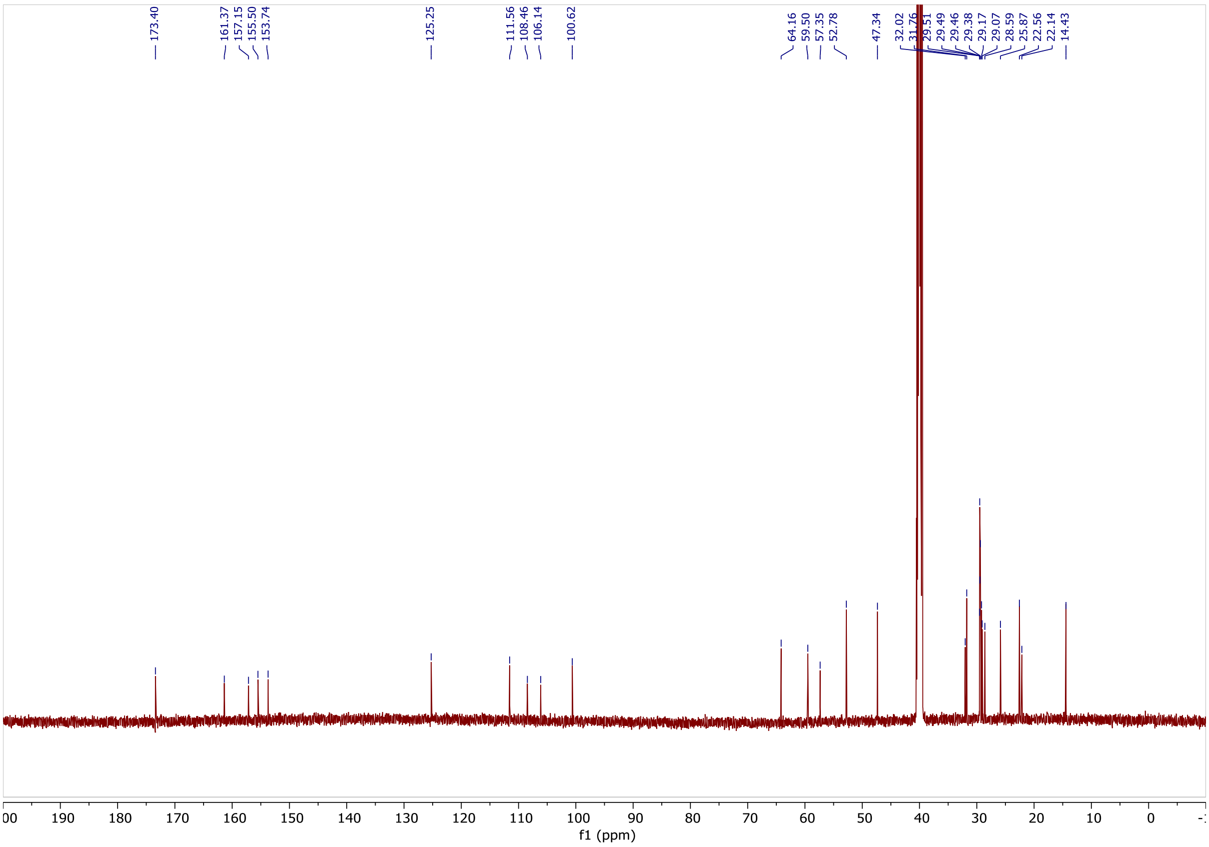

173.40 161.37 157.15 155.50 153.74 125.25 111.56 108.46 106.14 100.62 64.16 59.50 57.35 52.78 47.34 32.02 31.76 29.51 29.49 29.46 29.38 29.17 29.07 28.59 25.87 22.56 22.14 14.43
190 180 170 160 150 140 130 120 110 100 90 80 70 60 50 40 30 20 10 0
f1 (ppm)

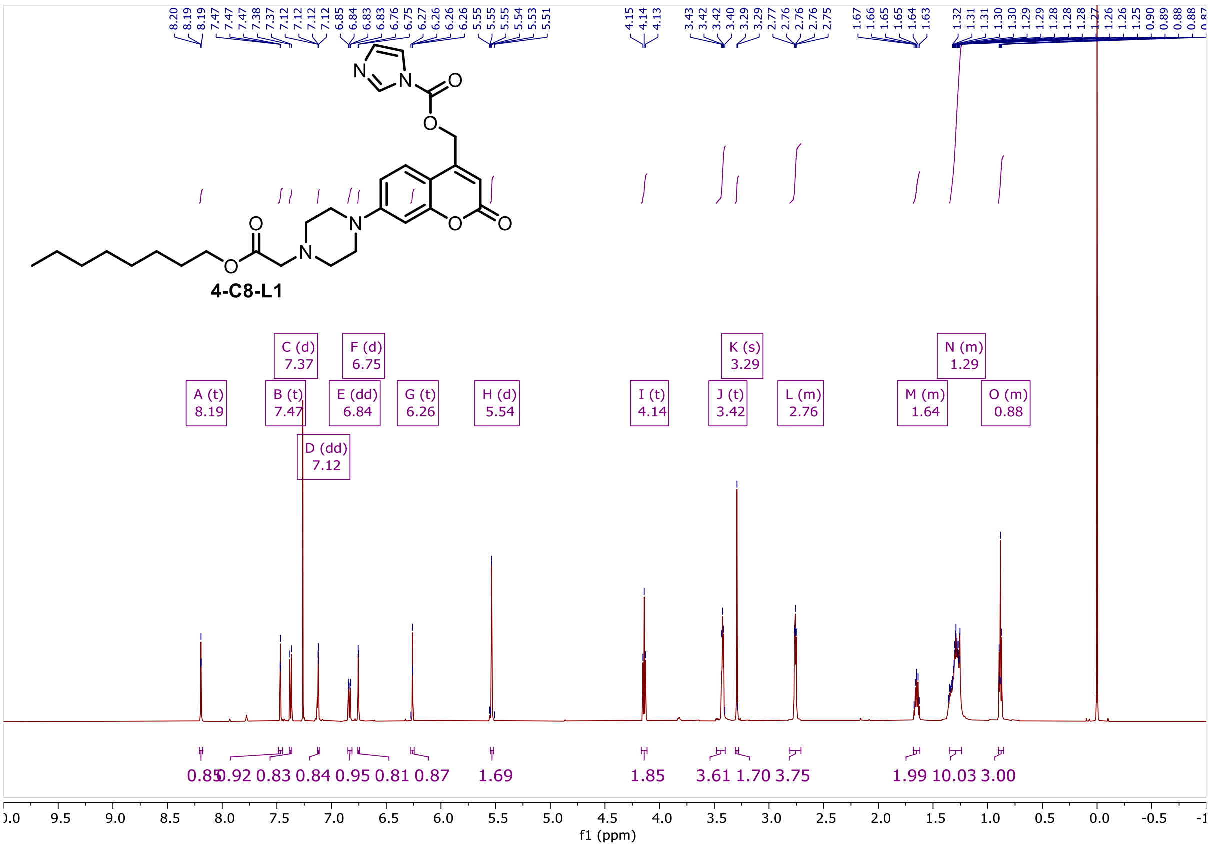

8.20 8.19 8.19 7.47 7.47 7.47 7.38 7.37 7.12 7.12 7.12 7.12 6.85 6.84 6.83 6.83 6.76 6.75 6.27 6.26 6.26 6.26 5.55 5.55 5.55 5.54 5.53 5.51
4.15 4.14 4.13
3.43 3.42 3.42 3.40 3.29 3.29 2.77 2.76 2.76 2.76 2.75
1.67 1.66 1.65 1.65 1.64 1.63
1.32 1.31 1.31 1.30 1.30 1.29 1.29 1.28 1.28 1.28 1.27 1.26 1.26 1.25 0.90 0.89 0.88 0.88 0.87
N N O O O O N N O O
**4-C8-L1**
A (t) 8.19
B (t) 7.47
C (d) 7.37
D (dd) 7.12
E (dd) 6.84
F (d) 6.75
G (t) 6.26
H (d) 5.54
I (t) 4.14
J (t) 3.42
K (s) 3.29
L (m) 2.76
M (m) 1.64
N (m) 1.29
O (m) 0.88
0.85 0.92 0.83 0.84 0.95 0.81 0.87 1.69 1.85 3.61 1.70 3.75 1.99 10.03 3.00
9.5 9.0 8.5 8.0 7.5 7.0 6.5 6.0 5.5 5.0 4.5 4.0 3.5 3.0 2.5 2.0 1.5 1.0 0.5 0.0 -0.5
f1 (ppm)


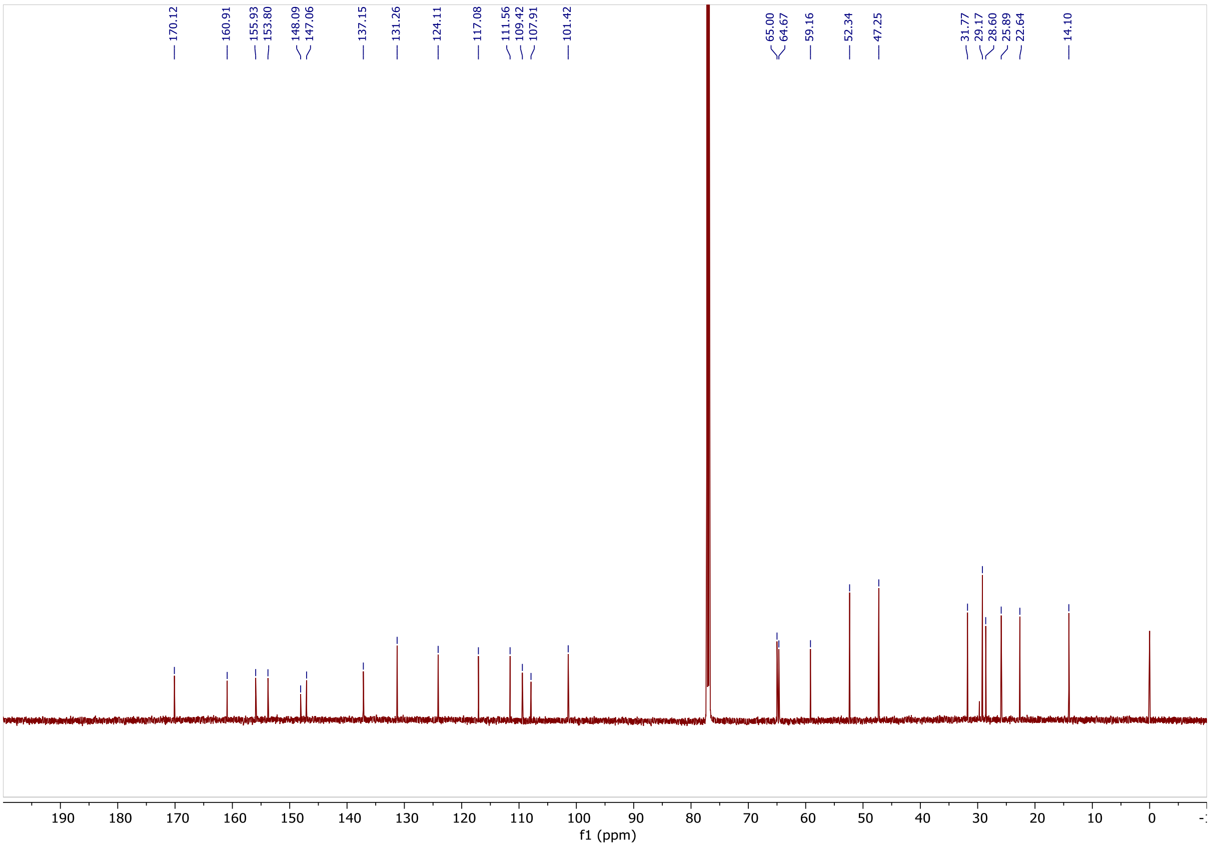

170.12 160.91 155.93 153.80 148.09 147.06 137.15 131.26 124.11 117.08 111.56 109.42 107.91 101.42
65.00 64.67 59.16 52.34 47.25 31.77 29.17 28.60 25.89 22.64 14.10
190 180 170 160 150 140 130 120 110 100 90 80 70 60 50 40 30 20 10 0
f1 (ppm)

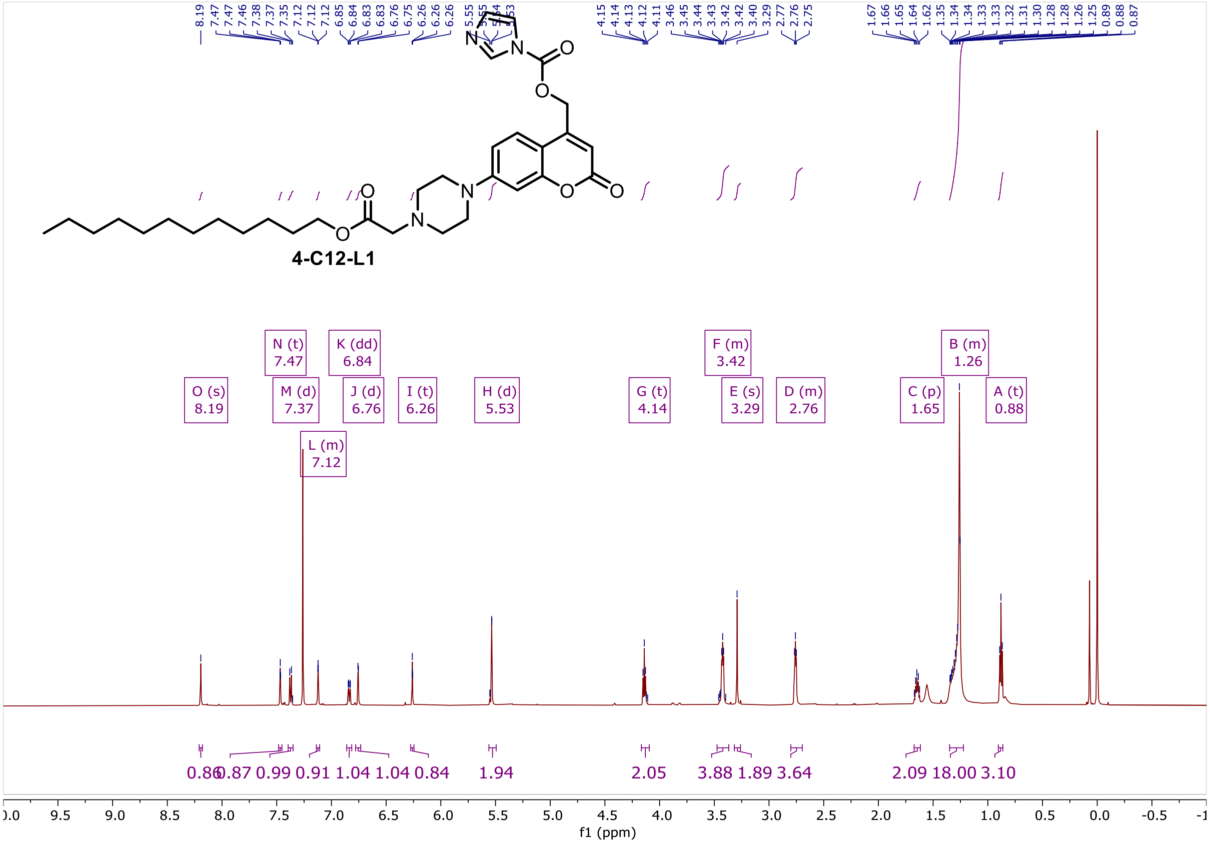

8.19 7.47 7.47 7.46 7.38 7.37 7.35 7.12 7.12 7.12 6.85 6.84 6.83 6.83 6.76 6.75 6.26 6.26 6.26 5.55 5.55 5.54 5.53
4.15 4.14 4.13 4.12 4.11 3.46 3.45 3.44 3.43 3.42 3.42 3.40 3.29 2.77 2.76 2.75
1.67 1.66 1.65 1.64 1.62 1.35 1.34 1.34 1.33 1.33 1.32 1.31 1.30 1.28 1.28 1.26 1.25 0.89 0.88 0.87
4-C12-L1
O (s) 8.19
N (t) 7.47
M (d) 7.37
L (m) 7.12
K (dd) 6.84
J (d) 6.76
I (t) 6.26
H (d) 5.53
G (t) 4.14
F (m) 3.42
E (s) 3.29
D (m) 2.76
C (p) 1.65
B (m) 1.26
A (t) 0.88
0.86 0.87 0.99 0.91 1.04 1.04 0.84 1.94 2.05 3.88 1.89 3.64 2.09 18.00 3.10
9.5 9.0 8.5 8.0 7.5 7.0 6.5 6.0 5.5 5.0 4.5 4.0 3.5 3.0 2.5 2.0 1.5 1.0 0.5 0.0 -0.5
f1 (ppm)


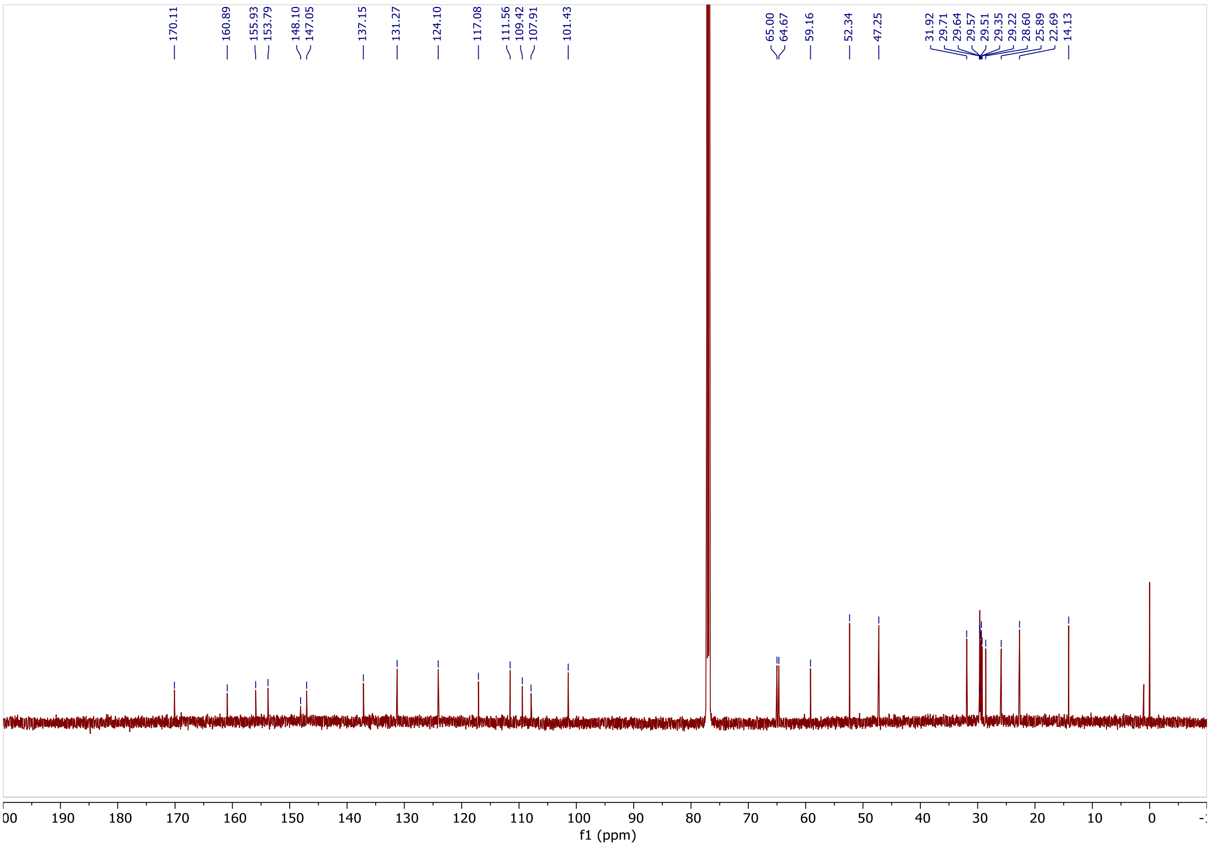

170.11 160.89 155.93 153.79 148.10 147.05 137.15 131.27 124.10 117.08 111.56 109.42 107.91 101.43
65.00 64.67 59.16 52.34 47.25 31.92 29.71 29.64 29.57 29.51 29.35 29.22 28.60 25.89 22.69 14.13
190 180 170 160 150 140 130 120 110 100 90 80 70 60 50 40 30 20 10 0
f1 (ppm)

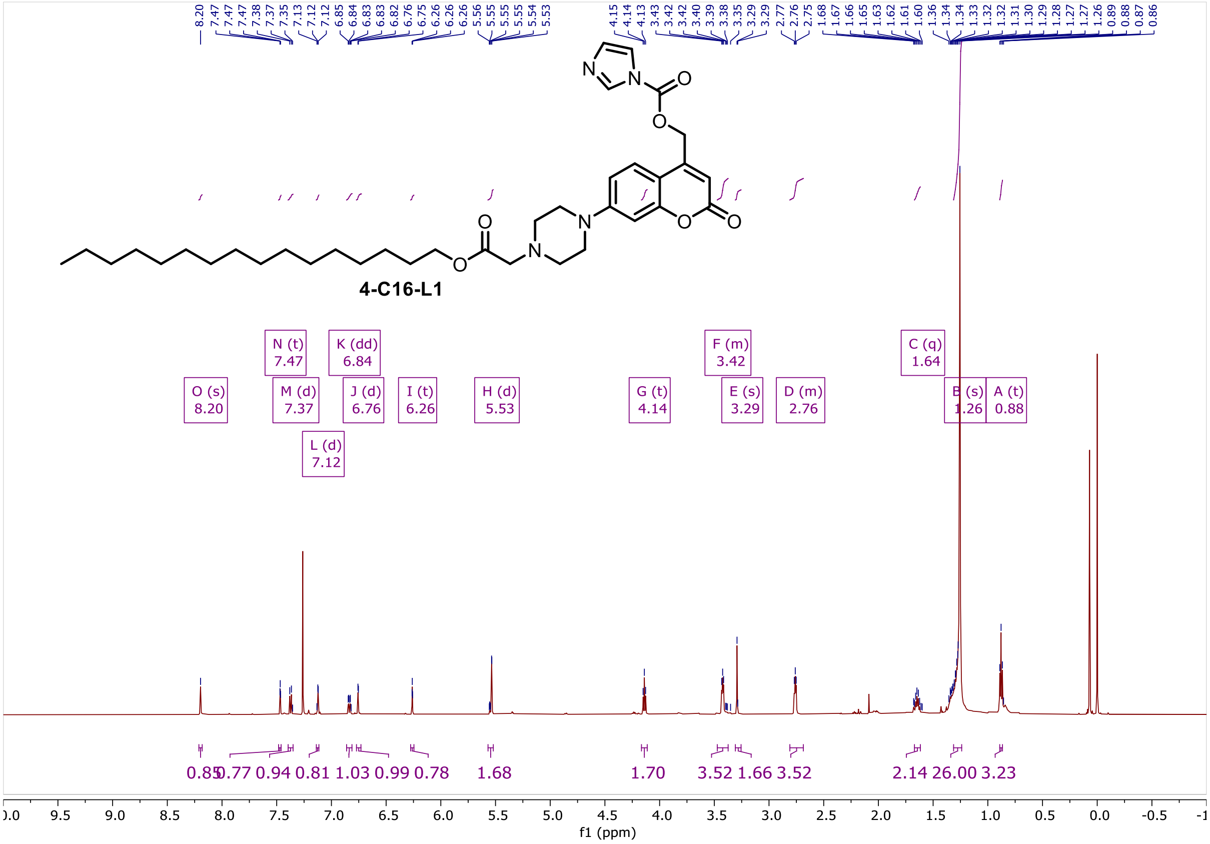

8.20 7.47 7.47 7.47 7.38 7.37 7.35 7.13 7.12 7.12 6.85 6.84 6.83 6.83 6.82 6.76 6.75 6.26 6.26 6.26 5.56 5.55 5.55 5.55 5.54 5.53
4.15 4.14 4.13 3.43 3.42 3.42 3.40 3.39 3.38 3.35 3.29 3.29 2.77 2.76 2.75 1.68 1.67 1.66 1.65 1.63 1.62 1.61 1.60 1.36 1.34 1.34 1.33 1.32 1.32 1.31 1.30 1.29 1.28 1.27 1.27 1.26 0.89 0.88 0.87 0.86
N N O O O O N N O O
4-C16-L1
O (s) 8.20
N (t) 7.47
M (d) 7.37
L (d) 7.12
K (dd) 6.84
J (d) 6.76
I (t) 6.26
H (d) 5.53
G (t) 4.14
F (m) 3.42
E (s) 3.29
D (m) 2.76
C (q) 1.64
B (s) 1.26
A (t) 0.88
0.85 0.77 0.94 0.81 1.03 0.99 0.78 1.68 1.70 3.52 1.66 3.52 2.14 26.00 3.23
9.5 9.0 8.5 8.0 7.5 7.0 6.5 6.0 5.5 5.0 4.5 4.0 3.5 3.0 2.5 2.0 1.5 1.0 0.5 0.0 -0.5
f1 (ppm)


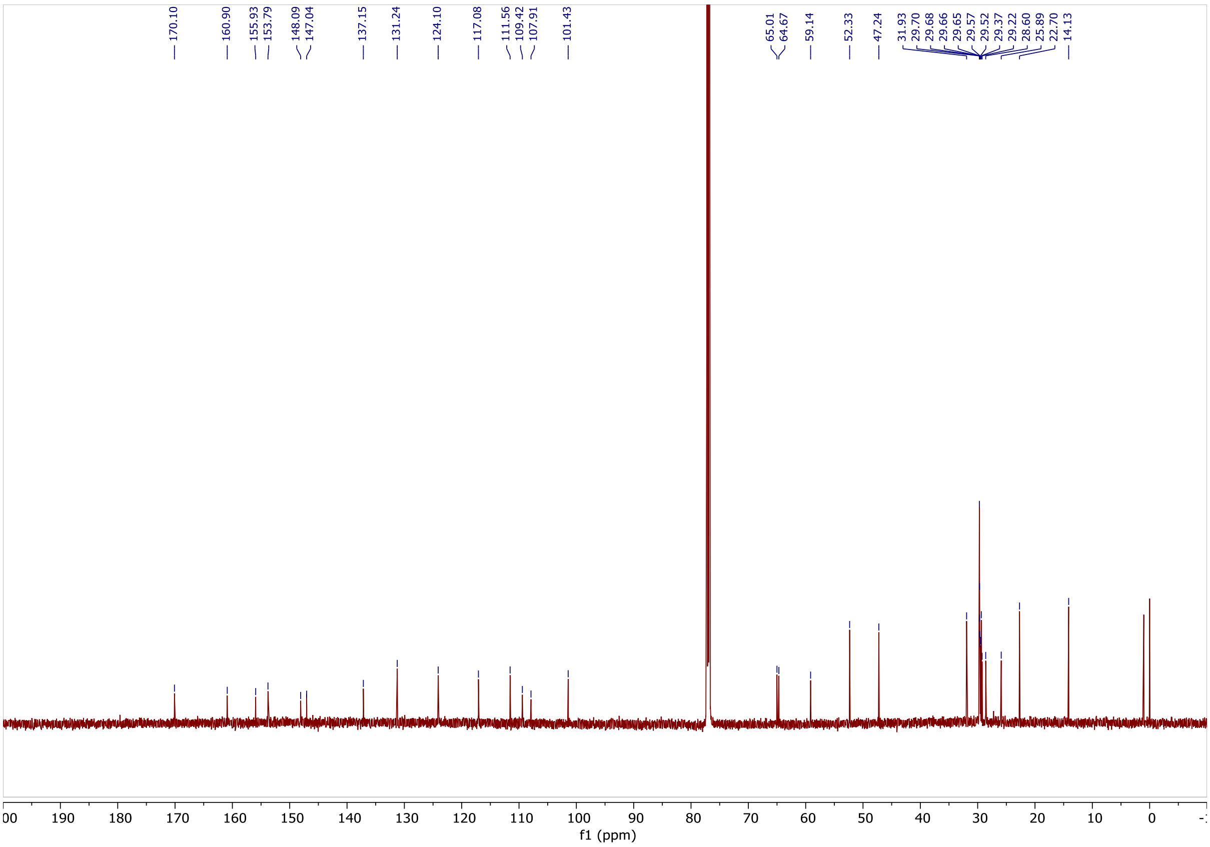

170.10 160.90 155.93 153.79 148.09 147.04 137.15 131.24 124.10 117.08 111.56 109.42 107.91 101.43
65.01 64.67 59.14 52.33 47.24 31.93 29.70 29.68 29.66 29.65 29.57 29.52 29.37 29.22 28.60 25.89 22.70 14.13
190 180 170 160 150 140 130 120 110 100 90 80 70 60 50 40 30 20 10 0
f1 (ppm)

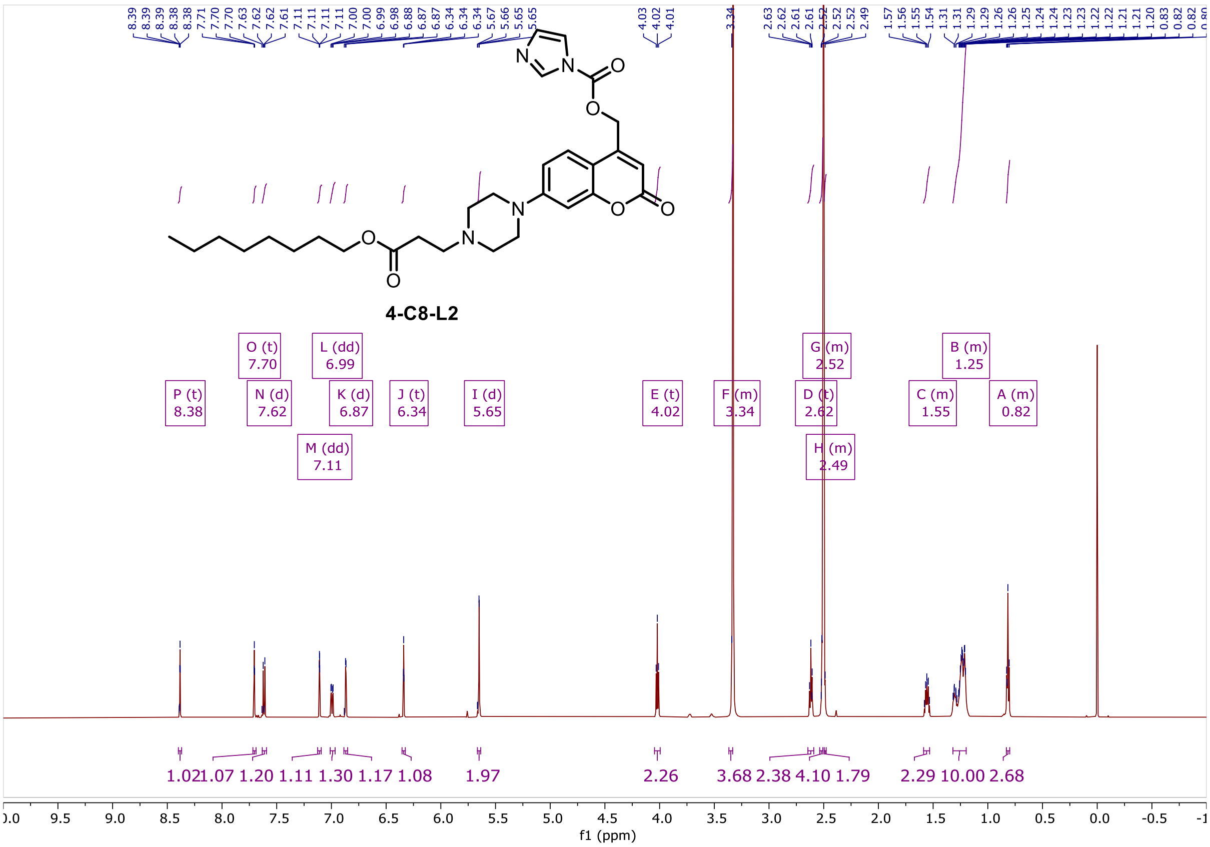

8.39 8.39 8.39 8.38 8.38 7.71 7.70 7.70 7.63 7.62 7.62 7.61 7.11 7.11 7.11 7.11 7.00 7.00 6.99 6.98 6.88 6.87 6.87 6.34 6.34 6.34 5.67 5.66 5.65 5.65
4.03 4.02 4.01
3.34
2.63 2.62 2.61 2.61 2.52 2.52 2.52 2.49
1.57 1.56 1.55 1.54 1.31 1.31 1.29 1.29 1.26 1.26 1.25 1.24 1.24 1.23 1.23 1.22 1.22 1.21 1.21 1.20 0.83 0.82 0.82 0.80
N N O O O O N N O O
4-C8-L2
O (t) 7.70
L (dd) 6.99
G (m) 2.52
B (m) 1.25
P (t) 8.38
N (d) 7.62
K (d) 6.87
J (t) 6.34
I (d) 5.65
E (t) 4.02
F (m) 3.34
D (t) 2.62
C (m) 1.55
A (m) 0.82
M (dd) 7.11
H (m) 2.49
1.02 1.07 1.20 1.11 1.30 1.17 1.08 1.97 2.26 3.68 2.38 4.10 1.79 2.29 10.00 2.68
9.5 9.0 8.5 8.0 7.5 7.0 6.5 6.0 5.5 5.0 4.5 4.0 3.5 3.0 2.5 2.0 1.5 1.0 0.5 0.0 -0.5
f1 (ppm)


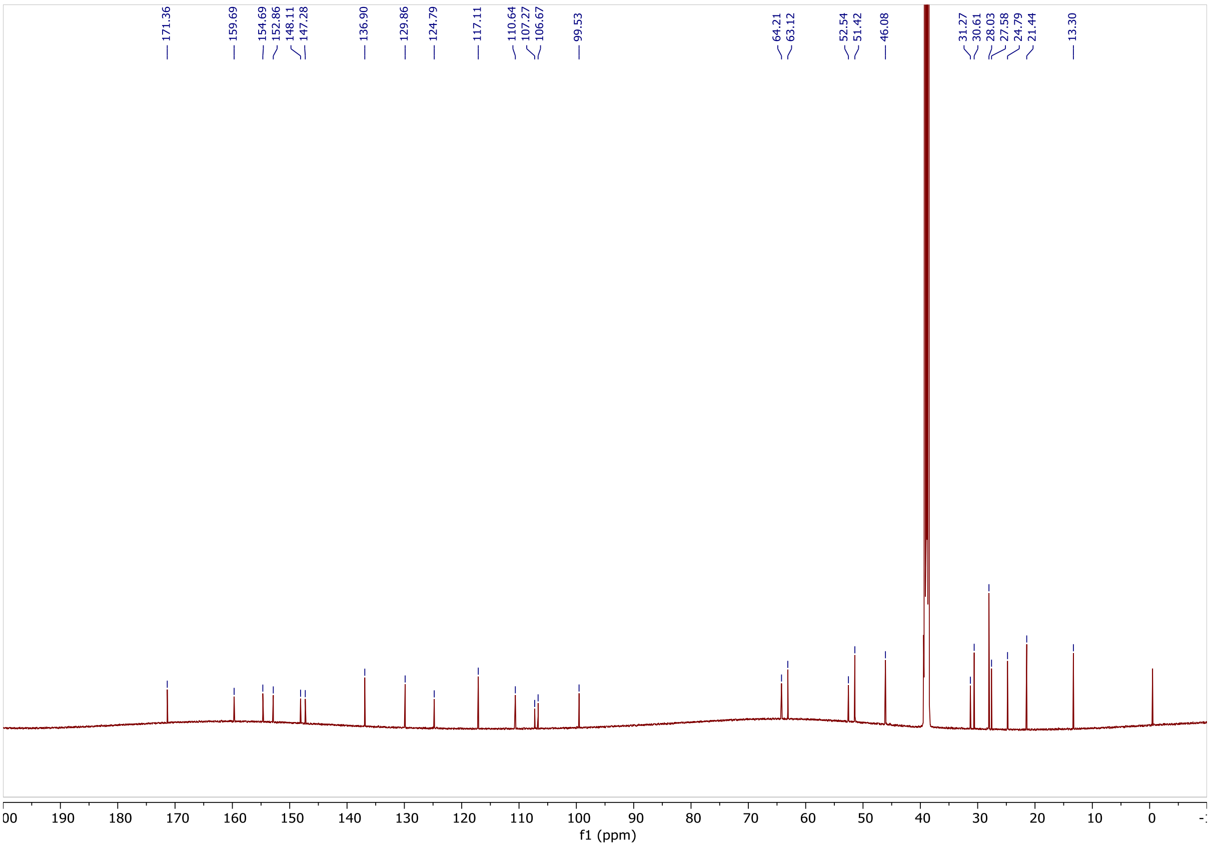

171.36 159.69 154.69 152.86 148.11 147.28 136.90 129.86 124.79 117.11 110.64 107.27 106.67 99.53
64.21 63.12 52.54 51.42 46.08
31.27 30.61 28.03 27.58 24.79 21.44 13.30
190 180 170 160 150 140 130 120 110 100 90 80 70 60 50 40 30 20 10 0
f1 (ppm)

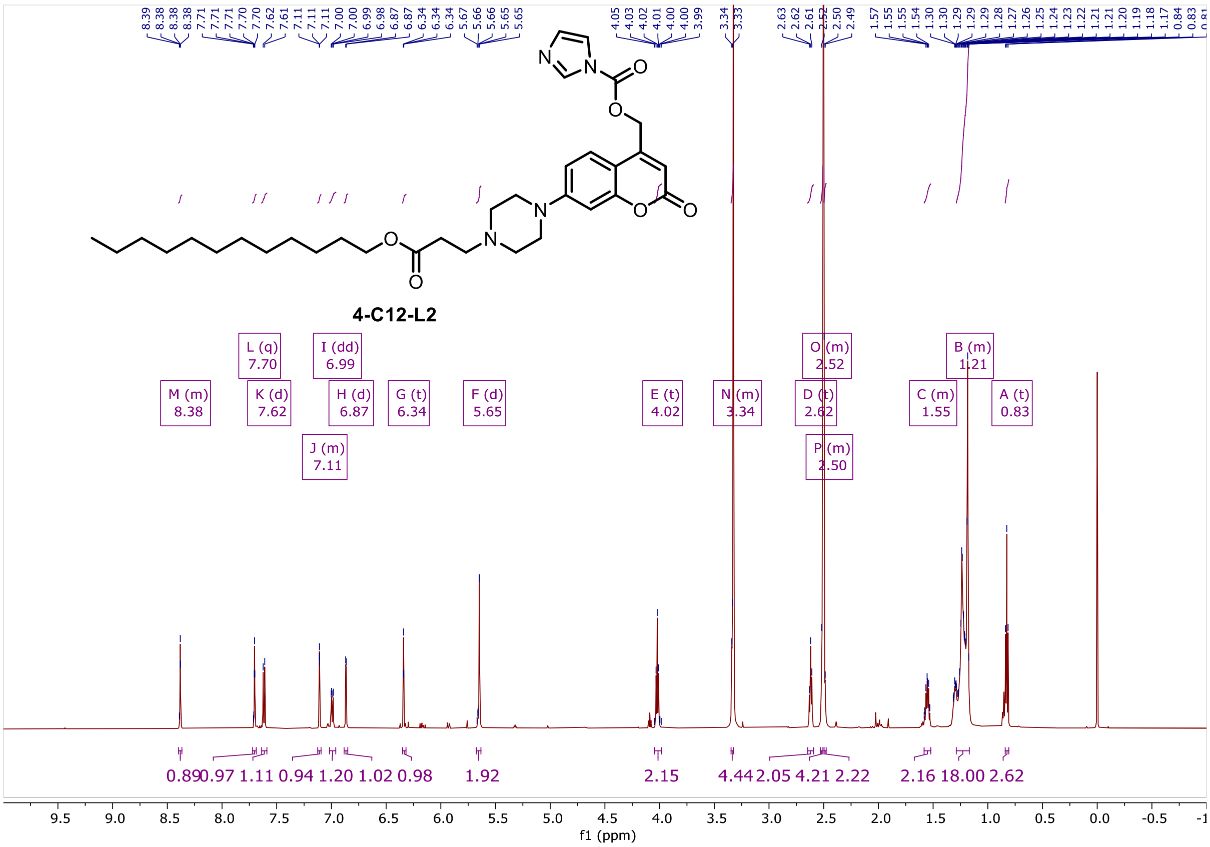

8.39 8.38 8.38 8.38 7.71 7.71 7.71 7.70 7.70 7.62 7.61 7.11 7.11 7.11 7.00 7.00 6.99 6.98 6.87 6.87 6.34 6.34 6.34 5.67 5.66 5.66 5.65 5.65
4.05 4.03 4.02 4.01 4.00 4.00 3.99 3.34 3.33 2.63 2.62 2.61 2.52 2.50 2.49
1.57 1.55 1.55 1.54 1.30 1.30 1.29 1.29 1.29 1.28 1.27 1.26 1.25 1.24 1.23 1.22 1.21 1.21 1.20 1.19 1.18 1.17 0.84 0.83 0.81
N N O O O O N N O O
4-C12-L2
L (q) 7.70
I (dd) 6.99
O (m) 2.52
B (m) 1.21
M (m) 8.38
K (d) 7.62
H (d) 6.87
G (t) 6.34
F (d) 5.65
E (t) 4.02
N (m) 3.34
D (t) 2.62
C (m) 1.55
A (t) 0.83
J (m) 7.11
P (m) 2.50
0.89 0.97 1.11 0.94 1.20 1.02 0.98 1.92 2.15 4.44 2.05 4.21 2.22 2.16 18.00 2.62
9.5 9.0 8.5 8.0 7.5 7.0 6.5 6.0 5.5 5.0 4.5 4.0 3.5 3.0 2.5 2.0 1.5 1.0 0.5 0.0 -0.5
f1 (ppm)


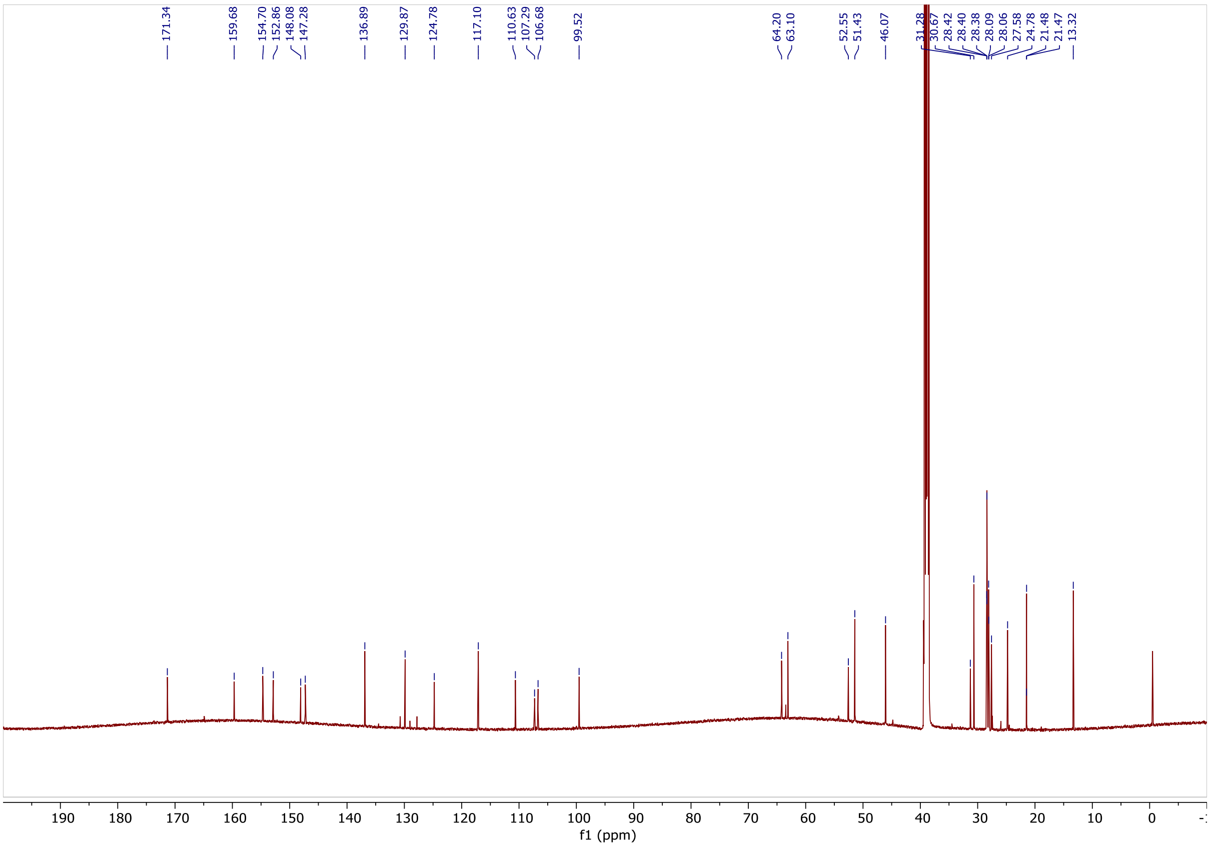

171.34 159.68 154.70 152.86 148.08 147.28 136.89 129.87 124.78 117.10 110.63 107.29 106.68 99.52
64.20 63.10 52.55 51.43 46.07 31.28 30.67 28.42 28.40 28.38 28.09 28.06 27.58 24.78 21.48 21.47 13.32
190 180 170 160 150 140 130 120 110 100 90 80 70 60 50 40 30 20 10 0
f1 (ppm)

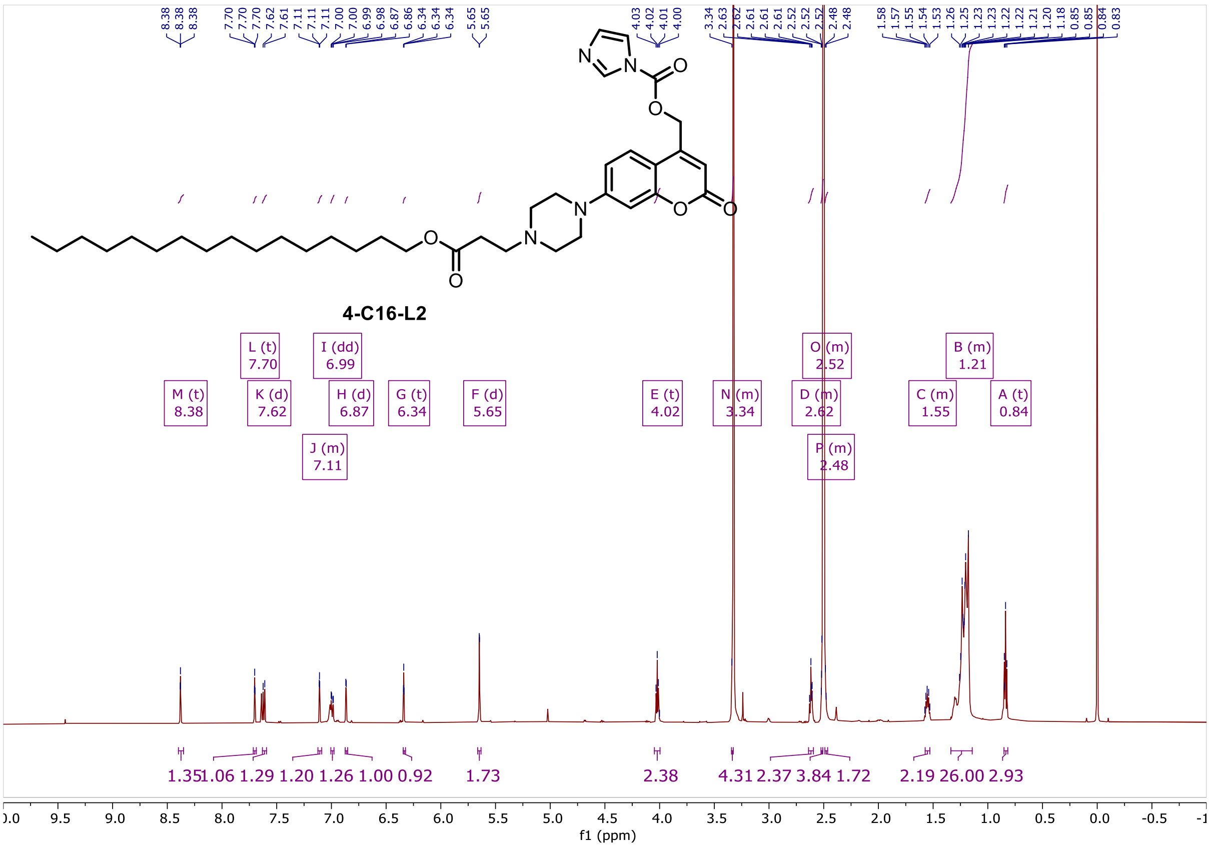

8.38 8.38 8.38 7.70 7.70 7.70 7.62 7.61 7.11 7.11 7.11 7.00 7.00 6.99 6.98 6.87 6.86 6.34 6.34 6.34 5.65 5.65
4.03 4.02 4.01 4.00 3.34 2.63 2.62 2.61 2.61 2.61 2.52 2.52 2.52 2.48 2.48
1.58 1.57 1.55 1.54 1.53 1.26 1.25 1.23 1.23 1.22 1.22 1.21 1.20 1.18 0.85 0.85 0.84 0.83
N
N
O
O
O
O
N
N
O
O
4-C16-L2
L (t) 7.70
I (dd) 6.99
O (m) 2.52
B (m) 1.21
M (t) 8.38
K (d) 7.62
H (d) 6.87
G (t) 6.34
F (d) 5.65
E (t) 4.02
N (m) 3.34
D (m) 2.62
C (m) 1.55
A (t) 0.84
J (m) 7.11
P (m) 2.48
1.35 1.06 1.29 1.20 1.26 1.00 0.92 1.73 2.38 4.31 2.37 3.84 1.72 2.19 26.00 2.93
9.5 9.0 8.5 8.0 7.5 7.0 6.5 6.0 5.5 5.0 4.5 4.0 3.5 3.0 2.5 2.0 1.5 1.0 0.5 0.0 -0.5
f1 (ppm)


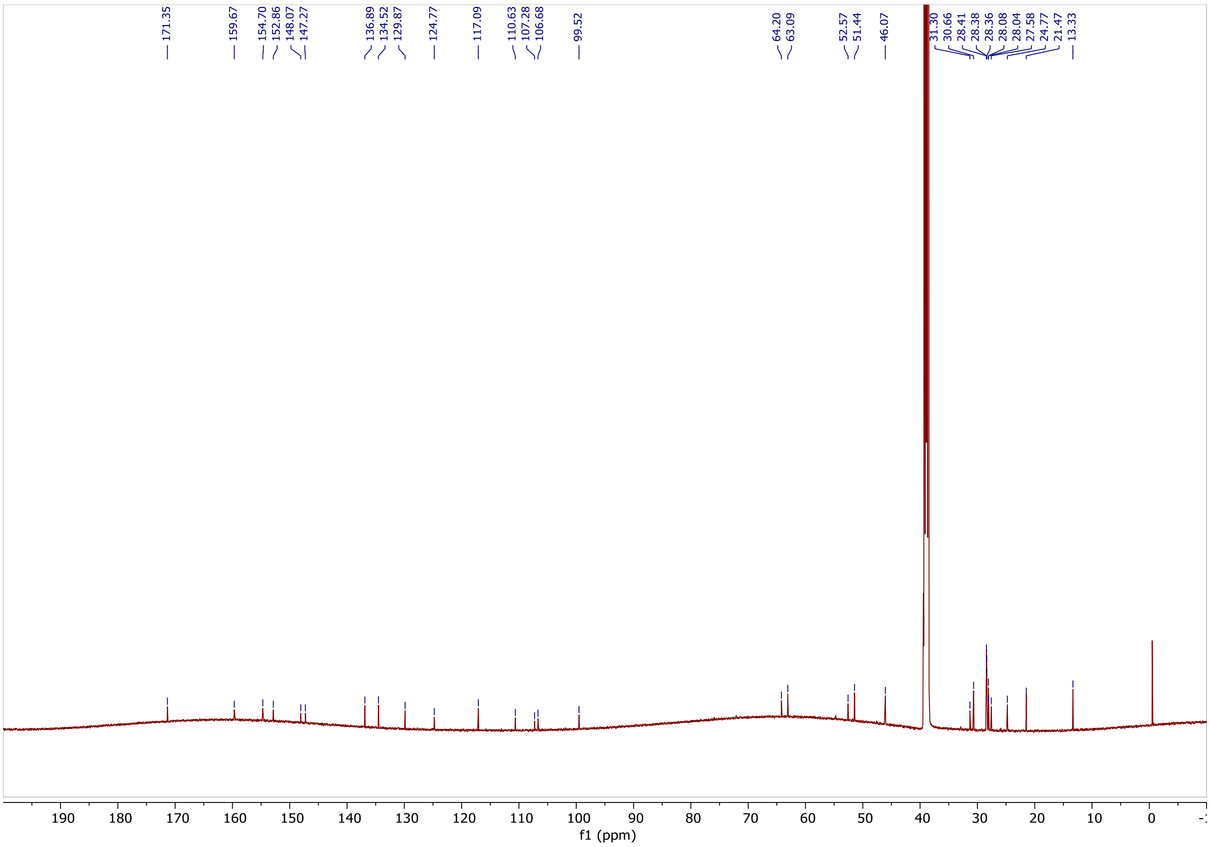

171.35 159.67 154.70 152.86 148.07 147.27 136.89 134.52 129.87 124.77 117.09 110.63 107.28 106.68 99.52
64.20 63.09 52.57 51.44 46.07 31.30 30.66 28.41 28.38 28.36 28.08 28.04 27.58 24.77 21.47 13.33
190 180 170 160 150 140 130 120 110 100 90 80 70 60 50 40 30 20 10 0
f1 (ppm)

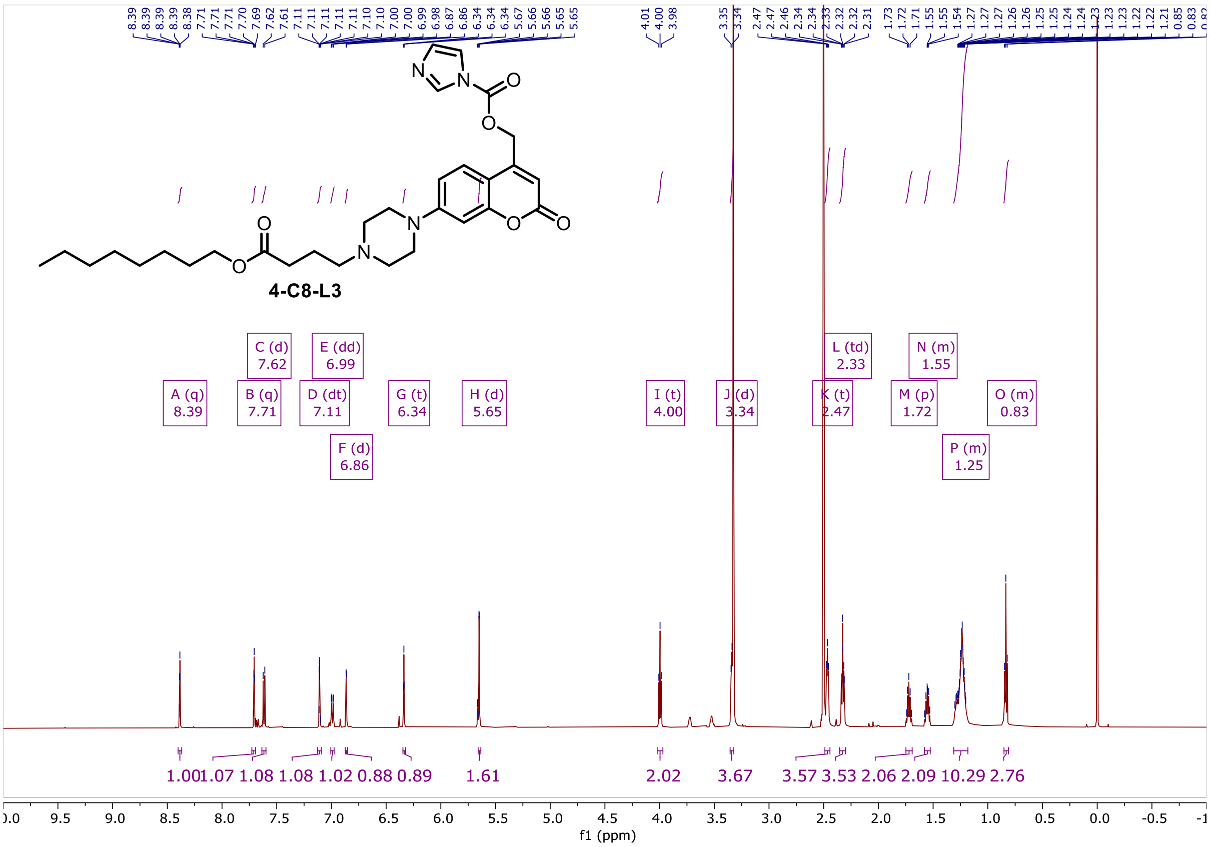

8.39 8.39 8.39 8.39 8.38 7.71 7.71 7.71 7.70 7.69 7.62 7.61 7.11 7.11 7.11 7.11 7.11 7.10 7.10 7.00 7.00 6.99 6.98 6.87 6.86 6.34 6.34 6.34 5.67 5.66 5.66 5.65 5.65
4.01 4.00 3.98 3.35 3.34 2.47 2.47 2.46 2.34 2.34 2.33 2.32 2.32 2.31 1.73 1.72 1.71 1.55 1.55 1.54 1.27 1.27 1.27 1.26 1.26 1.25 1.25 1.24 1.24 1.23 1.23 1.23 1.22 1.22 1.21 0.85 0.83 0.82
N
N
O
O
O
O
N
N
O
O
4-C8-L3
A (q) 8.39
B (q) 7.71
C (d) 7.62
D (dt) 7.11
E (dd) 6.99
F (d) 6.86
G (t) 6.34
H (d) 5.65
I (t) 4.00
J (d) 3.34
K (t) 2.47
L (td) 2.33
M (p) 1.72
N (m) 1.55
O (m) 0.83
P (m) 1.25
1.00 1.07 1.08 1.08 1.02 0.88 0.89 1.61 2.02 3.67 3.57 3.53 2.06 2.09 10.29 2.76
9.5 9.0 8.5 8.0 7.5 7.0 6.5 6.0 5.5 5.0 4.5 4.0 3.5 3.0 2.5 2.0 1.5 1.0 0.5 0.0 -0.5
f1 (ppm)


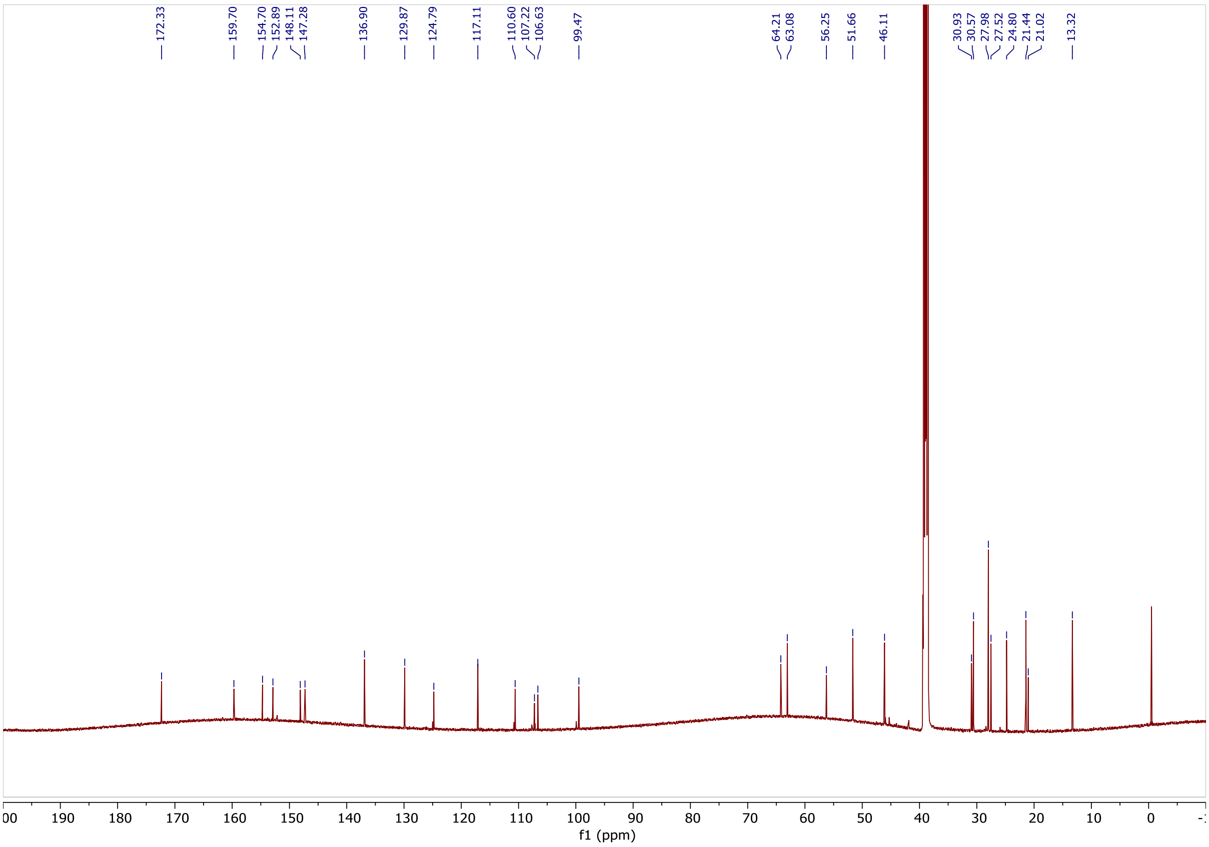

172.33 159.70 154.70 152.89 148.11 147.28 136.90 129.87 124.79 117.11 110.60 107.22 106.63 99.47
64.21 63.08 56.25 51.66 46.11 30.93 30.57 27.98 27.52 24.80 21.44 21.02 13.32
190 180 170 160 150 140 130 120 110 100 90 80 70 60 50 40 30 20 10 0
f1 (ppm)

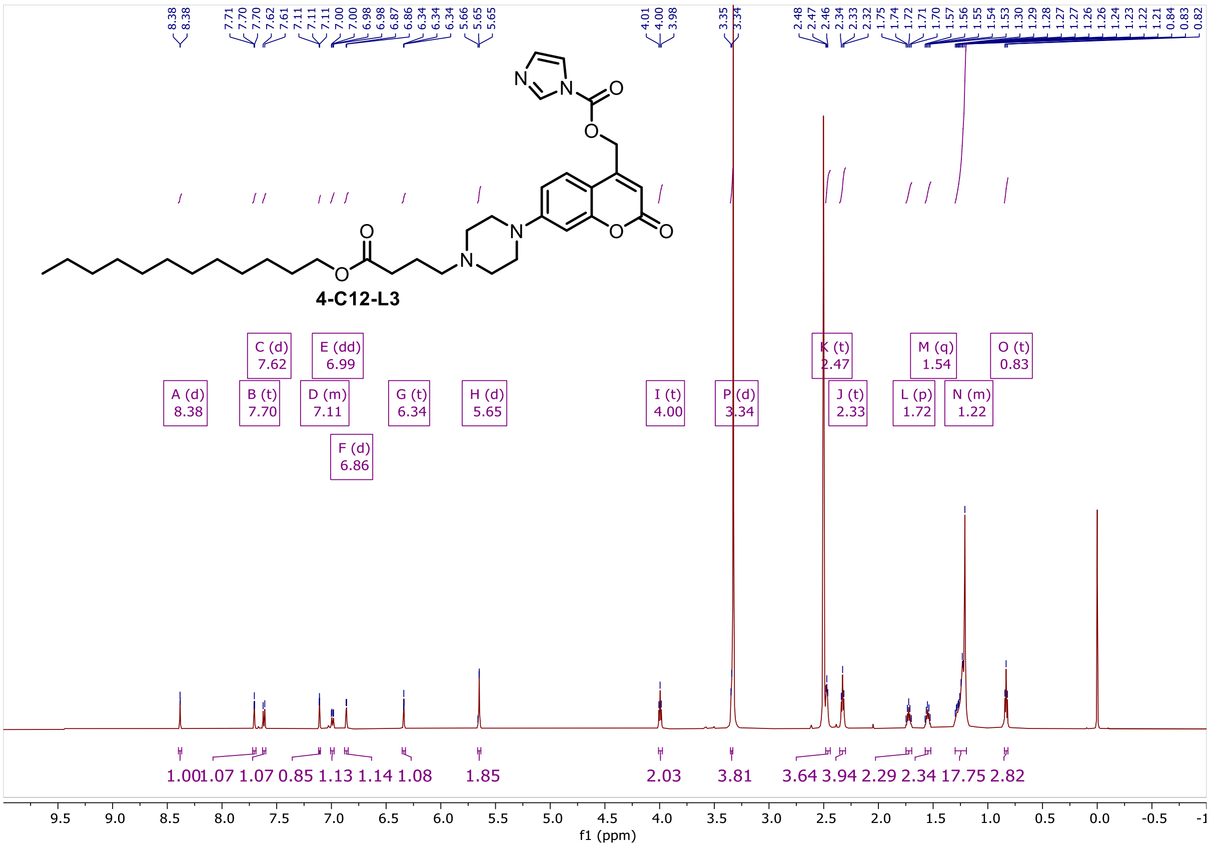

8.38 8.38 7.71 7.70 7.70 7.62 7.61 7.11 7.11 7.11 7.00 7.00 6.98 6.98 6.87 6.86 6.34 6.34 6.34 5.66 5.65 5.65 4.01 4.00 3.98 3.35 3.34 2.48 2.47 2.46 2.34 2.33 2.32 1.75 1.74 1.72 1.71 1.70 1.57 1.56 1.55 1.54 1.53 1.30 1.29 1.28 1.27 1.27 1.26 1.26 1.24 1.23 1.22 1.21 0.84 0.83 0.82
4-C12-L3
A (d) 8.38
B (t) 7.70
C (d) 7.62
D (m) 7.11
E (dd) 6.99
F (d) 6.86
G (t) 6.34
H (d) 5.65
I (t) 4.00
P (d) 3.34
K (t) 2.47
J (t) 2.33
L (p) 1.72
M (q) 1.54
N (m) 1.22
O (t) 0.83
1.00 1.07 1.07 0.85 1.13 1.14 1.08 1.85 2.03 3.81 3.64 3.94 2.29 2.34 17.75 2.82
9.5 9.0 8.5 8.0 7.5 7.0 6.5 6.0 5.5 5.0 4.5 4.0 3.5 3.0 2.5 2.0 1.5 1.0 0.5 0.0 -0.5
f1 (ppm)


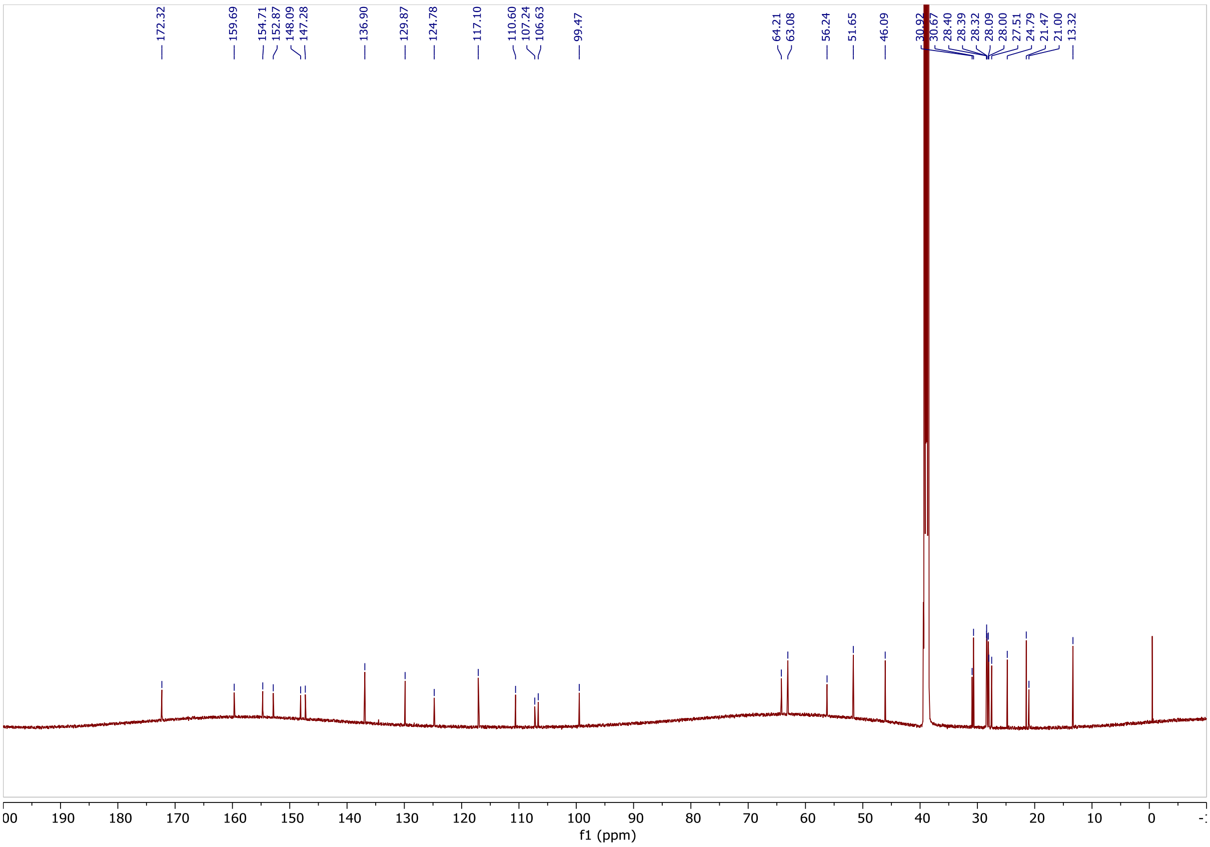

172.32 159.69 154.71 152.87 148.09 147.28 136.90 129.87 124.78 117.10 110.60 107.24 106.63 99.47 64.21 63.08 56.24 51.65 46.09 30.92 30.67 28.40 28.39 28.32 28.09 28.00 27.51 24.79 21.47 21.00 13.32
190 180 170 160 150 140 130 120 110 100 90 80 70 60 50 40 30 20 10 0
f1 (ppm)

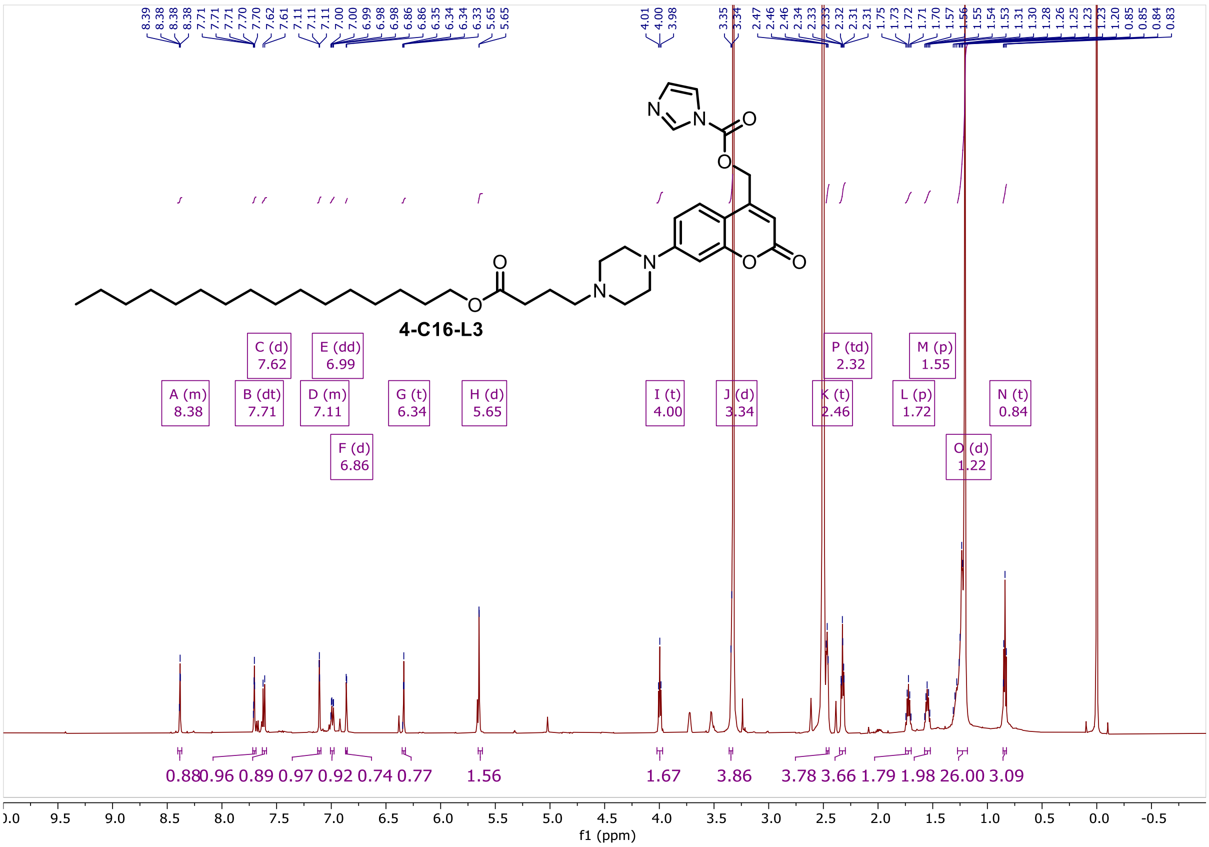

8.39 8.38 8.38 8.38 7.71 7.71 7.71 7.70 7.70 7.62 7.61 7.11 7.11 7.11 7.00 7.00 6.99 6.98 6.98 6.86 6.86 6.35 6.34 6.34 6.33 5.65 5.65
4.01 4.00 3.98
3.35 3.34
2.47 2.46 2.46 2.34 2.33 2.33 2.32 2.31 2.31 1.75 1.73 1.72 1.71 1.70 1.57 1.56 1.55 1.54 1.53 1.31 1.30 1.28 1.26 1.25 1.23 1.23 1.20 0.85 0.85 0.84 0.83
N
N
O
O
O
O
N
N
O
O
4-C16-L3
A (m) 8.38
B (dt) 7.71
C (d) 7.62
D (m) 7.11
E (dd) 6.99
F (d) 6.86
G (t) 6.34
H (d) 5.65
I (t) 4.00
J (d) 3.34
K (t) 2.46
P (td) 2.32
L (p) 1.72
M (p) 1.55
O (d) 1.22
N (t) 0.84
0.88 0.96 0.89 0.97 0.92 0.74 0.77 1.56 1.67 3.86 3.78 3.66 1.79 1.98 26.00 3.09
0.0 9.5 9.0 8.5 8.0 7.5 7.0 6.5 6.0 5.5 5.0 4.5 4.0 3.5 3.0 2.5 2.0 1.5 1.0 0.5 0.0 -0.5
f1 (ppm)


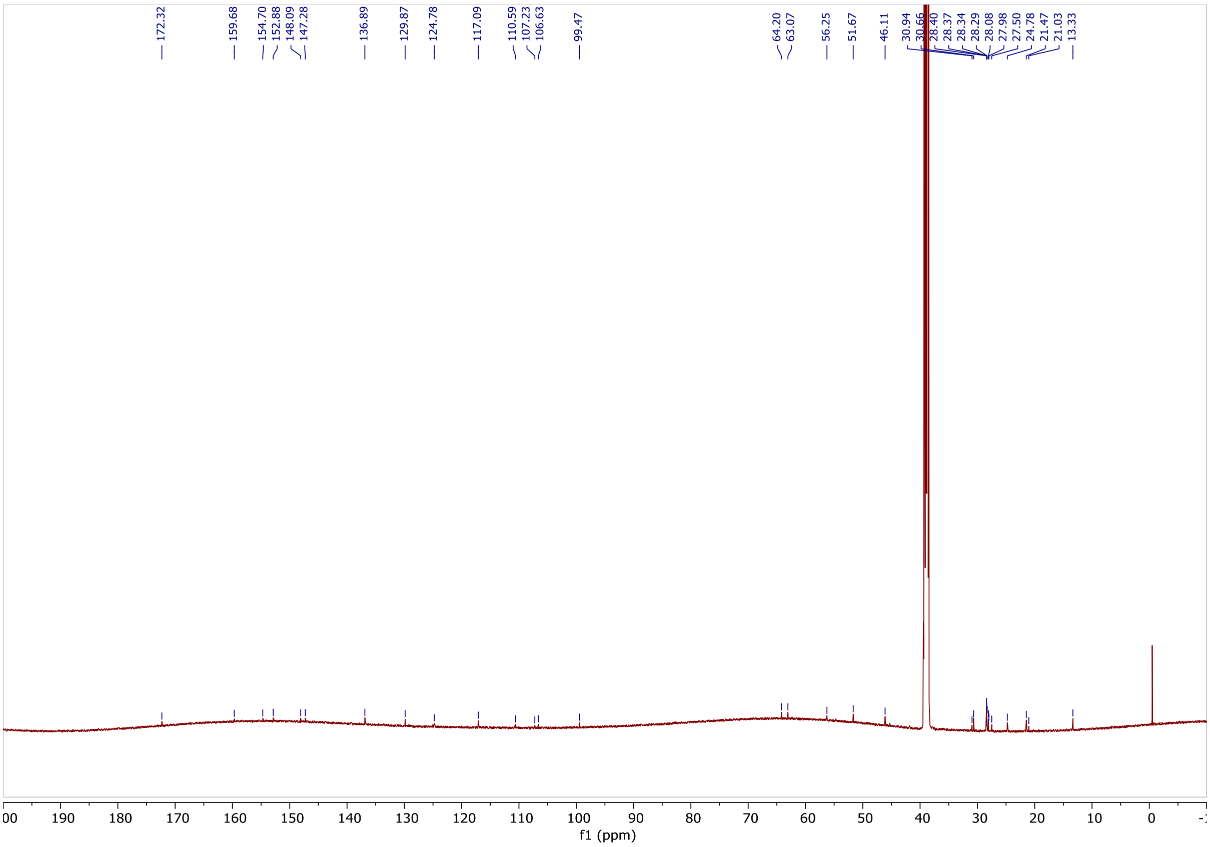

172.32 159.68 154.70 152.88 148.09 147.28 136.89 129.87 124.78 117.09 110.59 107.23 106.63 99.47
64.20 63.07 56.25 51.67 46.11 30.94 30.66 28.40 28.37 28.34 28.29 28.08 27.98 27.50 24.78 21.47 21.03 13.33
00 190 180 170 160 150 140 130 120 110 100 90 80 70 60 50 40 30 20 10 0 -1
f1 (ppm)

**Table S1.** Sequences of oligonucleotides used in this study.

| **Name** | **Sequence (5′-3′)** |
| --- | --- |
| SSO-SE | rGrUrUrArUrUrCrUrUrUrArGrArArUrGrGrUrGrCGGAAAGAGGACAG |
| ATTO 647N-SSO-SE | ATTO 647N-C6-rGrUrUrArUrUrCrUrUrUrArGrArArUrGrGrUrGrCGGAAAGAGGACAG |
| AS1411-SE | TGGTGGTGGTGGTTGTGGTGGTGGTGGAAACTGTCCTCTTTCC |

Note: All RNA segments contain PS backbones.

#### References


(1) Liu, X.; Qiao, Q.; Tian, W.; Liu, W.; Chen, J.; Lang, M. J.; Xu, Z. Aziridinyl Fluorophores Demonstrate Bright Fluorescence and Superior Photostability by Effectively Inhibiting Twisted Intramolecular Charge Transfer. *J. Am. Chem. Soc.* **2016**, *138*, 6960–6963.

(2) Yoshimura, M.; Sasayama, R.; Kajiwara, T.; Mori, C.; Nakasone, Y.; Inose, T. Remote Silyl Groups Enhance Hydrolytic Stability and Photocleavage Efficiency in Carbamates for Protein Release. *Angew. Chem. Int. Ed.* **2025**, *64*, e202502376.

(3) Alabi, C. A.; Love, K. T.; Sahay, G.; Yin, H.; Luly, K. M.; Langer, R.; Anderson, D. G. Multiparametric Approach for the Evaluation of Lipid Nanoparticles for siRNA Delivery. *Proc. Natl. Acad. Sci*. **2013**, 110, 12881–12886.

(4) Liu, Y.; Shi, Y.; Yu, L.; Wu, Z.; Jiang, J.-H. Reversible Acylation of RNA Enables Activatable Biosensing. *Anal. Chem.* **2023**, 95, 6490–6495.

(5) Carvalho, J.; Paiva, A.; Cabral Campello, M. P.; Paulo, A.; Mergny, J.-L.; Salgado, G. F.; Queiroz, J. A.; Cruz, C. Aptamer-Based Targeted Delivery of a G-Quadruplex Ligand in Cervical Cancer Cells. *Sci. Rep.* **2019**, 9, 7945.

(6) Clement, C. C.; Nanaware, P. P.; Stern, L. J.; Santambrogio, L. A Protocol for Qualitative and Quantitative Measurement of Endosomal Processing Using Hot Spot Analysis. *STAR Protoc.* **2021**, 2, 100648.
